# A three-dimensional organizational framework for sensory neuron identity and microenvironment in the mouse trigeminal ganglion

**DOI:** 10.64898/2026.12.03.771110

**Authors:** Tingting Yang, Ye Zheng, Jin Li, Yuqi Huang, Yexuan Cao, Lei Qi, Jinjing Jian, Jongsu Choi, Yumei Li, Nele A. Haelterman, Cintia S. de Paiva, RE-JOIN Consortium, Mary Ann Stepp, Joshua J. Emrick, Brendan Lee, Stephen C. Pflugfelder, Rui Chen

## Abstract

The trigeminal ganglion (TG) integrates diverse somatosensory modalities, but how molecularly defined neurons and supporting cells are organized across the intact ganglion remains unclear. Here, we generated a whole-organ, single-cell-resolved 3D spatial atlas of the mouse TG by serially sectioning and profiling the entire TGs using Xenium and reconstructing them into 3D molecular common coordinate frameworks. The atlas contained more than 3 million cells, spanning 15 neuronal subtypes and 11 non-neuronal cell types. The reconstructed TGs revealed axis-dependent neuronal subtype gradients, spatially dynamic neighborhood relationships, ten recurrent cellular neighborhoods, and distinct organization across branch-associated domains. Integration with matched post-Xenium Visium HD profiling further revealed that local microenvironment is associated with selective transcriptional differences within the same neuronal subtype. Moreover, V1-, V2-, and V3-associated domains differed in neuronal subtype composition, neighborhood architecture, and local neuronal relationships, revealing molecular and cellular specialization associated with distinct trigeminal territories. Spatial profiling of the *Trpv1*+ lineage (*Trpv1*-Cre; Ai140) in TG further showed that reporter labeling clarified the population composition and extent relative to adult *Trpv1* expression. Together, these findings reveal a hierarchical organization of the TG in which intrinsic neuronal identity is integrated with local cellular microenvironment and branch-associated anatomy, providing a spatial framework for understanding how sensory neuron states and functions are organized across the craniofacial sensory system.

## INTRODUCTION

The trigeminal ganglion (TG) serves as the principal sensory ganglion of the craniofacial system and contains the cell bodies of primary sensory neurons that detect touch, temperature, itch, and nociceptive stimuli across the face and oral cavity^1,2^. Beyond their fundamental roles in exteroception, trigeminal sensory neurons initiate protective reflexes and sensorimotor behaviors that are essential for maintaining tissue homeostasis, including corneal blinking, tearing reflexes and proprioceptive control of mastication^1,3–6^. Disruption of trigeminal sensory signaling can transform adaptive sensory responses into persistent pathological pain through peripheral and central sensitization^3,4,7–9^, which affect a tremendous population worldwide and impose a substantial societal and economic burden^10–12^. Understanding how trigeminal sensory pathways are organized and regulated is therefore critical for elucidating the mechanisms that govern both normal sensory function and craniofacial pain.

Anatomically, the TG is organized into three major divisions, the ophthalmic (V1), maxillary (V2), and mandibular (V3) branches, which innervate distinct peripheral territories with different physiological functions^1^. Correspondingly, trigeminal sensory neurons comprise molecularly specialized populations that detect distinct sensory modalities through selective expression of ion channels and receptors, such as TRPV1, TRPM8, and PIEZO2^13–15^. Recent advances in single-cell transcriptomics have revealed high cellular diversity among both neuronal and non-neuronal populations in the TG, establishing a unified cellular taxonomy comprising 15 neuronal and 11 non-neuronal populations and standardized TG nomenclature^16–19^. Together, these studies have largely resolved the molecular taxonomy of the trigeminal ganglion.

In the TG, neurons reside within a complex multicellular microenvironment in which satellite glial cells, Schwann cells, vascular cells, fibroblasts, and immune cells continuously interact with one another through local signaling networks^7,20^. For instance, satellite glial cells tightly ensheathe neuronal somata and regulate neuronal excitability through gap-junction coupling, purinergic signaling, and cytokine-mediated communication^21^. Thus, while single cell transcriptomics profiling is informative for individual cell type expression, it removes critical spatial organization that is necessary for complete characterization of cell function. Spatial transcriptomics technologies can address the limitation by profiling gene expression directly in tissues while preserving spatial contexts on tissue sections^22–24^. However, it is worth noting that sampling a few 2D sections from a much larger tissue might introduce localization bias and fail to sufficiently capture the heterogeneity of spatial distribution across the tissue. Resolving the tissue-wide cellular organization of the TG is essential for understanding how local microenvironments contribute to sensory function and disease^7,20^.

Here, we generate a whole-organ, single-cell-resolved three-dimensional spatial atlas of the mouse TG. Both the left and right TGs from the same wild-type C57BL/6J mouse were serially sectioned along the dorsoventral axis and were profiled using the 10x Genomics Xenium platform. Consecutive sections were computationally registered and reconstructed into a common 3D coordinate system, generating an atlas of more than 3 million cells that captured 11 non-neuronal cell types and 15 neuronal subtypes. This atlas reveals that the mouse TG is organized through axis-dependent neuronal gradients. We uncovered spatially dynamic relationships among neuronal subtypes, recurrent multicellular neighborhoods, and branch-associated regional differences with this atlas. Integration with post-Xenium VisiumHD data further identifies selective neighborhood-associated transcriptional variation within individual neuronal subtypes. Furthermore, we demonstrate the compatibility of our approach with expression of reference genetic reporters and its utility to resolve the sensory neurons captured by a widely-used nociceptive Cre driver line (*Trpv1*-Cre). Together, this study establishes the first comprehensive 3D spatial reference for the entire mouse TG at single-cell resolution and provides a foundation for studying TG organization and its remodeling in sensory disorders, injury, and genetic perturbation.

## RESULTS

### Two-dimensional (2D) spatial maps capture the cellular diversity of the mouse TG

To identify all cell types in the TG, a panel of 344 genes was designed by adding the mouse brain panel (247 genes) with 97 TG-specific gene markers identified from previous single-cell RNA-sequencing studies^18,19^ (Table S1 and Figure S1). In addition, probes to differentiate expression of three reporter genes (i.e., GFP, mCherry, and tdTomato) were included in the panel to enable identification of populations of interest. Using this panel, both left and right TGs from one wildtype C57BL/6 mouse (8-week-old, male) were profiled using the 10x Xenium platform. A total of 87 12-micron thick consecutive sections along the dorsoventral axis were collected to cover the entire TG (Figures 1A and 1B).

**Figure 1.**
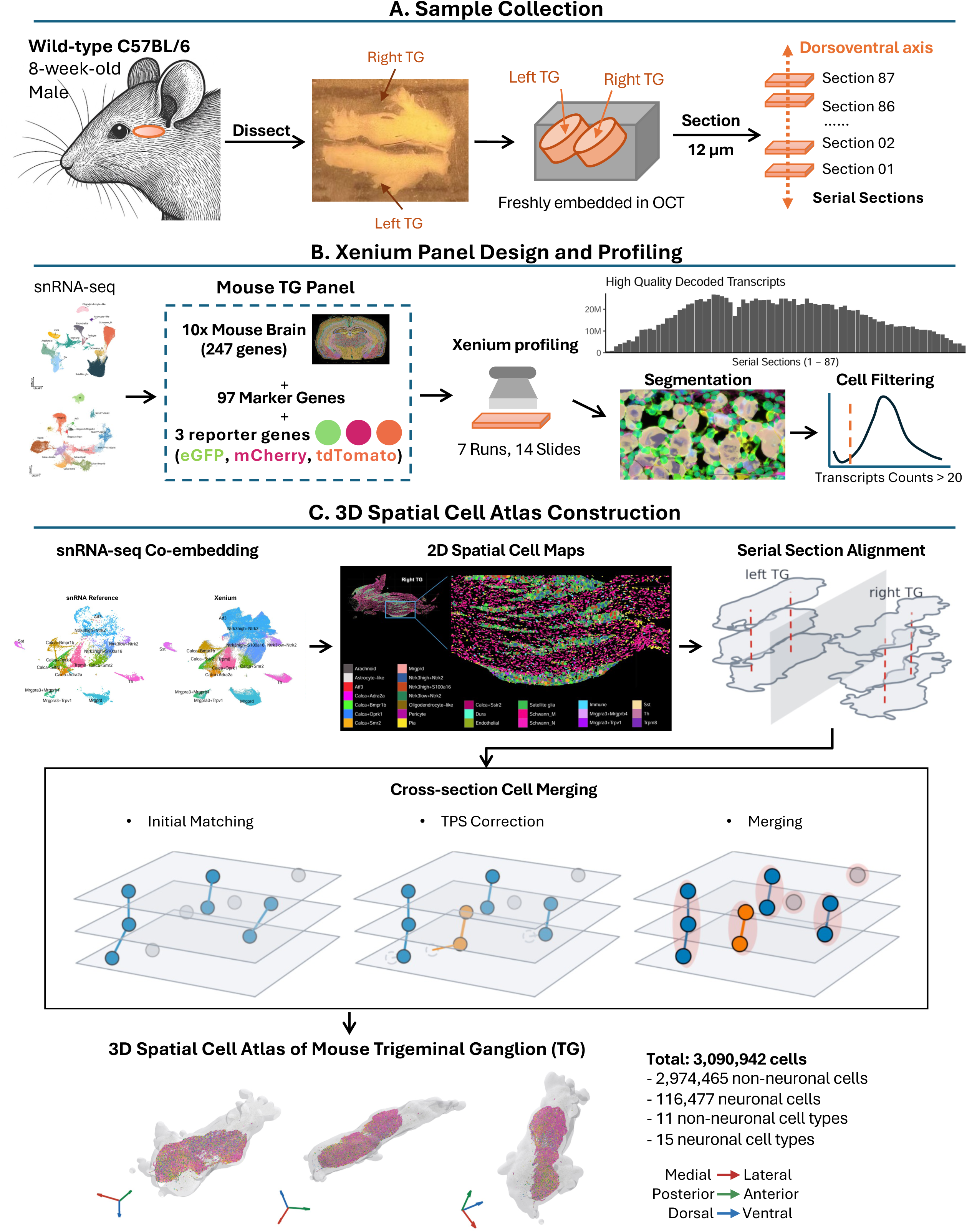
Study overview and construction of a whole-organ three-dimensional spatial atlas of the mouse trigeminal ganglion. (A) The left and right trigeminal ganglia from an adult wild-type mouse were dissected, co-embedded in OCT compound, and serially sectioned along the dorsoventral axis at a thickness of 12 µm. (B) A customized mouse TG Xenium gene panel was designed based on the 10x Genomics Mouse Brain Gene Panel, with 97 endogenous add-on genes selected using published mouse TG snRNA-seq datasets and three reporter-gene targets. Serial sections were profiled using the 10x Genomics Xenium platform across seven runs and 14 slides. Following transcript decoding and cell segmentation, cells with fewer than 20 detected transcripts were excluded. (C) Cells were annotated through marker-gene expression and integration with a mouse TG snRNA-seq reference and mapped back to the tissue sections to generate single-cell-resolved 2D spatial maps. Consecutive sections were registered and integrated through cross-section cell matching, thin-plate-spline (TPS) refinement, and cell merging to construct independent 3D molecular common coordinate frameworks for the left and right TGs. The final atlas contained more than 3.0 million cells, including 116,477 neurons, and resolved 11 non-neuronal cell types and 15 neuronal subtypes.

Xenium imaging (Figure S2) captured RNA transcripts from individual genes together with cellular markers, including DAPI, cell-boundary markers (ATP1A1/E-cadherin/CD45), interior 18S rRNA, and interior proteins markers (αSMA/Vimentin). Higher magnification inspection of the neuron-enriched area revealed both 1) intense 18S rRNA signal consistent with high RNA content and 2) clear delineation by the cell-boundary and interior protein staining which facilitated accurate segmentation and neuronal designation (Figure S2B). As expected, we observed highly variable cell size and dense clusters of neurons in the mouse TG. Neuronal cell bodies were highly compact and tightly apposed. Specifically, large somata were surrounded by substantially smaller non-neuronal cells making a single, uniform segmentation strategy error-prone. To achieve optimal segmentation of the cellularly heterogenous tissue, a multi-step cell segmentation strategy was implemented (see Method; Figure S3A). Briefly, DAPI and interior protein signals were used to segment the non-neuronal cells, while interior protein and RNA signals only were applied to the neuron-enriched regions to segment the neuronal cells (Figure S3B). Ultimately, we achieved a “pure” segmentation of the neuronal cells by subtracting non-neuronal cells segmentations from the neuronal cells segmentations (Figure S3C). Cells with fewer than 20 detected transcripts were excluded from subsequent analyses. Consistent with the distinct cellular morphologies of the TG, 2D cell area, detected genes, and transcript counts showed bimodal distributions, with neurons displaying larger cell areas and substantially higher transcript abundance than non-neuronal cells (Figure S4).

The segmented cells were first clustered then annotated at the major-class level based on the expression of the 344 panel genes (Figure S5A). Among non-neuronal cells, seven major classes were identified (Figures 2A and S5B): astrocyte-like cells, oligodendrocyte-like cells, fibroblasts, pericytes, immune cells, Schwann cells, and satellite glia cells. Among these major classes, additional marker genes enabled further differentiation of fibroblasts into 3 subtypes (arachnoid, dura, and pia) and Schwann cells into 2 subtypes (myelinating and non-myelinating Schwann cells). The annotations were supported by the specific expression of known markers reported in previous human and mouse snRNA-seq studies and the integration with the snRNA-seq reference data^18^ (Figures 2A and 2B).

**Figure 2.**
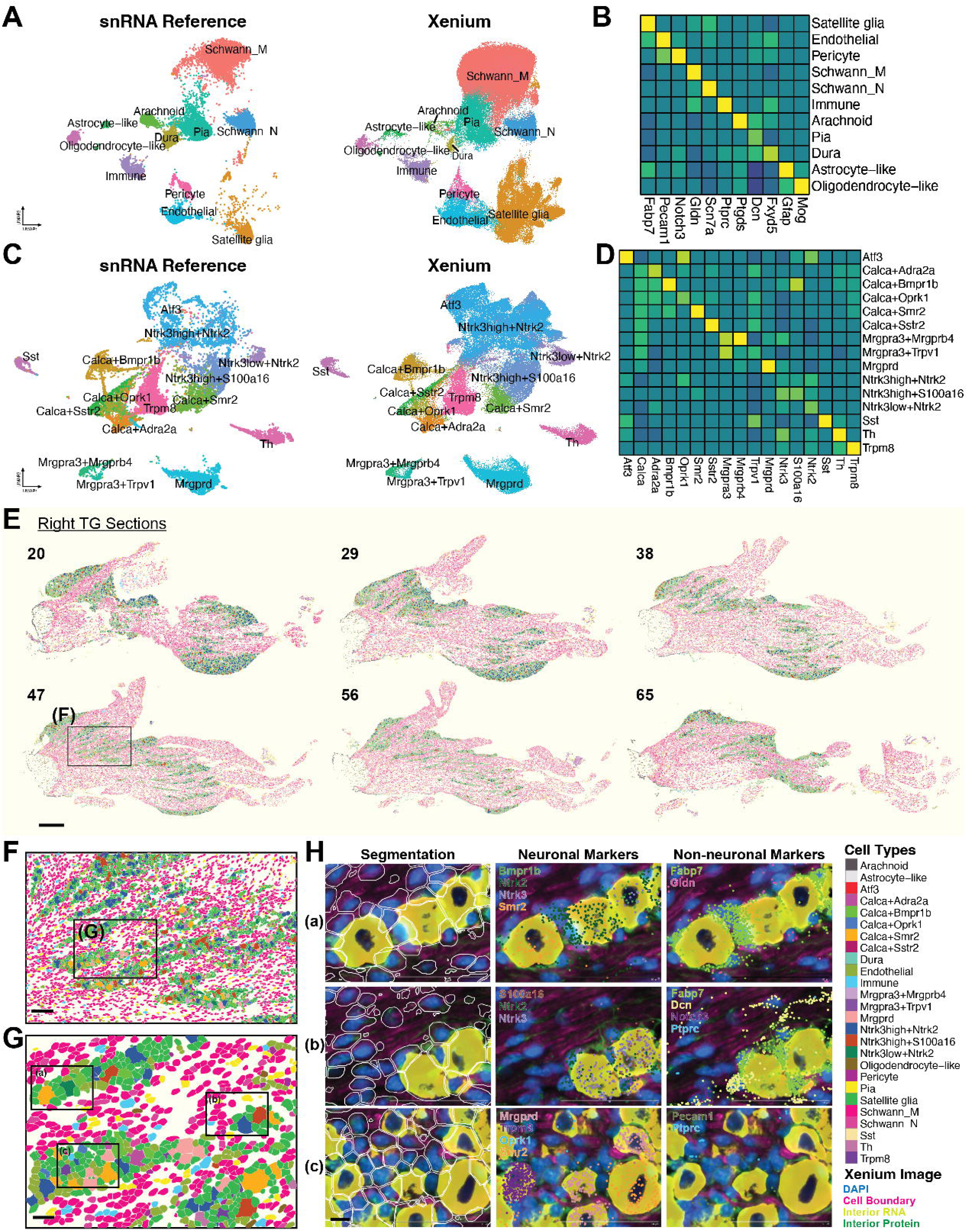
A single-cell-resolved two-dimensional spatial atlas captures the cellular diversity of the mouse TG. (A) Co-embedding of Xenium-profiled non-neuronal cells and cells from the mouse TG snRNA-seq reference in a shared latent space, colored by cell type. (B) Heatmap showing the expression of selected marker genes across the annotated non-neuronal cell types. Expression values were scaled by gene. (C) Co-embedding of Xenium-profiled neurons and neurons from the mouse TG snRNA-seq reference in a shared latent space, colored by neuronal subtype. (D) Heatmap showing the expression of marker genes reported by previous studies across the 15 annotated neuronal subtypes. Expression values were scaled by gene. (E) Spatial distribution of annotated cell types across six representative sections from the right TG. Adjacent displayed sections were separated by 108 µm. Scale bar, 500 µm. (F) Magnified view of the boxed region in (E), showing the spatial arrangement of annotated cell types. Scale bar, 100 µm. (G) Magnified view of the boxed region in (F). Scale bar, 30 µm. (H) Matched high-magnification views of the boxed region in (G), showing cell-segmentation (left), detected transcripts of selected neuronal marker genes (middle), and detected transcripts of selected non-neuronal marker genes (right). Scale bar, 10 µm.

Neuronal subtypes were annotated using a reference-based approach that mapped their spatial transcriptomic profiles to the harmonized cross-species cell atlas of trigeminal ganglia^18^ (See Methods), and neuronal subtype nomenclature was retained from this reference atlas. All 15 known neuronal subtypes were identified (Figure 2C). These included five A-fiber populations: Ntrk3high+Ntrk2 Aβ rapid-adapting low-threshold mechanoreceptors (RA-LTMRs), Ntrk3high+S100a16 Aβ field/slow-adapting LTMRs (SA-LTMRs), Ntrk3low+Ntrk2 Aδ-LTMRs, Calca+Bmpr1b Aδ high-threshold mechanoreceptors (HTMRs), and Calca+Smr2 Aδ-HTMRs; nine C-fiber populations: Calca+Sstr2 nociceptors, Calca+Adra2a nociceptors, Calca+Oprk1 nociceptors, Trpm8 cold thermoreceptors, Th cLTMRs, Mrgprd nociceptors, Mrgpra3+Mrgprb4 cLTMRs, Mrgpra3+Trpv1 pruriceptors, and Sst pruriceptors. A rare Atf3-expressing injury-associated population was also detected. Subtype assignments were supported by co-embedding analysis showing close alignment between the spatial atlas and the snRNA-seq reference in a shared space and by the expected expression patterns of established neuronal marker genes (Figures 2C and 2D).

Mapping these annotations back to the tissue sections generated molecularly defined, single-cell-resolved maps throughout the dorsoventral axis of the mouse TG (Figure 2E). Cell identities were concordant with marker-transcript localization at single-cell and single-molecule resolution (Figures 2F-2H). For example, *Fabp7* transcripts were enriched in satellite glia cells, which closely encircle the neuronal cell bodies (Figures 2H(a) and 2H(b)); *Pecam1* and *Ptprc* transcripts localized to endothelial and immune cells, respectively (Figure 2H(c)). Neuronal subtype markers also displayed spatial patterns consistent with their annotations: Ntrk3low+Ntrk2 Aδ-LTMRs showed a high *Ntrk2* but low *Ntrk3* transcript abundance (Figure 2H(a)), whereas Ntrk3high+Ntrk2 Aβ RA-LTMRs and Ntrk3high+S100a16 Aβ SA-LTMRs enriched for *Ntrk3* transcripts but differed in their *Ntrk2* and *S100a16* expression patterns (Figure 2H(b)). Together, these concordant spatial patterns between cell identities and marker genes transcripts supported the robust quality of the spatial data, segmentation, and cell-type annotation, and established a foundation for three-dimensional reconstruction and downstream spatial analyses.

### Generating a whole-organ three-dimensional (3D) atlas for the mouse TG

To resolve the cellular organization of the mouse TG beyond individual 2D sections, we reconstructed the complete left and right ganglia in three dimensions (Figures 3A and 3B; Movie S1). Briefly, consecutive Xenium sections were first registered using VALIS^25^. Within aligned neighboring sections, neurons sharing the same annotation were linked through mutual-best matching. These initial neuronal correspondences were further refined using thin-plate spline (TPS) transformations to account for local nonlinear deformation between sections. Matched neurons were then assembled into cross-section chains, and a dynamic-programming procedure was used to determine the optimal chain breakpoints. Up to three adjacent sections from the same neuron could be merged into a single reconstructed neuron and all sections are integrated into a common three-dimensional coordinate system (see Methods and Supplementary Note, Figure 1C). As expected, matched neuronal chains remained spatially coherent across consecutive sections, with minimal crossing or abrupt displacement between neighboring sections (Figure 3C).

**Figure 3.**
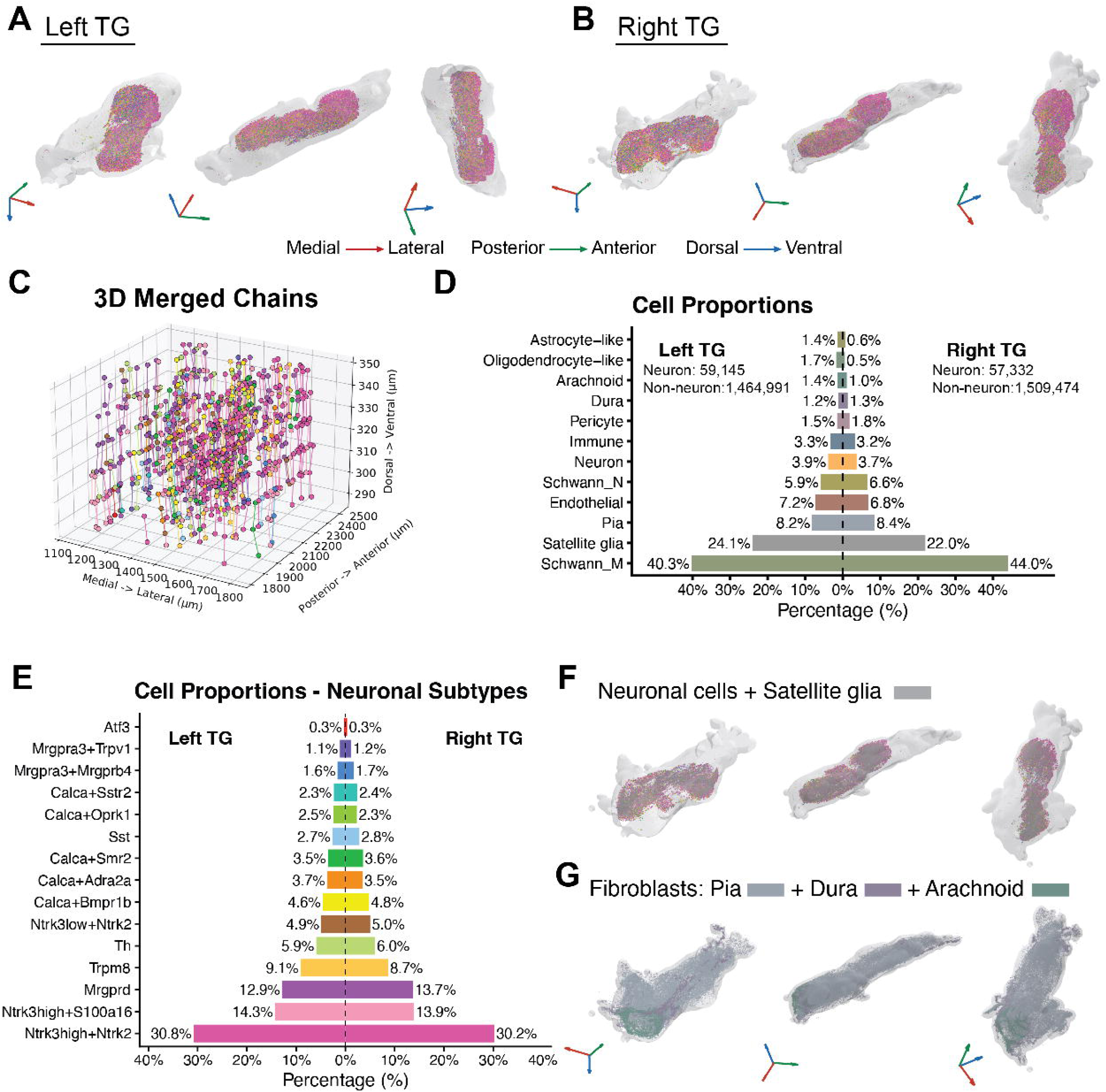
A whole-organ three-dimensional atlas resolves the cellular architecture of the mouse TG. (A-B) Three-dimensional reconstructions of the left TG (A) and right TG (B) shown from three viewing angles. Cells are colored by annotations. (C) Representative annotation-guided cell chains connecting six serial sections from the right TG after section alignment, thin-plate-spline refinement, and cross-section cell merging. The spatial coherence of the chains and the absence of obvious crossing links support the consistency of the 3D reconstruction. (D-E) Bidirectional bar plots comparing the proportions of annotated cell types (D) and neuronal subtypes (E) between the reconstructed left and right TGs. (F-G) Three-dimensional distribution of neurons and satellite glia (F) and fibroblast subtypes (G) in the reconstructed right TG, shown from three viewing angles. Colors not otherwise specified indicate neuronal subtypes.

The final 3D atlas contained 3,090,942 cells (left TG: 1,524,136 cells; right TG: 1,566,806 cells), including 116,477 neurons (left TG: 59,145 cells; right TG: 57,332 cells) and 2,974,465 non-neuronal cells (left TG: 1,464,991 cells; right TG: 1,509,474 cells). The reconstructed left and right TGs exhibited closely matched cell-type compositions, with myelinating Schwann cells and satellite glia cells as the most abundant cell types (Figures 3D and S6A). Neurons accounted for 3.9% of cells in the left TG and 3.7% in the right TG. The neuronal subtype distributions were also similar between the two sides (Figure 3E). Notably, the cell compositions of the neuronal subtypes in this spatial atlas spans approximately two orders of magnitude (Figures 3E and S6B), ranging from the most abundant cell type, Ntrk3high+Ntrk2 Aβ RA-LTMRs (30.5% of total neuronal cells), to the rarest cell type, Atf3 (0.3% of total neuronal cells). This broad dynamic range highlights the sensitivity of the datasets and the robustness of the annotation, enabling detection and spatial mapping of both dominant and low-frequency neuronal populations *in situ*.

This 3D spatial atlas recapitulated key anatomical features of the mouse TGs (Figure S7). Consistent with known TG organization, neuronal somata formed clusters and were tightly ensheathed by satellite glial cells (Figure 3F and S8A; Movie S2), whereas Schwann cells aligned along nerve fiber bundles that traverse the ganglion (Figure S7). Vascular structures and scattered immune cells were interspersed throughout the tissue (Figure S7, Movies S3 and S4). Oligodendrocyte-like and astrocyte-like cells were enriched on the proximal/root side of the ganglion (Figure S7, Movie S5). Fibroblasts were organized into distinct layers, with dura and arachnoid fibroblasts occupying the peripheral regions and pia fibroblast intermingled within the ganglion (Figure 3G and S8B, Movie S6). Thus, the reconstructed models preserved both the global anatomy of the TG and the local spatial relationships among its major cellular populations, providing a three-dimensional framework for analyzing neuronal organization and cellular microenvironments.

### Neuronal subtypes exhibit axis-dependent spatial gradients and neighborhood relationships

The 3D spatial atlas of the mouse TG enables high-resolution analysis of cellular organizations along the organ’s anatomical axes. We observed that the relative compositions of cell types and neuronal subtypes varied along the dorsoventral (DV), anteroposterior (AP), and mediolateral (ML) axes (Figures 4A, S9-S13). Left and right TGs showed similar spatial patterns at both the cell-type and neuronal-subtype levels (Figures 4A, S9-S13).

**Figure 4.**
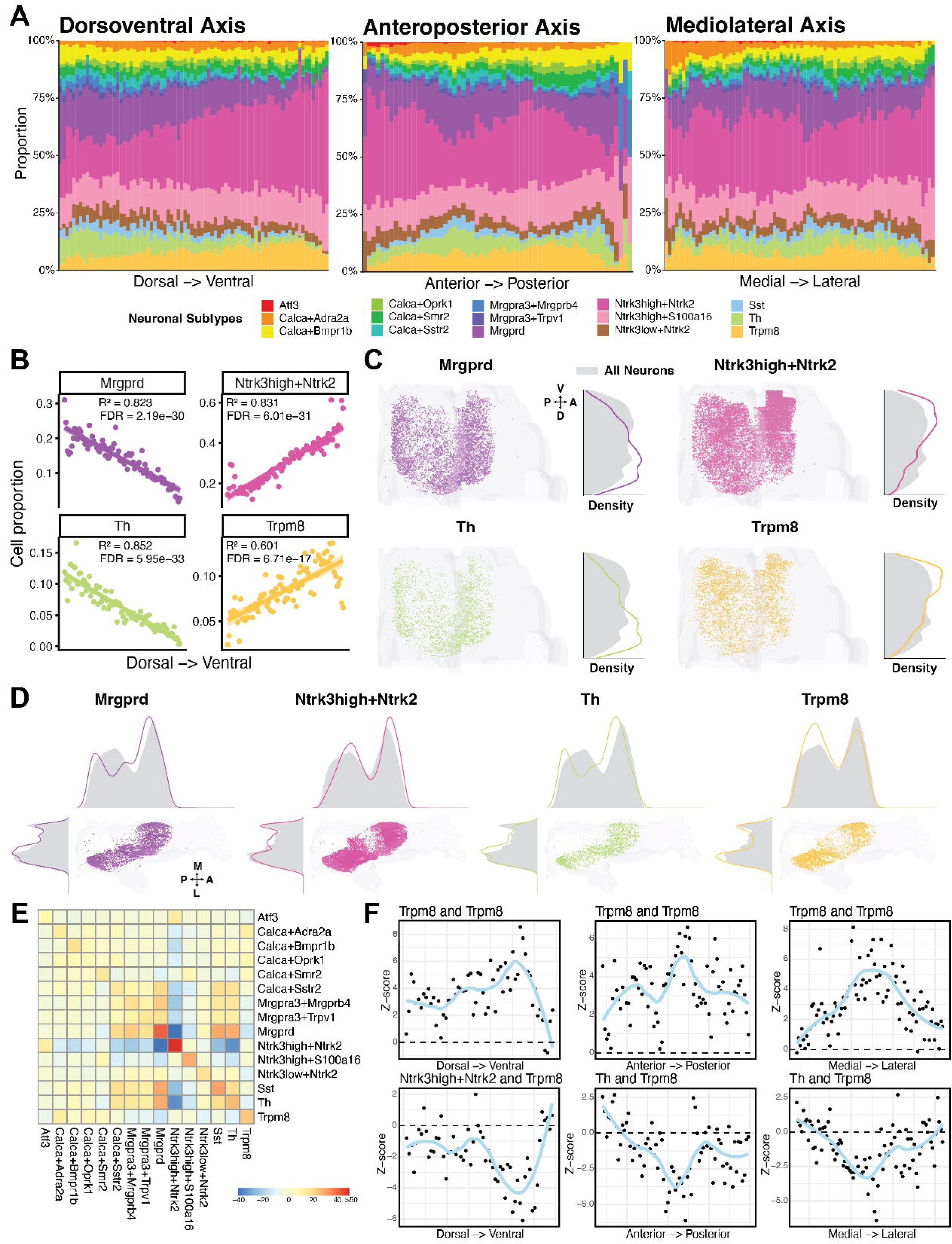
Neuronal subtypes exhibit axis-dependent spatial gradients and neighborhood relationships. (A) Stacked bar plots showing the relative composition of neuronal subtypes along the dorsoventral (DV), anteroposterior (AP), and mediolateral (ML) axes of the reconstructed right TG. (B) Proportions of Ntrk3high+Ntrk2 Aβ RA-LTMRs, Mrgprd nociceptors, Th cLTMRs, and Trpm8 thermoreceptors along the DV axis. Lines indicate linear regression fits. R^2^ and false-discovery-rate-adjusted p values are shown. (C-D) Spatial distributions of the four selected neuronal subtypes projected onto the AP-DV (C) and AP-ML (D) planes. Marginal density plots show the corresponding subtype distributions along each anatomical axis. (E) Neighborhood enrichment z scores among neuronal subtypes. Positive values indicate greater local enrichment than expected following permutation of neuronal subtype labels, whereas negative values indicate relative spatial depletion. (F) Neighborhood enrichment profiles involving Trpm8 thermoreceptors along the DV, AP, and ML axes. Profiles show Trpm8 self-enrichment and its pairwise enrichment with selected neuronal subtypes, illustrating axis-dependent changes in local neuronal associations.

One striking observation is that the composition of neuronal subtypes showed prominent gradients along the DV axis (Figures 4A, S10A, and S11). Among the most abundant neuronal populations, Ntrk3high+Ntrk2 Aβ RA-LTMRs showed a significant increase along the DV axis, whereas Mrgprd nociceptors decreased along the axis (Figures 4B and 4C; Movie S7). Th cLTMRs decreased toward the ventral end, while Trpm8 thermoreceptors were enriched toward the ventral region (Figures 4B and 4C; Movie S7). Despite their lower overall abundance, Mrgpra3+Trpv1 pruriceptors, Mrgpra3+Mrgprb4 cLTMRs, and Sst pruriceptors, also showed significant decreases along the DV axis (Figure S9). In contrast to the predominantly monotonic gradients observed along the DV axis, several neuronal subtypes exhibited multimodal distributions along the AP axis and the ML axis (Figures 4A, 4D, S12, and S13). These patterns may reflect the organization of neuronal somata into multiple spatially separated domains associated with the branched anatomy of the TG, rather than a single continuous gradient along these axes. Together, these results demonstrate that the TG tissue is anisotropic in neuronal subtype organization, with smooth DV gradients superimposed on more complex AP and ML spatial domains.

In addition, the 3D atlas enabled systematic quantification of local cell-type co-enrichment throughout the tissue. As expected, neurons preferentially co-localized with satellite glia and were spatially segregated from myelinating Schwann cells (Figure S14). Among fibroblast populations, arachnoid and dura fibroblasts exhibited stronger self-enrichment, whereas pia fibroblasts showed weaker self-enrichment and enriched neighborhoods with multiple other cell types (Figure S14A). This pattern is consistent with the organization of the meningeal layers surrounding the ganglion, in which arachnoid and dura fibroblasts occupy more spatially segregated compartments, whereas pia fibroblasts are more intermingled with cells within the ganglion^26^. Beyond these expected relationships, neuronal subtypes displayed distinct and non-random neighborhood associations (Figure 4E). In general, each neuronal subtype showed stronger self-enrichment than enrichment with other neuronal populations. For example, Ntrk3high+Ntrk2 Aβ RA-LTMRs exhibited strong self-enrichment, whereas Mrgprd nociceptors were preferentially enriched near themselves, Sst pruriceptors and Th cLTMRs and were spatially depleted from Ntrk3high+Ntrk2 Aβ RA-LTMRs. These patterns indicate that molecularly distinct neuronal populations occupy partially overlapping local environments within the TG.

We further investigated whether these neighborhood relationships varied along the three anatomical axes. We found that neighborhood enrichment between neuronal types fluctuated along axes (Figures S15-S17). Using Trpm8 thermoreceptors as an example, Trpm8 self-enrichment gradually increased toward the ventral region before declining near the ventral extreme (Figure 4F). In contrast, neighborhood enrichment between Trpm8 thermoreceptors and Ntrk3high+Ntrk2 Aβ RA-LTMRs decreased and subsequently increased along the same axis. The peak of Trpm8 self-enrichment coincided with the minimum enrichment between these two populations, indicating local Trpm8 clustering accompanied by spatial decoupling from Ntrk3high+Ntrk2 Aβ RA-LTMRs. Along the AP axis, Trpm8 self-enrichment peaked at positions where enrichment between Trpm8 thermoreceptors and Th cLTMRs was reduced. Similarly, along the ML axis, a central peak in Trpm8 self-enrichment coincided with reduced Trpm8-Th neighborhood enrichment. By contrast, Trpm8 and Ntrk3high+Ntrk2 Aβ RA-LTMRs did not show corresponding inverse patterns along the AP or ML axes (Figure S18). These findings reveal a spatially dynamic local organization of neuronal neighborhoods within the mouse TG that cannot be represented by a single, tissue-wide pairwise association.

### 3D neighborhood analysis defines distinct local microenvironments in the mouse TG

Cell-cell interactions between adjacent cells are critical for sensory neuron regulation and homeostasis in the TG^21,27^. In many tissue types, repetitive patterns of local cellular composition, termed neighborhoods, have been observed^28^, which implies close and functional intercellular interaction networks within these neighborhoods. Based on the 3D spatial map, we identified ten local microenvironmental neighborhoods, comprising five non-neuronal neighborhoods and five neuronal neighborhoods. These neighborhoods occupied distinct but partially intermingled regions of the TG and recapitulated several features of its anatomical organization (Figures 5A, 5B, and S19A; Movie S8).

**Figure 5.**
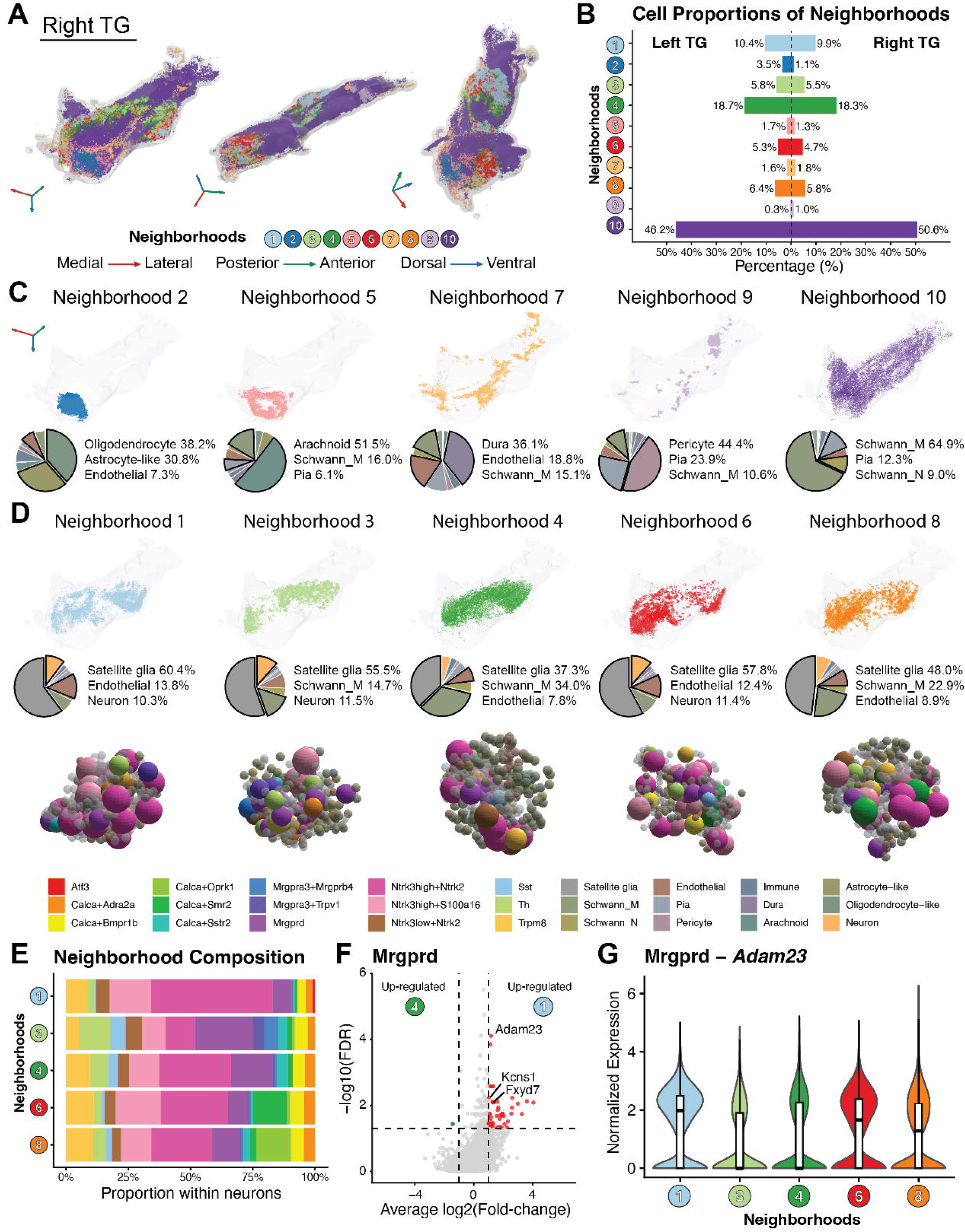
Three-dimensional neighborhood analysis defines distinct cellular microenvironments in the mouse TG. (A) 3D reconstruction of the right TG colored by cellular neighborhood and shown from three angles. (B) Proportions of cells assigned to each neighborhood in the reconstructed left and right TGs. (C-D) 3D distributions of the five non-neuronal neighborhoods (C) and five neuronal neighborhoods (D). Pie charts summarize the cell-type composition of the 100 nearest neighbors surrounding cells assigned to each neighborhood. The three most abundant neighboring cell types and their proportions are highlighted. Representative local cellular arrangements for the neuronal neighborhoods are shown at the bottom of (D). (E) Stacked bars showing the neuronal subtype composition among neuronal cells within the 100 nearest neighbors of cells assigned to each neuronal neighborhood. (F) Volcano plot showing neighborhood-associated differential gene expression between Mrgprd nociceptors assigned to Neighborhoods 1 and 4, based on post-Xenium Visium HD profiles. Positive and negative average log2 fold-change values indicate higher expression in Neighborhood 1 and Neighborhood 4, respectively. Dashed lines indicate thresholds of adjusted p value < 0.05 and absolute log2 fold change > 1. (G) Violin plot showing normalized *Adam23* expression in Mrgprd nociceptors across neuronal neighborhoods. Expression values were derived from post-Xenium Visium HD data aligned to Xenium-derived cell segmentations and annotations.

The five non-neuronal neighborhoods represented distinct central glial, meningeal, vascular, stromal, and axon-associated microenvironments (Figures 5C and S19B). Neighborhood 2, comprised predominantly by oligodendrocyte-like (38.2%) and astrocyte-like (30.8%) cells, was detected toward to caudal portion of the ganglion where trigeminal axons project toward the brainstem, consistent with microenvironments near the trigeminal root entry or transition zone where glial identity shifts from peripheral Schwann-cell to central oligodendrocyte/astrocyte compartments. Neighborhood 5 showed the strongest enrichment for arachnoid fibroblasts (51.5%) with contributions from myelinating Schwann cells (16.0%), and was located at the TG boundaries, consistent with arachnoid-associated tissue layers within the dural recess that surrounds the TG. Neighborhood 7 was enriched in dura fibroblasts (36.1%) and endothelial cells (18.8%), defining a vascularized dura-associated compartment. Neighborhood 9 contained high proportions of pericytes (44.4%) and pia fibroblasts (23.9%), consistent with a perivascular stromal microenvironment at the interface between vascular structures, connective tissue, and axon-containing regions. Finally, Neighborhood 10 was dominated by myelinating Schwann cells (64.9%), together with pia fibroblasts (12.3%) and non-myelinating Schwann cells (9.0%), defining an axon-rich Schwann cell-associated microenvironment within the TG. Notably, nearly half of all cells in the reconstructed ganglia were assigned to this Schwann cell-dominated Neighborhood 10 (Figure 5B), consistent with the extensive axonal architecture of the TG.

We identified five neuronal neighborhoods (Neighborhood 1, 3, 4, 6, and 8), and 97.6% of neurons were assigned to one of these neuronal neighborhoods. Among the five neuronal neighborhoods, Neighborhoods 1 and 4 were the most prevalent, containing 28.5% and 24.7% of neurons, respectively, followed by Neighborhood 3 (16.4%), Neighborhood 6 (14.7%), and Neighborhood 8 (13.3%) (Figure S19C). These neighborhoods occupied the major neuronal soma-containing regions of the TG but differed in both their supporting-cell and neuronal-subtype compositions (Figure 5D and Movie S9). Neighborhoods 1, 3, and 6 shared a strongly satellite glia-dominant architecture. Satellite glia accounted for more than 55% of neighboring cells, while neurons constituted approximately 10%-12%, suggesting neuronal soma-centered microenvironments in which sensory neuronal cell bodies are closely ensheathed by satellite glia. Neighborhood 8 displayed an intermediate organization, with satellite glia remaining the dominant neighboring population (48.0%) but with a greater contribution from myelinating Schwann cells (22.9%). Neighborhood 4 showed a more pronounced shift toward a Schwann cell-associated microenvironment. It contained fewer satellite glia (37.3%) and neurons (5.0%) but substantially more myelinating Schwann cells (34.0%) than the other neuronal neighborhoods. Neighborhood 4 also contained the highest proportion of immune cells among the neuronal neighborhoods (3.6%). These features suggest that Neighborhood 4 represents a neuronal microenvironment positioned closer to Schwann cell-associated axonal structures and with relatively greater immune-cell representation. Thus, although all five neuronal neighborhoods contained neurons and their associated supporting cells, they varied in the balance between soma-associated satellite glia and axon-associated Schwann cells within their local cellular surroundings. At higher resolution, the five neighborhoods differed in the neuronal subtypes represented among their local neuronal neighbors (Figure 5E). Neighborhood 1 was strongly enriched in Ntrk3high+Ntrk2 Aβ RA-LTMRs, which accounted for 48.8% of its neuronal neighbors. In contrast, Neighborhood 3 was enriched in nociceptive, pruriceptive, and C-LTMR populations, showing the highest proportions of Mrgprd nociceptors (23.4%), Th cLTMRs (12.7%), Sst pruriceptors (6.2%), Mrgpra3+Mrgprb4 cLTMRs (5.8%), and Mrgpra3+Trpv1 pruriceptors (4.3%) among the five neuronal neighborhoods. Neighborhood 6 was selectively enriched in Calca+Smr2 Aδ-HTMRs, which constituted 13.6% of its neuronal neighbors but less than 3% in each of the other neighborhoods. Similarly, Neighborhood 8 was distinguished by enrichment of Calca+Oprk1 nociceptors, which represented 14.0% of its neuronal neighbors but approximately 1% or less in most other neighborhoods. By contrast, Neighborhood 4 displayed a more balanced neuronal subtype composition without a single strongly dominant population. Together, these findings reveal distinct local combinations of sensory neuronal subtypes and supporting-cell populations across the TG tissue, suggesting the existence of functional local compartments.

### Microenvironment can modestly shape neuron transcriptomics in TG

We further hypothesize that the microenvironment (neighborhood) of neuronal cells, and the identity of cells that reside in it, may affect their transcriptomics. To test this hypothesis across a broader spectrum of genes, we generated post-Xenium VisiumHD data from four matched Xenium sections and aligned the Xenium cell segmentation onto the corresponding VisiumHD profiles (Fig. S20). This strategy enabled whole-transcriptome comparison of the same neuronal subtype located in different cellular neighborhoods. Indeed, neighborhood-associated transcriptional differences within the same neuronal subtype are observed (Table S2). Overall, 653 of 8,108 tested genes (8.05%) showed differential expression in at least one within-subtype neighborhood comparison (adjusted p-value < 0.05, |log2(fold-change)| > 1), indicating that while the transcriptomics profile is largely preserved across neighborhoods, expression of a selected set of genes varies among local microenvironmental context.

For example, compared to cells in Neighborhood 4, Mrgprd neurons in Neighborhood 1 showed higher expression of *Fxyd7*, *Kcns1*, and *Adam23* (Figures 5F, 5G, and S21). *Fxyd7* encodes a neuron-enriched regulator of Na^+^/K^+^-ATPase activity, whereas *Kcns1* encodes the modulatory voltage-gated potassium-channel subunit K_v_9.1, which contributes to the control of sensory neuron excitability^29,30^. *Adam23* encodes a neuronal cell-surface protein that regulates the trafficking, surface expression, and currents of Kv1-containing potassium-channel complexes^31^. Together, these results suggest that fine-tuning of ion homeostatic and electrophysiological programs may be a consequence of local neighborhood context. Thus, these data provide a basis for an additional level of functional diversity in somatosensory trigeminal neurons.

### Branch-associated domains exhibit distinct spatial organization

The trigeminal ganglion is anatomically organized into three major branches: ophthalmic (V1), maxillary (V2), and mandibular (V3) branches^32^. Previous anatomical and tracing studies have demonstrated a somatotopic organization in the TG, in which neurons projecting to distinct facial territories are positioned in corresponding, partially segregated regions of the ganglion^32–36^. Leveraging our 3D spatial atlas, we manually delineated three ‘branch’ domains roughly corresponding to the V1, V2, and V3 regions and compared neuronal subtype composition across domains (Figures 6A and 6B). Interestingly, neuronal subtype proportions differed among the three anatomically defined domains (Figure 6C). For example, the V1-associated domain showed an increased proportion of Calca+Adra2a nociceptors (7.1%) relative to the V2- (3.1%) and V3-associated (2.0%) domains. The V2-associated domain contained the highest proportions of Ntrk3high+Ntrk2 Aβ RA-LTMRs (33.0%) and Trpm8 thermoreceptors (11.1%). In contrast, the V3-associated domain showed increased proportions of Th cLTMRs (7.7%), Sst pruriceptors (4.2%), and Calca+Bmpr1b Aδ-HTMRs (6.1%). Notably, Ntrk3high+Ntrk2 Aβ RA-LTMRs and Ntrk3high+S100a16 Aβ SA-LTMRs were present at relatively comparable ratios in the V3-associated domain (19.9% and 16.7%, respectively). In contrast, V1- and V2-associated domains showed an approximately two-fold increase in Aβ RA-LTMRs proportions relative to SA-LTMRs: these populations represented 27.8% vs 13.2% of neurons in V1-associated domain and 33.0% vs 16.3% in V2-associated domain, respectively. These branch-associated shifts in LTMR composition are consistent with the notion that V3 oral and mandibular afferents may engage distinct mechanosensory programs compared to V1 and V2^4,5,37^.

**Figure 6.**
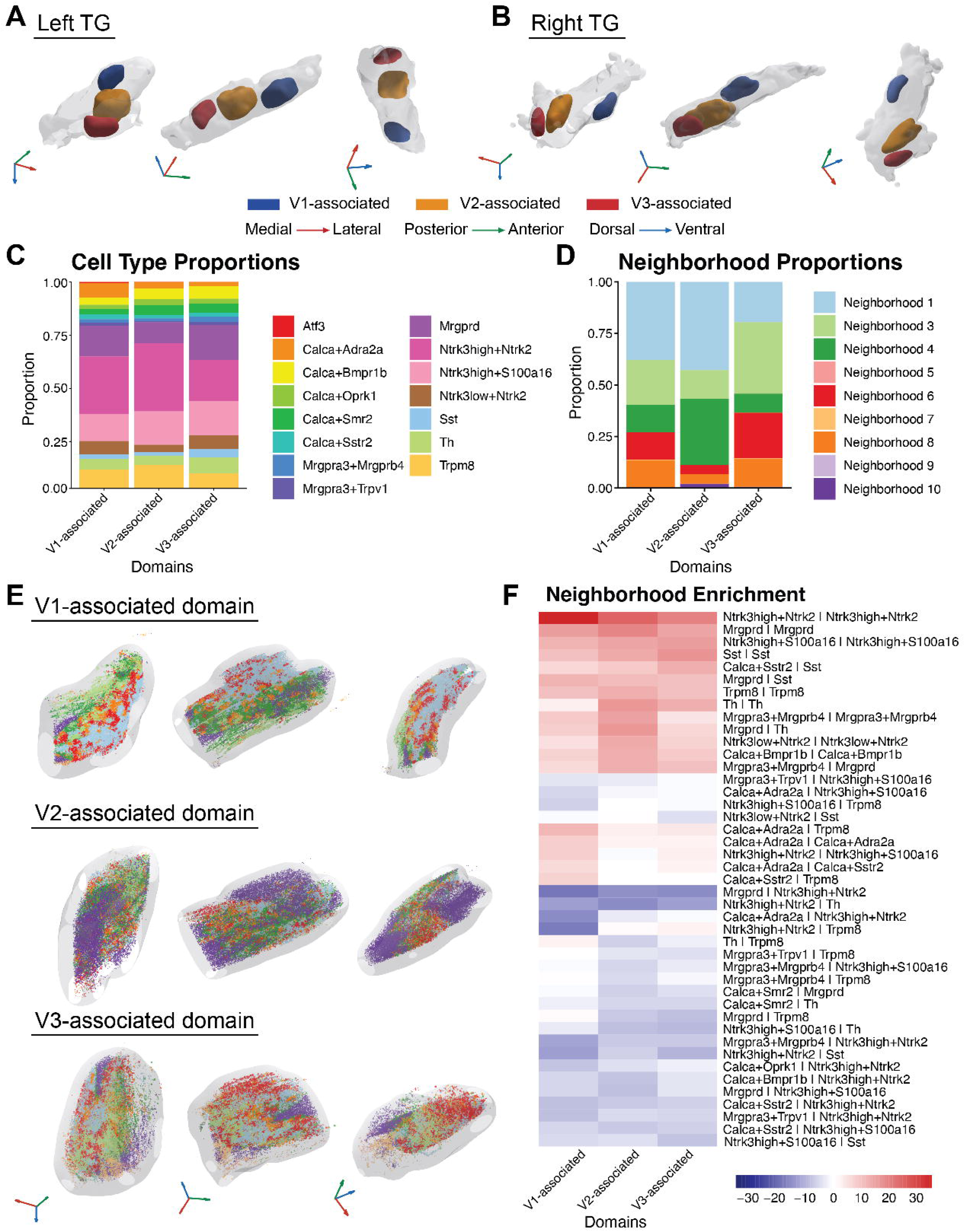
Branch-associated domains exhibit distinct cellular and neighborhood organization. (A-B) 3D reconstructions of the left TG (A) and right TG (B) showing the branch-associated domains from three viewing angles. (C-D) Stacked bar plots showing the neuronal subtype composition (C) and neighborhood composition (D) of the branch-associated domains. (E) Magnified 3D views of the branch-associated domains shown from three viewing angles and colored by neighborhood identity, illustrating domain-specific neighborhood organization. (F) Heatmap showing neighborhood enrichment z scores for selected pairs of neuronal subtypes within the branch-associated domains.

The branch-associated domains also differed in their neuronal neighborhood composition (Figures 6D and 6E). Neighborhood 1 was the most abundant neuronal neighborhood in both the V1- and V2-associated domains, accounting for 37.9% and 42.9% of neurons, respectively. The V2-associated domain also contained a high proportion of Neighborhood 4 (32.1%). In contrast, the V3-associated domain showed a pronounced shift toward Neighborhoods 3 and 6, which accounted for 34.7% and 22.1% of its neurons, respectively. These differences provide an additional basis for regional specialization of sensory neuron microenvironments across trigeminal divisions.

We next asked whether branch-associated domains also differed in local neuronal co-localization patterns. Overall, most neuronal subtype pairs showed broadly similar co-localization patterns across the domains, whereas a subset exhibited inter-domain differences (Figures 6F and S22). For example, within the V1-associated domain, Trpm8 thermoreceptors showed stronger co-localization with Calca+Adra2a nociceptors, while showing lower co-enrichment with Ntrk3high+Ntrk2 Aβ RA-LTMRs than in the V2- and V3-associated domains. Notably, Trpm8 thermoreceptors and Ntrk3high+Ntrk2 Aβ RA-LTMRs were both most abundant in the V2-associated domain, indicating that local co-localization patterns were not determined solely by the overall abundance of the constituent neuronal subtypes. Together, these domain-specific spatial relationships suggest branch-associated differences in sensory neuronal organization across the three trigeminal divisions.

### Evaluation of the *Trpv1*-Cre reporter spatial pattern

Reporter genes are commonly used to approximate endogenous gene expression patterns, often through knock-in or transgenic Cre driver lines. When crossed to Cre-dependent reporter alleles, reporter expression is activated in a pattern intended to reflect the endogenous gene expression. One widely used Cre line, *Trpv1*-Cre, labels broad populations of nociceptors in primary sensory ganglia, including peptidergic and non-peptidergic C-fiber and Aδ nociceptor classes, while largely excluding low-threshold mechanoreceptors^38–40^. Because *Trpv1*-Cre reporters capture the entire TRPV1+ lineage rather than strictly adult TRPV1-expressing neurons, reporter-positive populations can substantially exceed endogenous TRPV1 expression^41,42^. However, the reporter-positive subtype composition and its quantitative concordance with endogenous *Trpv1* expression have not been systematically characterized.

To fully characterize *Trpv1*-Cre reporter line activity, we profiled eight TG sections from an *Trpv1*-Cre; Ai140 mice (79-day-old, female) using the custom-designed TG Xenium gene panel, following the same experimental and analytical pipeline as the TG spatial atlas. In total, we characterized 208,276 cells, including 196,609 non-neuronal cells and 11,667 neuronal cells. Importantly, cell proportions were consistent to those observed in the TG atlas at both the cell type and neuronal subtype levels indicating the generalizability of those data (Figures S23A and S23B). The spatial distribution of eGFP transcripts largely overlapped with *Trpv1* transcripts, while eGFP showed consistently higher signal intensity (Figures 7A and S23C). This pattern was observed in both neuron-enriched regions and interstitial regions (Figures 7A and S23C).

**Figure 7.**
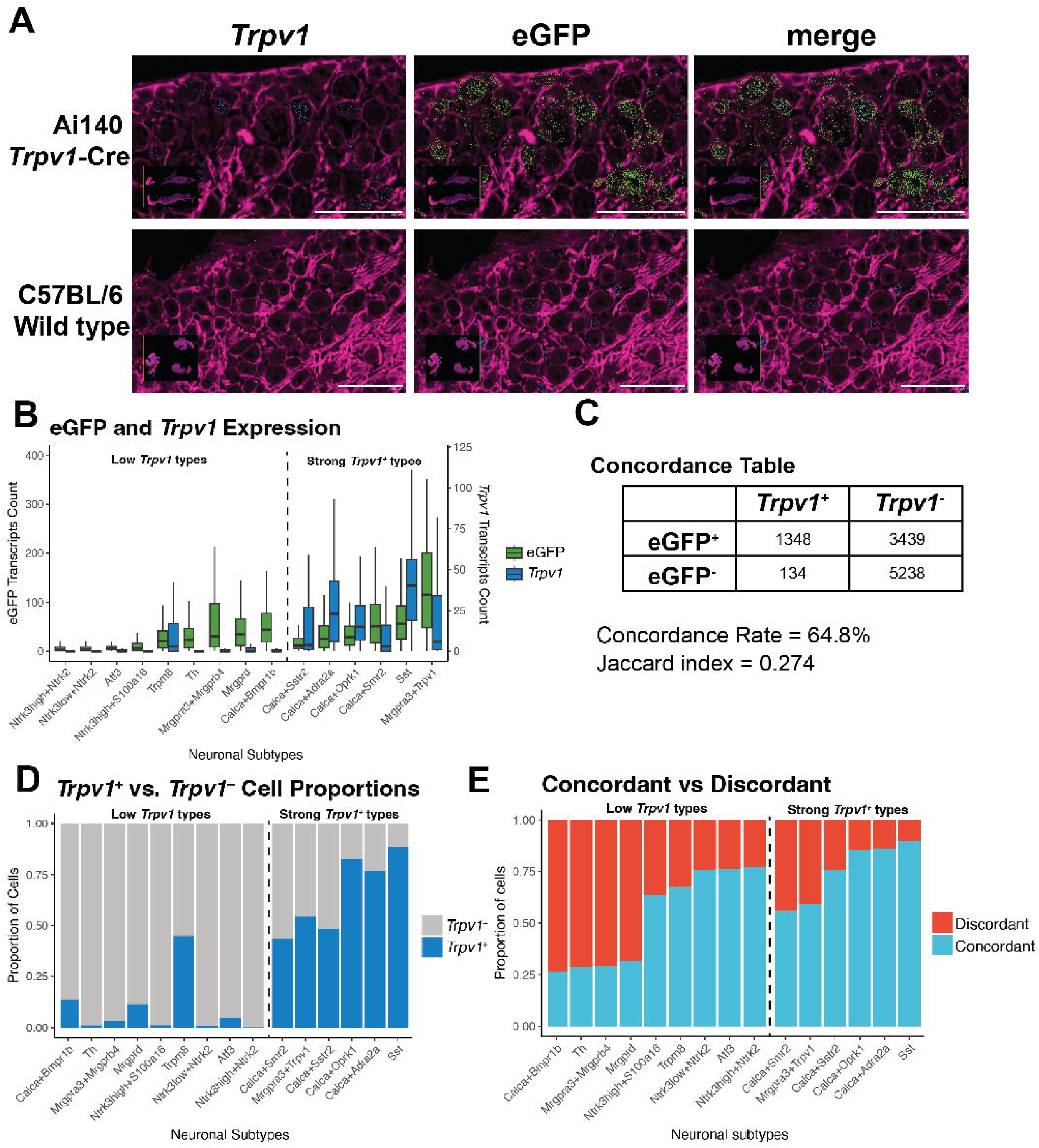
Evaluation of Trpv1-Cre reporter fidelity across mouse TG neuronal subtypes. (A) Representative Xenium images of TG sections from a Trpv1-Cre;Ai140 mouse and a C57BL/6 wild-type mouse, showing detected *Trpv1* transcripts (blue) and *eGFP* transcripts (green). Images highlight the neuron-enriched areas. Scale bars, 100 µm. (B) Distributions of *Trpv1* and *eGFP* transcript counts across the 15 neuronal subtypes in the Trpv1-Cre;Ai140 TGs. Neuronal subtypes with relatively high endogenous *Trpv1* expression in snRNA-seq datasets were classified as strong *Trpv1*^+^ types; the remaining subtypes were classified as low *Trpv1* types. (C) Two-by-two concordance table showing the numbers of eGFP+/Trpv1-, eGFP+/Trpv1-, eGFP-/Trpv1+, and eGFP-/Trpv1- neurons. The overall concordance rate and Jaccard index are indicated. (D) Proportions of Trpv1^+^ and Trpv1^-^ neurons within each neuronal subtype. (E) Proportions of concordant and discordant neurons within each neuronal subtype. Concordant cells include eGFP+/Trpv1+ and eGFP-/Trpv1- cells, whereas discordant cells include eGFP+/Trpv1- and eGFP-/Trpv1+ cells.

We first investigated the concordance between *Trpv1* transcript detection in the spatial data and endogenous *Trpv1* expression from the snRNA-seq data^18^. In both spatial and snRNA-seq data, Calca+Adra2a, Calca+Oprk1, Calca+Smr2, Calca+Sstr2, Mrgpra3+Trpv1, and Sst showed relatively high *Trpv1* expression (Figures 7B and S24A), and were therefore designated as ‘strong’ *Trpv1^+^* types, whereas the remaining neuronal subtypes were classified as ‘low’ *Trpv1* types. Next, we then investigated the extend of overlap between *Trpv1* transcript and GFP transcripts in the *Trpv1*-Cre reporter line. Overall, *Trpv1* and *eGFP* transcript counts were positively correlated (Figure S24B). Strong *Trpv1^+^* types generally exhibited elevated *eGFP* transcripts abundance, however, several low *Trpv1* types also showed high *eGFP* transcript levels, including Th, Mrgprd, Mrgpra3+Mrgprb4, and Calca+Bmpr1b (Figures 7B and S24B). To quantify the relationship between reporter and transcript detection, we binarized *eGFP* and *Trpv1* expression using thresholds that separated small dropout or weak-detection group from the broader detected-positive group, and summarized the results in a 2 x 2 concordance table (Figure 7C). Among *Trpv1*+ cells, 91.0% were *eGFP*+, indicating that *Trpv1*-Cre activation captured the vast majority of Trpv1-positive neurons. Within the strong *Trpv1*+ neuronal classes, an average of 64.9% of cells were classified as *Trpv1*+, with Sst, Calca+ Adra2a, and Calca+Oprk1 showing relatively high detected fractions (>75%), whereas Calca+Sstr2, Calca+Smr2, and Mrgpra3+Trpv1 showed lower fractions of approximately 50% (Figure 7D). Notably, although Trpm8 thermoreceptors were classified as a low *Trpv1* type based on the snRNA-seq reference, the proportion of *Trpv1^+^* Trpm8 neurons in the spatial dataset was comparable to that observed for Calca+Smr2 neurons (Figure 7D). At the same time, we also observed strongly asymmetric discordance, with substantially more *eGFP*+/*Trpv1*- cells than *eGFP*-/*Trpv1*+ cells, yielding an overall concordance rate of 64.8% and a Jaccard index of 0.274 (Figure 7C). When stratifying by neuronal subtypes, concordance varied across classes (Figure 7E). Strong *Trpv1^+^* types still showed non-neglectable discordant fractions, whereas among low *Trpv1* types, Th, Mrgprd, Mrgpra3+Mrgprb4, and Calca+Bmpr1b showed high discordant fractions, largely driven by *eGFP* labeling in cells with low or undetected *Trpv1* transcripts (Figures 7D, 7E, and S24C). This pattern is consistent with the historical lineage of *Trpv1* expression that should be captured by the constitutive reporter, though incomplete *Trpv1* transcript detection or Cre leakiness may also contribute to this discrepancy. Together, these results indicate that *Trpv1*-Cre-based labeling was enriched in *Trpv1*-high nociceptor populations but does not perfectly map onto detectable adult Trpv1 transcript expression across neuronal subtypes. While these results indicate that *Trpv1*-Cre label nociceptors, it underscores the importance of careful control experiments when examining *Trpv1*-Cre-defined populations. More broadly, this analysis also highlights the unique strength of the spatial transcriptomic technologies to evaluate the performance and specificity of Cre reporter lines at single-cell resolution in a way that was impossible before.

## DISCUSSION

In this study, we present a whole-organ, single-cell-resolved three-dimensional spatial atlas of the mouse trigeminal ganglion (TG). This spatial atlas, resolving 26 neuronal and non-neuronal cell types, extends prior scRNA-seq and snRNA-seq efforts by adding three-dimensional spatial context and uncovering continuous anatomical gradients, spatially dynamic neuronal relationships, recurrent multicellular neighborhoods, and branch-associated domain differences that were not accessible previously^18,19,43^. Together, these data provide a reference for TG microanatomy and a resource for interpreting region-specific sensory and pain-related functions in both physiological and disease contexts.

A central finding of this study is that several cell types in the mouse TG exhibits heterogeneous spatial distribution across multiple anatomical scales. At the global level, neuronal subtype composition varied along the dorsoventral axis, with smooth and opposing shifts in the relative abundance of several neuronal populations. Among the most abundant populations, Ntrk3high+Ntrk2 Aβ RA-LTMRs and Mrgprd nociceptors showed opposing dorsoventral gradients, whereas Th cLTMRs and Trpm8 thermoreceptors also displayed distinct axis-associated distributions. In contrast, several neuronal subtypes exhibited bimodal or multimodal distributions along the anteroposterior and mediolateral axes. These patterns may reflect the organization of neuronal somata into multiple spatially separated domains associated with the branched anatomy of the TG. Thus, the 3D atlas reveals an anisotropic organization in which smooth dorsoventral gradients are superimposed on more complex anteroposterior and mediolateral spatial domains. At the local level, neuronal somata formed dense clusters closely ensheathed by satellite glia, whereas Schwann cells aligned with axonal structures traversing the ganglion. This organization is consistent with classic descriptions of TG structure, in which neuronal somata are surrounded by satellite glia and axonal processes are associated with Schwann cells, but here these relationships are resolved comprehensively across the whole organ and linked directly to molecularly defined cell identities^32,44,45^. We also found most neuronal populations showed stronger self-enrichment than enrichment with other neuronal populations, while these relationships varied along the dorsoventral, anteroposterior, and mediolateral axes. These findings indicate that local neuronal organization cannot be represented by a single tissue-wide pairwise association and may reflect subtype-specific spatial logic related to developmental positioning, peripheral target innervation, or specialized sensory function. The developmental origin of this organization is particularly intriguing, as the TG is assembled from both neural crest- and placode-derived sensory neuron populations^46–48^. These populations differ in their timing of neurogenesis and spatial contributions during trigeminal gangliogenesis^46,49^. The subtype-specific gradients and neighborhood relationships observed here may therefore retain spatial features established during development through differences in lineage, developmental timing, migration, or target innervation^47^. Lineage-resolved spatial profiling across TG development will be needed to distinguish among these possibilities.

We found that the TG contains recurrent local microenvironments, composed of characteristic combinations of neuronal and non-neuronal cell types. Cell-cell relationships between adjacent neurons and glia are important for sensory neuron regulation and homeostasis, and recurrent patterns of local cellular composition have been identified across diverse tissues^21,27,28^. In the TG, the non-neuronal neighborhoods recapitulated key anatomical compartments, including meningeal and vascular territories, a proximal central-glial transition region, and Schwann cell-associated axonal microenvironments. The spatial segregation of arachnoid- and dura-associated fibroblasts and the broader distribution of pia-associated fibroblasts were also consistent with the layered organization of meningeal fibroblast populations^26^. Notably, nearly half of all cells were assigned to a myelinating Schwann cell-dominated neighborhood, consistent with the extensive axonal architecture of the TG.

The neuronal neighborhoods were particularly informative. Although they shared a broadly similar local architecture dominated by satellite glia and Schwann cells, they differed in supporting-cell composition, spatial distribution, and representation of specific neuronal subtypes. Neighborhoods 1, 3, and 6 were strongly dominated by satellite glia, consistent with neuronal soma-centered microenvironments, whereas Neighborhood 4 contained relatively more myelinating Schwann cells and immune cells. Neighborhood 1 was enriched in Ntrk3high+Ntrk2 Aβ RA-LTMRs, Neighborhood 3 in nociceptive, pruriceptive, and C-LTMR populations, Neighborhood 6 in Calca+Smr2 Aδ-HTMRs, and Neighborhood 8 in Calca+Oprk1 nociceptors. These findings indicate that TG neurons are not randomly intermingled but are instead assembled into recurrent spatially organized local microenvironments characterized by distinct combinations of sensory neuronal subtypes and supporting-cell populations. The recurrence of these subtype-specific cellular neighborhoods raises the possibility that aspects of the adult TG microenvironment are established during ganglion development. Cell-cell interactions are critical for trigeminal ganglion assembly, and neuron–glia functional units continue to acquire their mature spatial organization during postnatal development^47,50^. The spatial associations identified here may therefore reflect, at least in part, developmental processes that are maintained in the mature TG. Spatial and lineage-resolved analyses across development will be required to determine how these neighborhoods arise.

Importantly, neighborhood context was associated with modest transcriptional divergence within individual neuronal subtypes. 8% of tested genes showed differential expression in at least one within-subtype neighborhood comparison, suggesting that local context would not broadly reprogram neuronal identity. Instead, the observed changes point to selective fine-tuning of neuronal state and function. For example, Mrgprd neurons in Neighborhood 1 showed higher expression of *Fxyd7*, *Kcns1*, and *Adam23* than those in Neighborhood 4. *FXYD7* is a regulator of Na^+^/K^+^-ATPase activity and may contribute to the maintenance of transmembrane ion gradients^29^. *KCNS1* encodes K_v_9.1, a modulatory voltage-gated potassium-channel subunit implicated in the regulation of sensory-neuron excitability^30^. *ADAM23* regulates the trafficking, surface expression, and currents of K_v_1-containing potassium-channel complexes^31^. Together, these findings support a model in which neighborhood organization provides a local microenvironmental framework associated with selective tuning of ion-homeostatic and electrophysiological programs while preserving core neuronal subtype identity.

Our branch-based analyses further showed that TG organization is linked to the three trigeminal divisions. Previous anatomical and tracing studies have demonstrated a somatotopic organization in the TG, in which neurons projecting to distinct facial territories are positioned in corresponding, partially segregated regions of the ganglion^32–35^. Consistent with this organization, the branch-associated domains differed in neuronal subtype composition. The V1-associated domain was enriched in Calca+Adra2a nociceptors, the V2-associated domain contained higher proportions of Ntrk3high+Ntrk2 Aβ RA-LTMRs and Trpm8 thermoreceptors, and the V3-associated domain showed increased proportions of Th cLTMRs, Sst pruriceptors, and Calca+Bmpr1b Aδ-HTMRs. The V3-associated domain also showed a more balanced representation of Aβ RA- and SA-LTMRs than the V1- and V2-associated domains. These branch-associated differences are consistent with the possibility that oral and mandibular afferents engage distinct mechanosensory programs relative to ophthalmic and maxillary afferents^4,5,37^. Apart from individual cell composition, domain-specific differences were also observed in the distribution of neuronal neighborhoods and in local neuronal co-enrichment patterns. These results refine the classical view of trigeminal somatotopy by showing that branch-associated domains are distinguished not only by projection territory but also by neuronal subtype composition, neighborhood architecture, and local neuronal relationships. Such differences may reflect specialization for the distinct peripheral tissues and sensory environments served by each trigeminal division, which encompass craniofacial structures exposed to different mechanical, thermal, and chemical stimuli^1–6,51^.

The Trpv1-Cre analysis illustrates an additional practical application of this spatial resource. By directly quantifying reporter and endogenous transcript distributions in situ, we found that *Trpv1*-Cre labeling was enriched in *Trpv1*-high nociceptor populations but did not perfectly recapitulate detectable adult *Trpv1* expression across neuronal subtypes. Notably, Trpm8 thermoreceptors showed a relatively high proportion of Trpv1-positive cells, comparable to those observed in strong Trpv1+ populations, consistent with previous reports of Trpm8 and Trpv1 co-expression in a subset of mouse TG neurons^51^. Although most neurons with detectable *Trpv1* transcripts were also reporter positive, several *Trpv1*-low populations showed substantial reporter labeling. This discordance likely reflects developmental or historical *Trpv1* expression captured by the constitutive reporter, consistent with previous studies showing that *Trpv1*-lineage labeling extends beyond neurons with high adult *Trpv1* expression^41,52^. Incomplete endogenous transcript detection and a possible smaller contribution from nonspecific reporter activity may also contribute. These findings emphasize that Cre-defined populations should not necessarily be equated with cells expressing the corresponding endogenous gene in adult tissue. More broadly, spatial transcriptomics provides an effective strategy for evaluating reporter fidelity across molecularly defined cell types and anatomical regions.

Certain limitations exist in the current study. The whole-organ atlas was generated from the left and right TGs of one adult male mouse. Although the two ganglia showed highly similar cellular and spatial organization, which was independently validated in the *Trpv1*-Cre mouse, they are from the same donor animal. Inter-animal, sex-, age-, and strain-associated variation therefore remains to be established, particularly when the cost and effort of spatial profiling is further reduced in the future. Second, the targeted Xenium panel could not capture the full transcriptional diversity of the TG. In addition, reconstructing a 3D map based on 2D serial sections depends on computational alignment and cell-matching procedures. Tissue deformation, missing information between sections, and repeated local structures may introduce uncertainty into individual cell correspondences, even when the global reconstructed anatomy remains coherent. Future methods that integrate spatial position, morphology, transcriptomic similarity, and explicit uncertainty estimates may further improve whole-organ reconstruction.

In summary, this study provides a whole-organ, single-cell-resolved 3D spatial atlas of the mouse trigeminal ganglion. Beyond describing the cellular organization of the normal adult TG, this atlas reveals continuous anatomical gradients, spatially dynamic neuronal relationships, recurrent multicellular neighborhoods, and branch-associated specialization. It provides a framework for investigating how spatial cell-type architecture contributes to sensory function and how this organization is altered across injury, inflammation, pain, and disease.

## METHODS

### Mice and Ethics Statement

C57BL/6J wild-type (WT; JAX stock no. 000664) mice were obtained from The Jackson Laboratory (Bar Harbor, ME). *Trpv1*-Cre mice (B6.129-*Trpv1^tm1(cre)Bbm^*/J; JAX stock no. 017769) were crossed with Ai140 reporter mice (B6;129S6-*Igs7^tm140(tetO-EGFP,CAG-tTA2)Hze^*/J; JAX stock no. 034100) to generate *Trpv1*-Cre; Ai140 reporter mice. Mice were housed in the animal vivarium at the University of California, Irvine. Mice were maintained on a standard laboratory chow diet under a 12-hour light/dark cycle with ad libitum access to food and water. The housing environment was controlled at 20–26 °C (68–79 °F) with 30–70% relative humidity.

All experimental procedures involving animals were reviewed and approved by the Institutional Animal Care and Use Committee (IACUC) of the University of California, Irvine, and were conducted in accordance with the National Institutes of Health guidelines for the care and use of laboratory animal.

### Tissue Preparation for Xenium

The trigeminal ganglion (TG) tissues were collected from 8-week-old male C57BL/6J mice. Mice were deeply anesthetized with isoflurane and euthanized by transcardiac perfusion with ice-cold phosphate-buffered saline (PBS). Immediately following dissection, TG tissues were embedded in OCT compound and rapidly frozen on powdered dry ice, tissue blocks were then stored at −80 °C until further processing.

Serial 12-µm cryosections were collected along the dorsoventral axis using a Leica CM1950 cryostat (Leica Microsystems, Germany) and mounted onto Xenium slides (12 mm × 24 mm imageable area; 10.45 mm × 22.45 mm sample positioning area). The cryostat chamber temperature was maintained at −20 °C, with the specimen head set to −15 °C. Monted sections were stored at −80 °C until further processing.

All tissue preparation steps were performed based on the manufacturer’s protocol (CG000579 Rev F, 10x Genomics). The complete step-by-step protocol, including study-specific modifications and optimized experimental conditions, is available on protocol.io^53^.

### Xenium panel design

A customized mouse trigeminal ganglion (TG) Xenium gene panel (design ID: QBFB8W) was designed using the 10x Genomics Xenium Panel Designer (version 3.3.0). The panel was based on the predesigned Xenium Mouse Brain Gene Panel and supplemented with 100 add-on targets. These add-on targets included 97 endogenous genes selected to distinguish the major cell types and 15 previously reported neuronal subtypes of the mouse TG^18^, together with three reporter genes (eGFP, mCherry, and tdTomato). The sequences used to design probes targeting the reporter genes are provided in Table S3.

A published mouse TG snRNA-seq atlas^18^ was used as the reference dataset in the Xenium Panel Designer and to calculate differentially expressed genes for each major cell type and neuronal subtype. Candidate add-on genes were selected from (1) established marker genes reported in the previous snRNA-seq analyses of the mouse TG^18,19^, and (2) differentially expressed genes identified from the reference atlas. Candidate genes were prioritized based on cell-type specificity, transcript abundance, and compatibility with Xenium probe-design requirements. The final gene selection was further reviewed to ensure that each cell type and neuronal subtype was represented by at least three informative marker genes.

The final customized panel contained 344 genes. Evaluation using the reference snRNA-seq dataset showed that the selected genes separated the major non-neuronal populations and neuronal subtypes in UMAP space, supporting the ability of the panel to resolve the targeted TG cell populations (Figure S1). The complete panel is provided in Table S1.

### Xenium Profiling

The prepared fresh-frozen tissues underwent fixation and permeabilization, followed by overnight probe hybridization using the customized mouse TG Xenium gene panel. Probe ligation, rolling circle amplification, cell segmentation staining, and chemical quenching of background fluorescence were subsequently performed according to the manufacturer’s protocol (CG000749 Rev B, 10x Genomics).

Imaging and signal decoding were performed using the Xenium Analyzer instrument (10x Genomics). Following Xenium data acquisition, tissue sections were stained with hematoxylin and eosin (H&E) according to the manufacturer’s protocol (CG000613 Rev B, 10x Genomics) to support quality control and validation of tissue morphology and image-based segmentation.

The complete step-by-step protocol, including study-specific modifications and optimized experimental conditions, is available on protocol.io^53^.

### Cell segmentation on 2D Xenium data

The default segmentation generated by the 10x Genomics Xenium Analyzer^54^ did not reliably distinguish the large neuronal somata from the substantially smaller non-neuronal cells in mouse TG sections. To improve segmentation accuracy, we developed a two-stage strategy in which non-neuronal cells and neurons were segmented independently using the morphology-staining images included in the Xenium output bundle (Figure S3A).

To reduce background noise from weak fluorescence signals, pixels below predefined intensity thresholds were set to zero in each of the four staining channels: DAPI, <200; cell-boundary staining, <1,000; interior RNA staining, <2,000; and interior protein staining, <500. The filtered images were then processed using the Sopa workflow^55^ to independently segment small non-neuronal cells and large neurons.

For non-neuronal cell segmentation, Cellpose^56^ was applied using the interior protein image as the primary channel and DAPI as the secondary channel. Segmentation was performed with the following parameters: model_type = “cyto3”, diameter = 20, flow_threshold = 0.95, and cellprob_threshold = −2.

For neuronal segmentation, neuron-enriched regions were first identified and used to mask the staining images (Figure S3B). These neuron-enriched islands were detected from the interior RNA channel using OpenCV^57^, with a morphological-transformation kernel size of 11 and a dilation kernel size of 5. Within the masked regions, Cellpose was applied using the interior protein image as the primary channel and the interior RNA image as the secondary channel, with the following parameters: model_type = “cyto3”, diameter = 180, flow_threshold = 0.95, and cellprob_threshold = 0.

The resulting neuronal polygons were further refined by geometrically subtracting overlapping non-neuronal polygons (Figure S3C). To identify high-confidence non-neuronal segmentations, we evaluated the transcript composition of each non-neuronal polygon using 12 non-neuronal markers (*Mpz*, *Ednrb*, *Acsbg1*, *Cobll1*, *Emcn*, *Gjc3*, *Igfbp4*, *Laptm5*, *Ly6a*, *Prss35*, *Sox10*, and *Fabp7*) and three neuronal markers (*Snap25*, *Nefh*, and *Sncg*). A polygon was classified as a high-confidence non-neuronal cell when more than 10% of its assigned transcripts corresponded to the non-neuronal marker set. These high-confidence non-neuronal polygons were then subtracted from overlapping neuronal polygons to reduce the inclusion of adjacent small cells within large neuronal segmentations.

Finally, the refined neuronal and non-neuronal segmentations were combined and imported into the Xenium output bundle using the xeniumranger import-segmentation command for downstream transcript assignment and analysis.

### Cell-type annotation and reference integration

Cells with fewer than 20 detected transcripts were excluded from downstream analyses. Because of the substantial differences in cell size, transcript abundance, and molecular profiles between neurons and non-neuronal cells, the neuronal and non-neuronal compartments were analyzed separately. Gene-expression counts were normalized using NormalizeData with the default log-normalization settings in Seurat^58^.

Non-neuronal cells were clustered and initially annotated based on the expression of established marker genes. Major non-neuronal populations were identified using *Gfap* for astrocyte-like cells, *Mog* for oligodendrocyte-like cells, *Ptgds* for arachnoid fibroblasts, *Dcn* for pia fibroblasts, *Fxyd5* for dura fibroblasts, *Notch3* for pericytes, *Ptprc* for immune cells, *Gldn* for myelinating Schwann cells, *Scn7a* for non-myelinating Schwann cells, and *Fabp7* for satellite glia. To further evaluate the non-neuronal annotations, the Xenium data were integrated with a published mouse TG snRNA-seq reference dataset^18^ using reciprocal principal component analysis (RPCA) implemented in Seurat^58^. Concordant positioning of the Xenium and reference cells within the shared embedding provided additional support for the non-neuronal cell-type assignments.

Neuronal subtypes were annotated using a reference-based mapping approach with a published mouse TG snRNA-seq atlas containing 15 sensory neuronal subtypes^18^. Robust Cell Type Decomposition (RCTD)^59^ was used to map the Xenium neuronal profiles to the reference annotations, with UMI_min = 0 and CELL_MIN_INSTANCE = 18. Because the injury-associated Atf3 population was rare, cells containing more than 20 *Atf3* transcripts were manually assigned to the Atf3 neuronal subtype.

Neuronal subtype assignments were further evaluated by co-embedding the Xenium neurons with the snRNA-seq reference using a modified iSpatial workflow^60^. In the first integration stage, the Xenium and reference datasets were aligned using RPCA. To reduce the influence of extreme expression values arising from differences in transcript abundance between the two technologies, values above the 98th percentile were trimmed separately within the Xenium and snRNA-seq datasets. In the second integration stage, the datasets were scaled while regressing out abundance-related covariates, followed by Harmony^61^ integration to further correct technology-associated differences. Concordant localization of Xenium neurons and their corresponding reference populations in the shared embedding provided additional support for the neuronal subtype annotations.

### Construction of the Mouse TG 3D Molecular Common Coordinate Framework

To construct a 3D molecular common coordinate framework (CCF) for the mouse trigeminal ganglion (TG), staining images from consecutive Xenium tissue sections were aligned to establish a common spatial reference. Each Xenium slide contained two tissue sections derived from the left and right TGs, respectively. The two TGs were computationally separated and used to construct independent molecular CCFs. To register the large set of high-resolution images, we applied VALIS (version 1.2.0)^25^, an image-registration framework developed for whole-slide histological images. The Xenium fluorescence channels were blended and intensity-inverted to generate a single brightfield-like RGB image for registration. The trained non-rigid transformations were used to warp transcript pixel coordinates, cell-segmentation polygons, and cell-center coordinates from the original Xenium staining images into the aligned 3D volume.

To reconstruct neuronal cells spanning multiple Xenium tissue sections, we applied a two-step matching and merging approach to the warped cell-center coordinates obtained from image alignment. Neuronal cells in adjacent aligned sections were initially matched using a mutual nearest-neighbor algorithm, restricted to cells with the same cell-type label and within a 30-µm search radius. When matching links crossed in the two-dimensional section projection, the longer links were excluded. To correct local distortions and identify additional matches, the initial matched pairs were used as anchors for thin-plate-spline (TPS) transformation. TPS interpolation was performed using the radial basis function interpolator implemented in SciPy, with a thin-plate-spline kernel and a smoothing parameter of 0.1^62^. Newly identified matches were retained only when they were within 50 µm of an existing anchor. The resulting TPS transformations were also used to warp unpaired neuronal cells and non-neuronal cells within each tissue section. Matches across the entire TG were then used to reconstruct neuronal cells with a dynamic programming algorithm that merged cells across adjacent sections by minimizing the intercellular distance, while limiting each reconstructed cell to a maximum of three tissue sections. Transcript counts were aggregated across merged cells. The reconstructed neuronal cells, together with the TPS-warped non-neuronal cells, formed the 3D molecular CCF of the mouse TG.

### Analysis of cell-type composition along anatomical axes

Cell-type composition was quantified along the dorsoventral (DV), anteroposterior (AP), and mediolateral (ML) axes using the reconstructed 3D cell coordinates. For cell-type analyses, the full coordinate range of each ganglion was divided into equal-width bins along each anatomical axis. The DV axis was divided into 70 bins, whereas the AP and ML axes were each divided into 100 bins. Within each bin, the proportion of each major cell type was calculated as the number of cells assigned to that cell type divided by the total number of cells in the bin. Neuronal subtype distributions were analyzed separately using the neuronal compartment. For each of the DV, AP, and ML axes, the coordinate range was divided into 80 equal-width bins. Within each bin, the proportion of each neuronal subtype was calculated relative to the total number of neurons in that bin. Axis-wise profiles were generated independently for the left and right TGs to evaluate the reproducibility of spatial patterns between the two ganglia.

### Spatial neighborhood enrichment analysis

Spatial neighborhood relationships were analyzed using Squidpy^63^ and the reconstructed 3D coordinates. For analyses of the cell types, a spatial graph was constructed using sq.gr.spatial_neighbors with coord_type = “generic” and delaunay=True. Neighborhood enrichment z scores were then calculated using sq.gr.nhood_enrichment. Neighborhood enrichment among neuronal subtypes was analyzed separately using the neuronal compartment. A 3D spatial graph was constructed using Delaunay triangulation, with edges restricted to cells separated by no more than 120 µm.

To examine how neuronal neighborhood relationships varied along the anatomical axes, neighborhood enrichment was recalculated within overlapping spatial windows. The DV axis was divided into 60 windows, whereas the AP and ML axes were each divided into 100 windows, with 50% overlap between adjacent windows. Windows containing fewer than 100 neurons were excluded, and neuronal subtypes represented by fewer than five cells within a window were removed. Within each retained window, a 3D spatial graph was constructed using Delaunay triangulation with a maximum distance of 120 µm, and neighborhood enrichment z scores were calculated using 500 permutations.

### Identification of 3D cellular neighborhoods

Cellular neighborhoods were identified based on local cell-type composition in the reconstructed three-dimensional atlas. For each cell, the 100 nearest surrounding cells were identified using Euclidean distances calculated from the reconstructed 3D coordinates. The query cell itself was excluded. To determine the number of cellular neighborhoods, k-means clustering was performed across a range of cluster numbers from (k=3) to (k=20). Clustering similarity between solutions obtained with consecutive values of (k) was assessed using the adjusted Rand index (ARI). For each intermediate value of (k), the mean ARI between the two adjacent clustering comparisons was calculated, and the value associated with the highest mean stability was selected. Based on this criterion, (k=10) was used to define the final cellular neighborhoods.

### Post-Xenium Visium HD profiling

Two tissue slides from two separate Xenium slides generated in the experiments described above were selected for post-Xenium Visium HD profiling. Following completion of Xenium imaging and signal decoding, H&E staining and imaging were performed according to the Visium HD Fresh Frozen Tissue Preparation Handbook (CG000763; 10x Genomics), after removal of the quenching reagent as described in the Xenium In Situ Gene Expression Post-Xenium Analyzer H&E Staining protocol (CG000613; 10x Genomics). Following image acquisition, coverslips were removed, and the tissue sections underwent hematoxylin destaining and permeabilization according to the manufacturer’s instructions (CG000763; 10x Genomics). The sections were then subjected to overnight probe hybridization using the Visium Mouse Transcriptome Probe Set v2.0, followed by probe ligation, according to the Visium HD Spatial Gene Expression Reagent Kits User Guide (CG000685; 10x Genomics).

The Xenium slides were subsequently processed using a Visium CytAssist instrument (10x Genomics) to transfer the single-stranded ligation products onto a Visium CytAssist Spatial Gene Expression Slide containing two 6.5 × 6.5-mm capture areas. Probe extension, library construction, and sample indexing were then performed according to the manufacturer’s protocol (CG000685; 10x Genomics).

Libraries were sequenced using paired-end dual-index sequencing (Read 1: 151 cycles; i7 Index: 8 cycles; i5 Index: 8 cycles; Read 2: 151 cycles) on an Illumina NovaSeq X platform. Raw sequencing data were demultiplexed using bcl2fastq (Illumina) and processed using Space Ranger v4.0.1 with the mm10 reference genome. For each matched tissue section, transcript counts were summed across all cells for each gene, and genes shared between the Xenium and Visium HD datasets were compared after log2 transformation. Gene-level expression measured by the two platforms was positively correlated, with a mean Pearson correlation coefficient of 0.75 across the two sections (Figure S20B).

### Integration of Visium HD and Xenium Data from the Same Sections

To generate whole-transcriptome measurements of the spatial organization of the mouse TG, Visium HD profiling was performed on two tissue sections following matched Xenium experiments on the same sections. This design enabled us to use high-resolution cell-segmentation boundaries derived from the Xenium staining images to aggregate whole-transcriptome measurements from Visium HD 2-µm square bins at single-cell resolution. Images were aligned using the feature-matching algorithm implemented in the 10x Genomics Space Ranger v4.1.0. To facilitate the extraction and matching of homologous features between the CytAssist and Xenium staining images, the four Xenium fluorescence channels were assigned pseudocolors and blended into a single RGB image. The intensities of this black-background RGB image were then inverted to produce a brightfield-like image. Following image alignment, the coordinates of the Visium HD 2-µm square bins were transformed and projected onto the high-resolution Xenium staining images, and recorded in the pxl_row_in_fullres and pxl_col_in_fullres columns. Visium HD bins were then assigned to Xenium-derived cell-segmentation polygons based on these transformed pixel coordinates, and their bin-level measurements were aggregated to generate single-cell spatial whole-transcriptome profiles of the mouse TG.

### Neighborhood-associated differential expression within neuronal subtypes

To evaluate transcriptional differences among neurons of the same subtype located in different cellular neighborhoods, the left- and right-TG datasets were merged and gene-expression counts were normalized using NormalizeData with the default log-normalization settings using Seurat^58^. Because transcripts originating from adjacent cells could contribute to the apparent expression profiles of spatially segmented neurons, genes that were strong markers of other neuronal subtypes or canonical markers of surrounding non-neuronal populations were excluded before differential-expression testing. For each neuronal subtype, pairwise differential-expression analyses were performed between all combinations of the five neuronal neighborhoods. Comparisons were retained only when both neighborhoods contained more than 20 cells of the neuronal subtype being tested. Differential expression was evaluated using the Wilcoxon rank-sum test implemented in FindMarkers, with min.pct = 0.1 and logfc.threshold = 0. P values were adjusted for multiple testing using the Benjamini–Hochberg false-discovery rate procedure. Genes with an adjusted p value < 0.05 and an absolute average log2 fold change > 1 were considered differentially expressed.

## Data availability

The raw and processed datasets generated in this study have been deposited in the SPARC Portal at the following DOI: https://doi.org/10.26275/h2w2-fgau. The dataset will be released publicly upon publication.

## Code availability

The custom code supporting the analyses reported in this study can be found in mouse TG spatial atlas GitHub repository (https://github.com/RCHENLAB/mouseTG_spatial_atlas).

## ACKNOWLEDGEMENTS

We thank Soo Hwan Oh and Cristal Villalba for their assistance with the pilot MERFISH experiments and the design of the mouse TG MERFISH panel. We also thank Anna Matynia (College of Optometry, University of Houston) for guidance on the anatomical delineation of the branch-associated domains.

We also thank the members of the RE-JOIN consortium, an NIH HEAL-funded team science initiative to identify the biological underpinnings of chronic joint pain, for their suggestions and comments on this work. The RE-JOIN consortium consists of: Armen Akopian, Kyle Allen, Alejandro Almarza, Benjamin Arenkiel, Yangjin Bae, Bruna Balbino de Paula, Anita Bandrowski, Mario Danilo Boada, Jacqueline Boccanfuso, Jyl Boline, Dawen Cai, Dellina Carpio, Robert Caudle, Racel Cela, Yong Chen, Rui Chen, Brian Constantinescu, Cortez, Ibdanelo, Yenisel Cruz-Almeida, M. Franklin Dolwick, Chris Donnelly, Zelong Dou, Joshua Emrick, Malin Ernberg, Danielle Freburg-Hoffmeister, Spencer Fullam, Janak Gaire, Akash Gandhi, Benjamin Goolsby, Stacey Greene, Nele Haelterman, Michael Iadarola, Shingo Ishihara, Azeez Ishola, Sudhish Jayachandran, Zixue Jin, Frank Ko, Priya Kulkarni, Zhao Lai, Brendan Lee, Yona Levites, Carolina Leynes, Jun Li, Martin Lotz, Lindsey Macpherson, Tristan Maerz, Camilla Majano, Anne-Marie Malfait, Maryann Martone, Bella Mehta, Richard Miller, Rachel Miller, Michael Newton, Alia Obeidat, Merissa Olmer, Dana Orange, Miguel Otero, Kevin Otto, Folly Patterson, Marlena Pela, Sienna Perry, Theodore Price, Hernan Prieto, Russell Ray, Dongjun Ren, Margarete Ribeiro Dasilva, Alexus Roberts, Elizabeth Ronan, Oscar Ruiz, Shad Smith, Mairobys Socorro, Kaitlin Southern, Joshua Stover, Michael Strinden, Hannah Swahn, Evelyne Tantry, Sue Tappan, Luis Tovias Sanchez, Airam Vivanco-Estela, Joost Wagenaar, Lai Wang, Kim Worley, Joshua Wythe, and Jiansen Yan.

This study is supported by the Helping to End Addiction Long-term Initiative and the National Institute of Arthritis and Musculoskeletal and Skin diseases (UC2AR082200, UC2AR082197 to J.J.E.) and the National Institutes of Health through the National Eye

Institute (U01EY034692). The authors acknowledge support to the Gavin Herbert Eye Institute at the University of California, Irvine from an unrestricted grant from Research to Prevent Blindness and from NIH core grant P30 EY034070.

## Author contributions

T.Y. and R.C. conceptualized and designed the study. R.C. supervised the project. Y.Z. developed experimental protocols, collected and processed tissue samples, and performed the Xenium and Visium HD experiments. Y.L. supervised and participated in all experimental work. T.Y. performed the data analyses. J.L. developed the Xenium cell-segmentation and post-Xenium Visium HD cell-segmentation workflows. J.L. and Y.H. contributed to the three-dimensional reconstruction. Y.C. maintained the mouse colonies. Y.C. and L.Q. performed post-Xenium H&E staining. T.Y. and J.J. designed the customized Xenium panel. J.J. and J.C. performed pilot analyses of the Xenium and MERFISH data. J.J.E. provided the *Trpv1*-Cre; Ai140 mouse used in this study. N.A.H., C.S.D., M.A.S., J.J.E., B.L., and S.C.P. contributed to study conceptualization, methodology, data interpretation, and critical revision of the manuscript. T.Y. wrote the initial draft of the manuscript. All authors reviewed the manuscript and contributed to its critical revision.

## SUPPLEMENTS

### Supplementary movies

Movies S1–S9 show rotating 3D visualizations of the reconstructed right TG. In Movies S1–S7, cells are colored according to their annotations; in Movies S8 and S9, cells are colored according to neighborhood identity. Color schemes correspond to those shown in Figure 5.

**Movie S1. Whole-organ cellular organization of the right TG.**

Visualization of all annotated cells in the reconstructed right TG.

**Movie S2. Neurons and satellite glia in the right TG.**

Visualization of the 3D distributions of neurons and satellite glia.

**Movie S3. Vascular cells in the right TG.**

Visualization of the 3D distributions of endothelial cells and pericytes.

**Movie S4. Immune cells in the right TG.**

Visualization of the 3D distribution of immune cells.

**Movie S5. Central glial populations in the right TG.**

Visualization of the 3D distributions of oligodendrocyte-like and astrocyte-like cells.

**Movie S6. Fibroblast populations in the right TG.**

Visualization of the 3D distributions of arachnoid, dura, and pia fibroblasts.

**Movie S7. Selected neuronal subtypes in the right TG.**

Visualization of the 3D distributions of Ntrk3high+Ntrk2 Aβ RA-LTMRs, Mrgprd, Th cLTMRs, and Trpm8 thermoreceptors.

**Movie S8. Cellular neighborhoods in the right TG.**

Visualization of the 3D organization of the ten cellular neighborhoods.

**Movie S9. Neuronal neighborhoods in the right TG.**

Visualization of the 3D organization of the five neuronal neighborhoods.

## Supplement figures

**Figure S1. Evaluation of the customized Xenium panel using the mouse TG snRNA-seq reference.**

(A-B) UMAP visualization of non-neuronal cells (A) and neurons (B) from the mouse TG snRNA-seq reference, generated using only genes included in the customized Xenium panel. Cells are colored by non-neuronal cell-type or neuronal-subtype annotations.

**Figure S2. Representative Xenium imaging of mouse TG sections.**

(A) Representative Xenium image of one slide containing sections from both the left and right TGs. The four imaging channels are shown. Scale bar, 2,000 µm.

(B) Magnified view of one region on right TG with the four imaging channels shown separately. Scale bar, 200 µm.

**Figure S3. Optimized cell-segmentation strategy for mouse TG Xenium data.**

(A) Schematic of the two-step segmentation strategy in which non-neuronal cells and neurons were processed separately. Non-neuronal cells were segmented using the DAPI and interior protein channels. Neuron-enriched regions were first identified from the interior RNA signal, followed by neuronal segmentation using the interior protein and interior RNA channels. Following segmentation, known neuronal and non-neuronal marker transcripts were used to identify confident non-neuronal segmentations, which were subtracted from the initial neuronal segmentations to obtain refined neuronal boundaries.

(B) Representative example of the identification of a neuron-enriched region based on the interior RNA signal (pink).

(C) Representative example of the subtraction procedure used to remove overlapping non-neuronal segmentations from the initial neuronal segmentations. The DAPI channel is shown in blue, the interior-RNA channel in pink, neuronal segmentation boundaries as blue lines, non-neuronal segmentation boundaries as orange lines, and marker-gene transcripts as orange dots.

**Figure S4. Quality-control metrics for the 2D Xenium dataset.**

(A-C) Distributions of cell area (A), the number of detected genes per cell (B), and the number of detected transcripts per cell (C) across cells in the 2D Xenium dataset.

**Figure S5. UMAP visualization of Xenium-profiled cells and non-neuronal cell-type annotations.**

(A) UMAP visualization of all Xenium-profiled cells, colored as neuronal or non-neuronal.

(B) UMAP visualization of Xenium-profiled non-neuronal cells, colored according to their cell-type annotations.

**Figure S6. Cellular composition of the reconstructed three-dimensional mouse TG atlas.**

(A) Proportions of annotated cell types among all cells in the reconstructed 3D atlas.

(B) Proportions of annotated neuronal subtypes among neurons in the reconstructed 3D atlas.

**Figure S7. Three-dimensional distributions of annotated cell types in the reconstructed mouse TGs.**

(A-B) 3D distributions of individual annotated cell types in the reconstructed left TG (A) and right TG (B).

**Figure S8. Three-dimensional organization of selected cell populations in the reconstructed left TG.**

(A-B) 3D distribution of neurons and satellite glia (A) and fibroblast subtypes (B) in the reconstructed left TG, shown from three viewing angles. Colors not otherwise specified indicate neuronal subtypes.

**Figure S9. Cell-type composition along the anatomical axes of the reconstructed mouse TGs.**

(A-C) Stacked bar plots showing the relative composition of cell types along the dorsoventral (A), anteroposterior (B), and mediolateral (C) axes of the reconstructed left and right TGs.

**Figure S10. Neuronal subtype composition along the anatomical axes of the reconstructed left TG.**

(A) Stacked bar plots showing the relative composition of neuronal subtypes along the dorsoventral, anteroposterior, and mediolateral axes of the reconstructed left TG.

**Figure S11. Dorsoventral gradients of neuronal subtypes in the reconstructed mouse TGs.**

(A-B) Proportions of neuronal subtypes along the dorsoventral axis of the reconstructed left (A) and right (B) TGs. Lines indicate linear regression fits. R^2^ values and false-discovery-rate-adjusted p values are shown.

**Figure S12. Anteroposterior gradients of neuronal subtypes in the reconstructed mouse TGs**

(A-B) Proportions of neuronal subtypes along the anteroposterior axis of the reconstructed left TG (A) and right TG (B). Lines indicate LOESS fits.

**Figure S13. Mediolateral gradients of neuronal subtypes in the reconstructed mouse TGs**

(A-B) Proportions of neuronal subtypes along the mediolateral axis of the reconstructed left TG (A) and right TG (B). Lines indicate LOESS fits.

**Figure S14. Neighborhood relationships among cell types and neuronal subtypes in the reconstructed mouse TG**

(A)Neighborhood enrichment z scores among annotated cell types.

(B)Neighborhood enrichment z scores between non-neuronal cell types and neuronal subtypes. Positive values indicate greater spatial enrichment than expected following permutation of cell-type labels, whereas negative values indicate relative spatial depletion.

**Figure S15. Dorsoventral variation in neuronal neighborhood relationships in the reconstructed mouse TGs**

(A-B) Neighborhood enrichment z scores among neuronal subtypes along the dorsoventral axis of the reconstructed left TG (A) and right TG (B).

**Figure S16. Anteroposterior variation in neuronal neighborhood relationships in the reconstructed mouse TGs**

(A-B) Neighborhood enrichment z scores among neuronal subtypes along the anteroposterior axis of the reconstructed left TG (A) and right TG (B).

**Figure S17. Mediolateral variation in neuronal neighborhood relationships in the reconstructed mouse TGs**

(A-B) Neighborhood enrichment z scores among neuronal subtypes along the mediolateral axis of the reconstructed left TG (A) and right TG (B).

**Figure S18. Axis-dependent neighborhood relationships involving Trpm8 thermoreceptors**

(A-C) Neighborhood enrichment profiles involving Trpm8 thermoreceptors along the dorsoventral (A), anteroposterior (B), and mediolateral (C) axes. Profiles show pairwise enrichment between Trpm8 thermoreceptors and selected neuronal subtypes, illustrating axis-dependent changes in local neuronal associations.

**Figure S19. Cellular composition of three-dimensional neighborhoods in the reconstructed mouse TGs**

(A) 3D reconstruction of the left TG colored by cellular neighborhood and shown from three angles.

(B) Stacked bar plots showing the cell-type composition of the 100 nearest neighbors surrounding cells assigned to each neighborhood.

(C) Proportions of neurons assigned to each neighborhood in the reconstructed left and right TGs.

**Figure S20. Alignment and cross-platform comparison of Xenium and post-Xenium Visium HD data**

(A) Representative alignment of Xenium and post-Xenium Visium HD data from the same tissue section. Left, Xenium image showing the interior-RNA channel in pink, DAPI in blue, and cell boundaries in yellow; middle, Xenium cell segmentation; right, corresponding Visium HD cell segmentation after spatial alignment.

(B) Gene-level correlations between transcript abundance measured by Xenium and Visium HD in two matched tissue sections.

**Figure S21. Neighborhood-associated expression of *Fxyd7* and *Kcns1* in Mrgprd nociceptors.**

(A-B) Violin plots showing normalized expression of *Fxyd7* (A) and *Kcns1* (B) in Mrgprd nociceptors across neuronal neighborhoods. Expression values were derived from post-Xenium Visium HD data aligned to Xenium-derived cell segmentations and annotations.

**Figure S22. Neuronal neighborhood relationships within branch-associated domains**

Heatmap showing neighborhood enrichment z scores among neuronal subtypes within the branch-associated domains.

**Figure S23. Cell proportion and spatial detection of *Trpv1* and *eGFP* transcripts in the Trpv1-Cre;Ai140 TG**

(A-B) Proportions of annotated cell types among all cells (A) and neuronal subtypes among neurons (B) in the Trpv1-Cre;Ai140 TG dataset.

(C) Representative Xenium images of TG sections from a Trpv1-Cre;Ai140 mouse and a C57BL/6 wild-type mouse, showing detected *Trpv1* transcripts in blue and *eGFP* transcripts in green. Images highlight interstitial regions outside the neuron-enriched areas. Scale bars, 100 µm.

**Figure S24. Expression and concordance of *Trpv1* and *eGFP* across neuronal and non-neuronal cell populations**

(A) Expression of *Trpv1* across neuronal subtypes in the mouse TG snRNA-seq reference dataset.

(B) Correlation between *eGFP* and *Trpv1* transcript abundance across neuronal subtypes in the Trpv1-Cre;Ai140 TG dataset. Neuronal subtypes are colored according to their classification as strong Trpv1-positive types (green) or low-Trpv1 types (orange). Subtypes with relatively high endogenous *Trpv1* expression in the snRNA-seq reference were classified as strong Trpv1+ types, whereas the remaining subtypes were classified as low Trpv1 types.

(C) Proportions of eGFP+ and eGFP- neurons within each neuronal subtype.

(D) Distributions of *Trpv1* and *eGFP* transcript counts across annotated cell types in the Trpv1-Cre;Ai140 TG dataset.

(E) Two-by-two concordance table showing the numbers of eGFP+/Trpv1+, eGFP+/Trpv1-, eGFP-/Trpv1+, and eGFP-/Trpv1- non-neuronal cells.

## Supplement tables

Table S1. Customized Xenium gene panel used for spatial profiling of the mouse TG.

Table S2. Neighborhood-associated differentially expressed genes within individual neuronal subtypes.

Table S3. Reporter-gene sequences used for Xenium probe design.

## Supplement notes

Cross-section cell matching and merging for three-dimensional reconstruction of the mouse TG.

