## Supplementary Figures for "A three-dimensional organizational framework for sensory neuron identity and microenvironment in the mouse trigeminal ganglion"

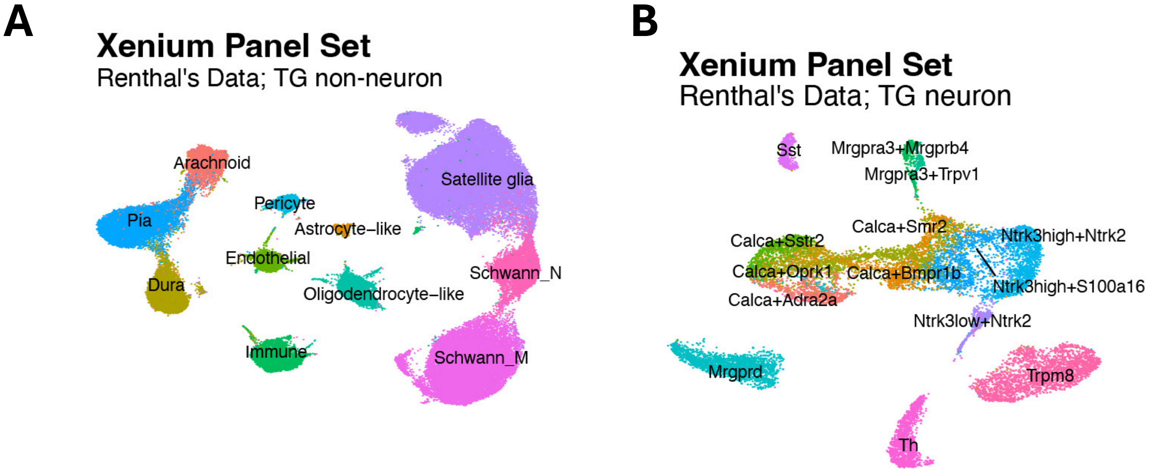

A
Xenium Panel Set
Renthal's Data; TG non-neuron
Arachnoid
Satellite glia
Pericyte
Pia
Astrocyte−like
Endothelial
Schwann_N
Dura
Oligodendrocyte−like
Immune
Schwann_M
B
Xenium Panel Set
Renthal's Data; TG neuron
Sst
Mrgpra3+Mrgprb4
Mrgpra3+Trpv1
Calca+Smr2
Ntrk3high+Ntrk2
Calca+Sstr2
Calca+Oprk1
Calca+Bmpr1b
Ntrk3high+S100a16
Calca+Adra2a
Ntrk3low+Ntrk2
Mrgprd
Trpm8
Th


**Figure S1.**

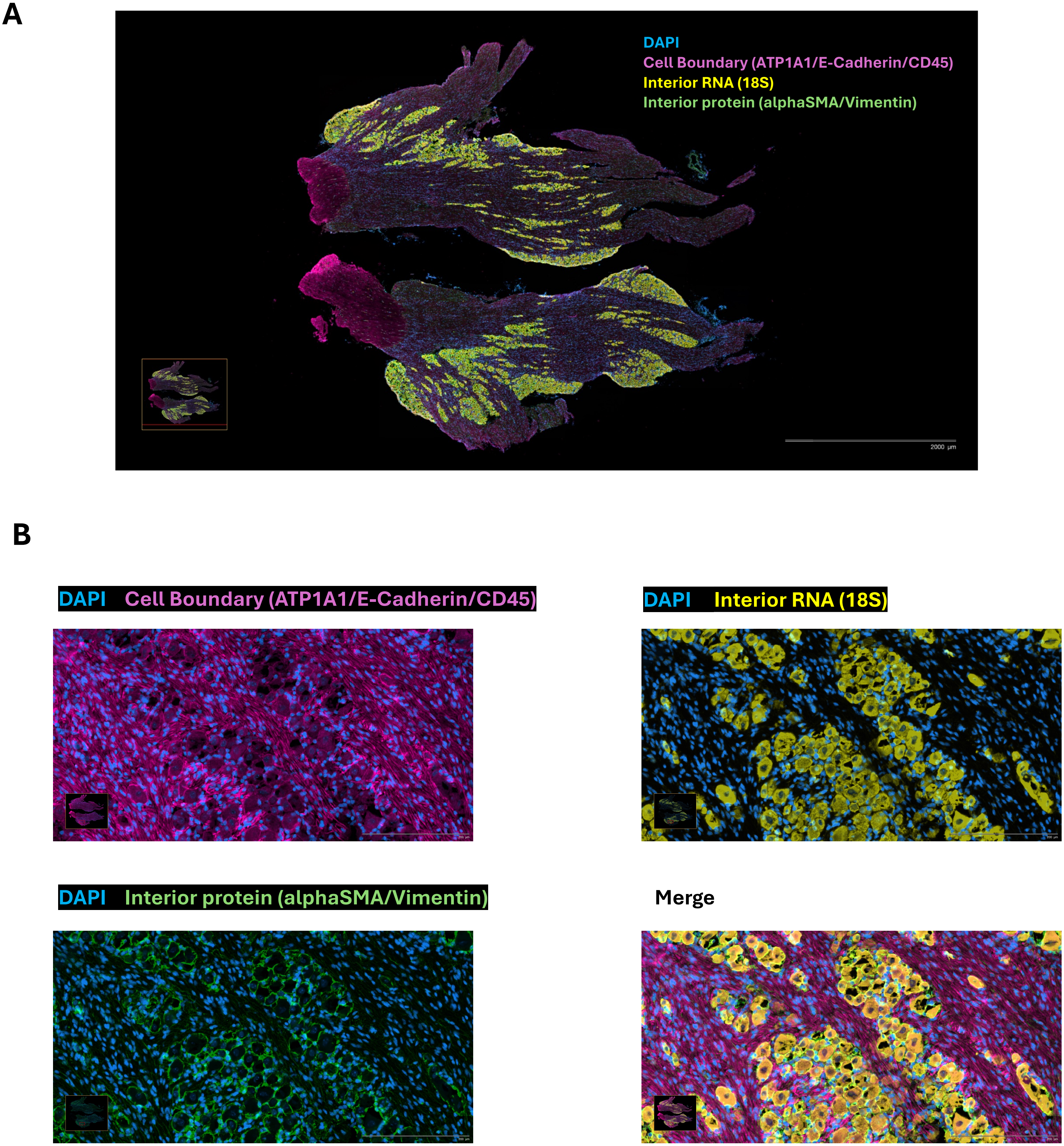

A
DAPI
Cell Boundary (ATP1A1/E-Cadherin/CD45)
Interior RNA (18S)
Interior protein (alphaSMA/Vimentin)
2000 µm
B
DAPI Cell Boundary (ATP1A1/E-Cadherin/CD45)
200 µm
DAPI Interior RNA (18S)
200 µm
DAPI Interior protein (alphaSMA/Vimentin)
200 µm
Merge
200 µm


**Figure S2**

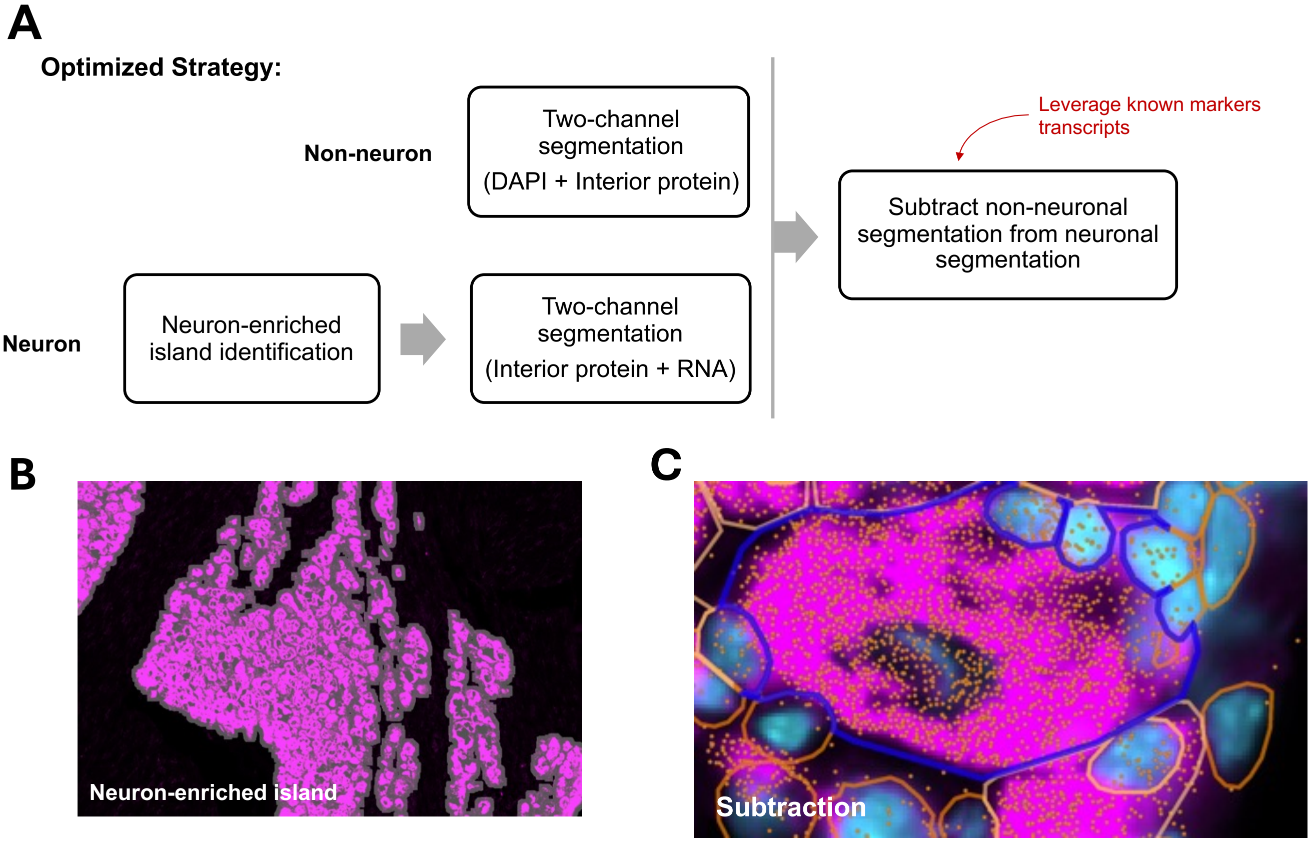

A
Optimized Strategy:
Non-neuron
Two-channel segmentation (DAPI + Interior protein)
Neuron
Neuron-enriched island identification
Two-channel segmentation (Interior protein + RNA)
Leverage known markers transcripts
Subtract non-neuronal segmentation from neuronal segmentation
B
Neuron-enriched island
C
Subtraction


**Figure S3.**

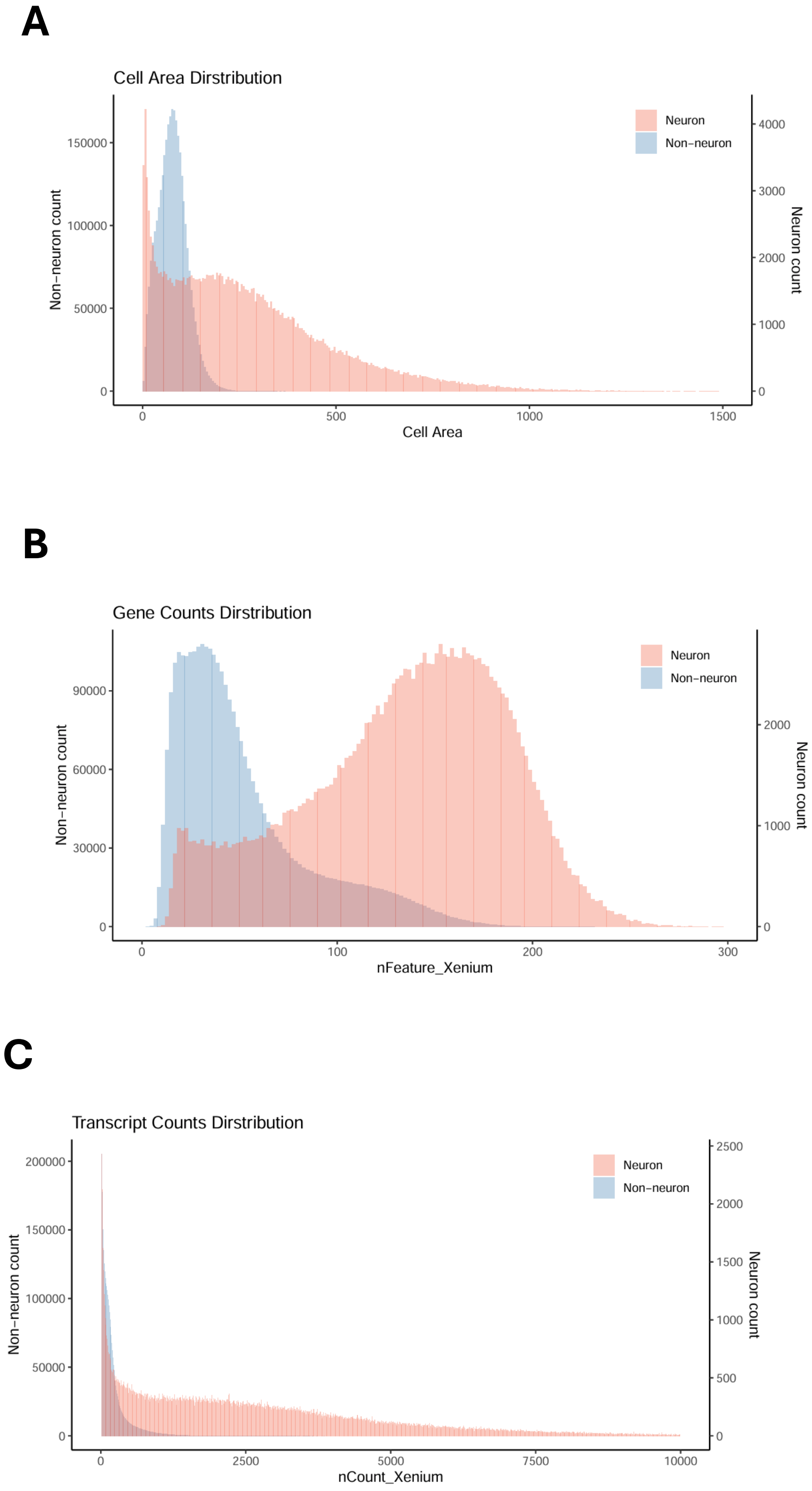

A
Cell Area Dirstribution
Neuron
Non−neuron
Non−neuron count
0
50000
100000
150000
Neuron count
0
1000
2000
3000
4000
0
500
1000
1500
Cell Area
B
Gene Counts Dirstribution
Neuron
Non−neuron
Non−neuron count
0
30000
60000
90000
Neuron count
0
1000
2000
0
100
200
300
nFeature_Xenium
C
Transcript Counts Dirstribution
Neuron
Non−neuron
Non−neuron count
0
50000
100000
150000
200000
Neuron count
0
500
1000
1500
2000
2500
0
2500
5000
7500
10000
nCount_Xenium


**Figure S4.**

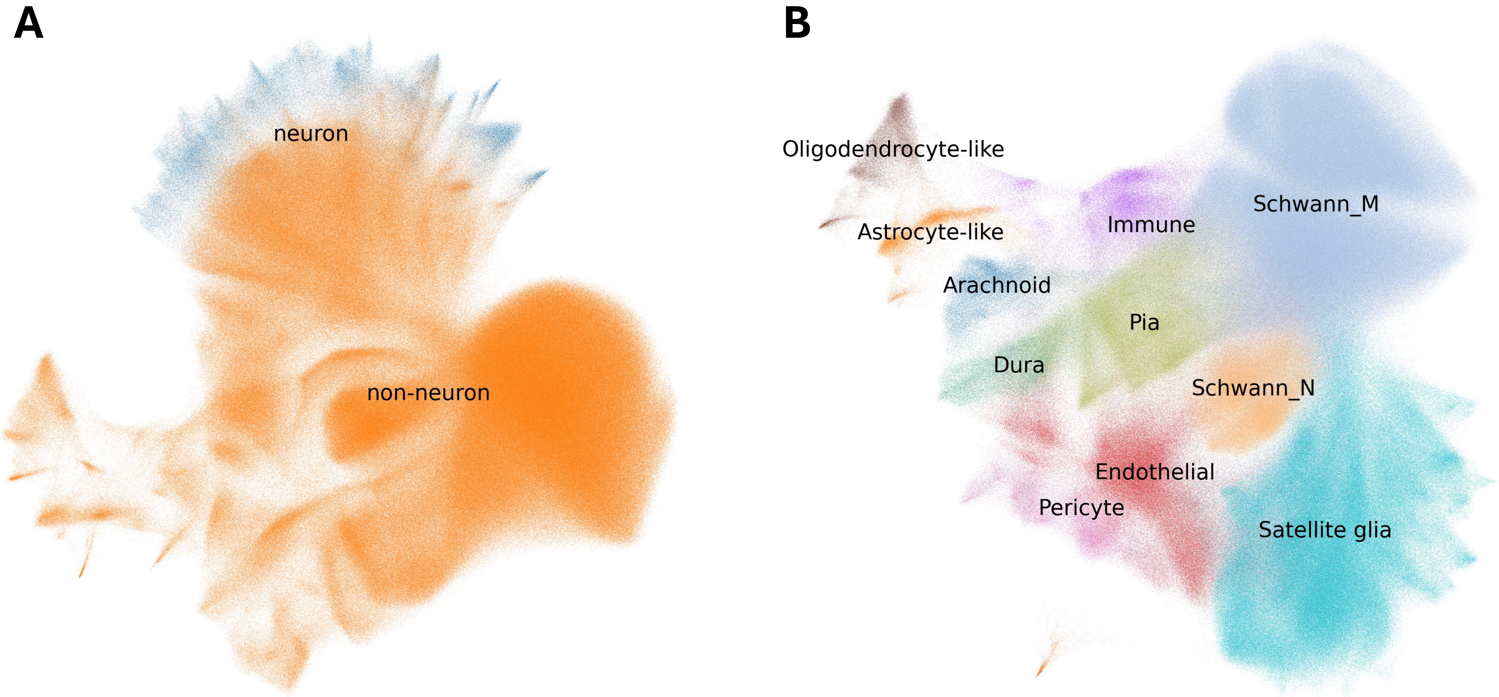

A
neuron
non-neuron
B
Oligodendrocyte-like
Astrocyte-like
Immune
Schwann_M
Arachnoid
Pia
Dura
Schwann_N
Endothelial
Pericyte
Satellite glia


**Figure S5.**

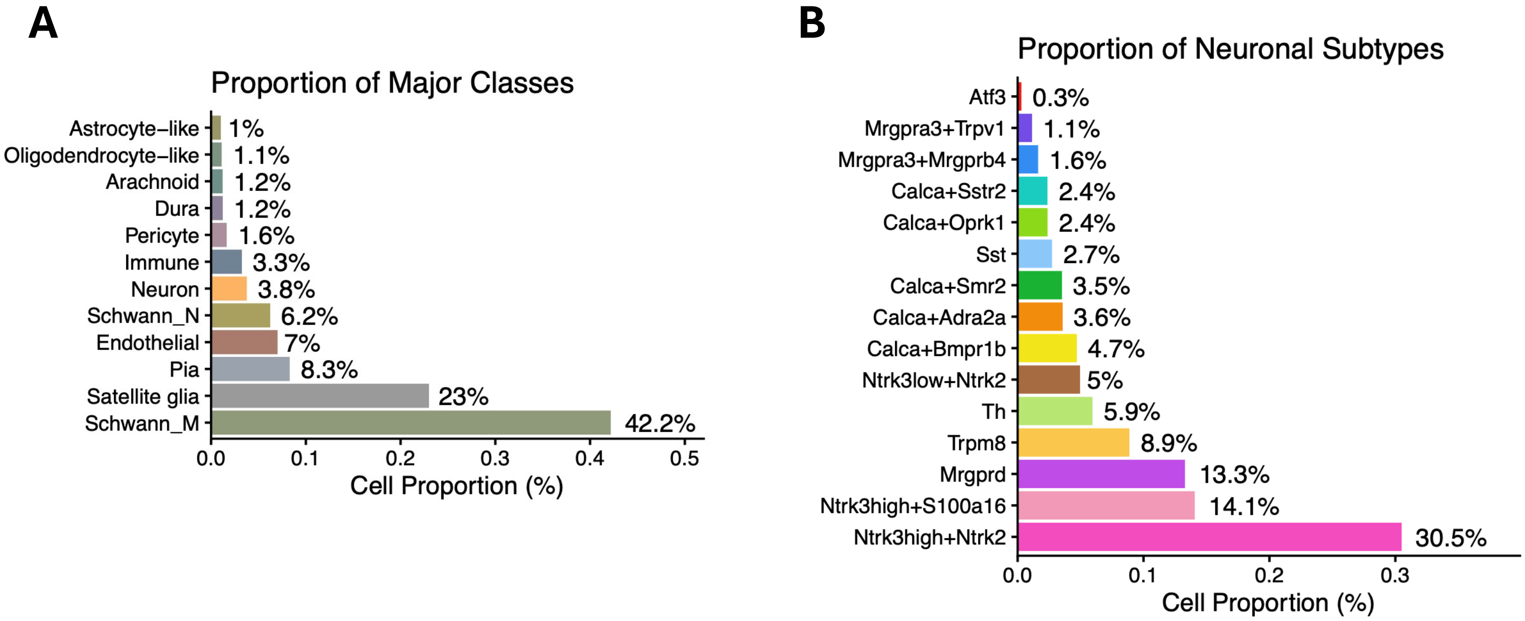

A
Proportion of Major Classes
Astrocyte–like 1%
Oligodendrocyte–like 1.1%
Arachnoid 1.2%
Dura 1.2%
Pericyte 1.6%
Immune 3.3%
Neuron 3.8%
Schwann_N 6.2%
Endothelial 7%
Pia 8.3%
Satellite glia 23%
Schwann_M 42.2%
0.0 0.1 0.2 0.3 0.4 0.5
Cell Proportion (%)
B
Proportion of Neuronal Subtypes
Atf3 0.3%
Mrgpra3+Trpv1 1.1%
Mrgpra3+Mrgprb4 1.6%
Calca+Sstr2 2.4%
Calca+Oprk1 2.4%
Sst 2.7%
Calca+Smr2 3.5%
Calca+Adra2a 3.6%
Calca+Bmpr1b 4.7%
Ntrk3low+Ntrk2 5%
Th 5.9%
Trpm8 8.9%
Mrgprd 13.3%
Ntrk3high+S100a16 14.1%
Ntrk3high+Ntrk2 30.5%
0.0 0.1 0.2 0.3
Cell Proportion (%)


**Figure S6.**

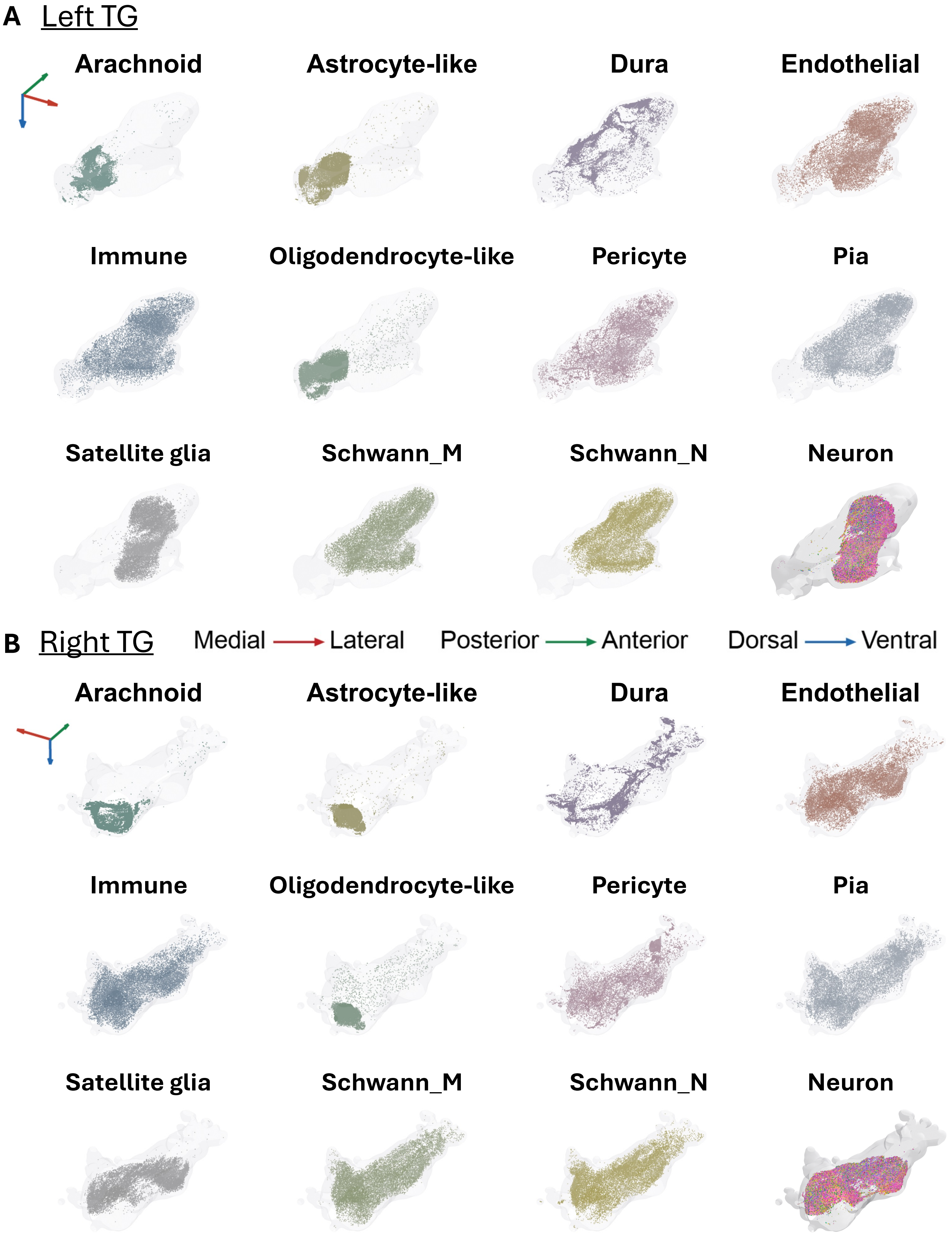

A Left TG
Arachnoid
Astrocyte-like
Dura
Endothelial
Immune
Oligodendrocyte-like
Pericyte
Pia
Satellite glia
Schwann_M
Schwann_N
Neuron
B Right TG
Medial → Lateral
Posterior → Anterior
Dorsal → Ventral
Arachnoid
Astrocyte-like
Dura
Endothelial
Immune
Oligodendrocyte-like
Pericyte
Pia
Satellite glia
Schwann_M
Schwann_N
Neuron


**Figure S7.**

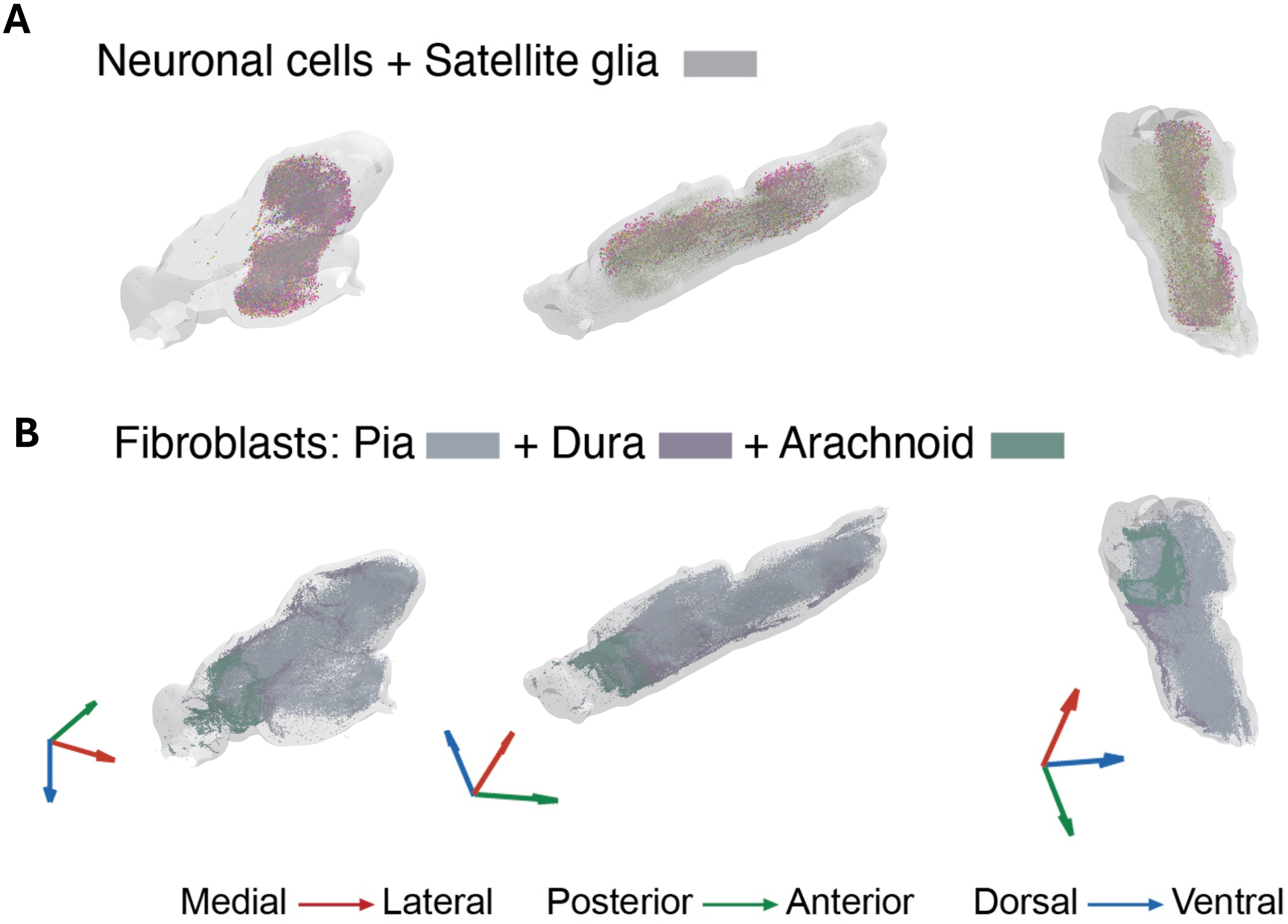

A
Neuronal cells + Satellite glia
B
Fibroblasts: Pia + Dura + Arachnoid
Medial → Lateral
Posterior → Anterior
Dorsal → Ventral


**Figure S8.**

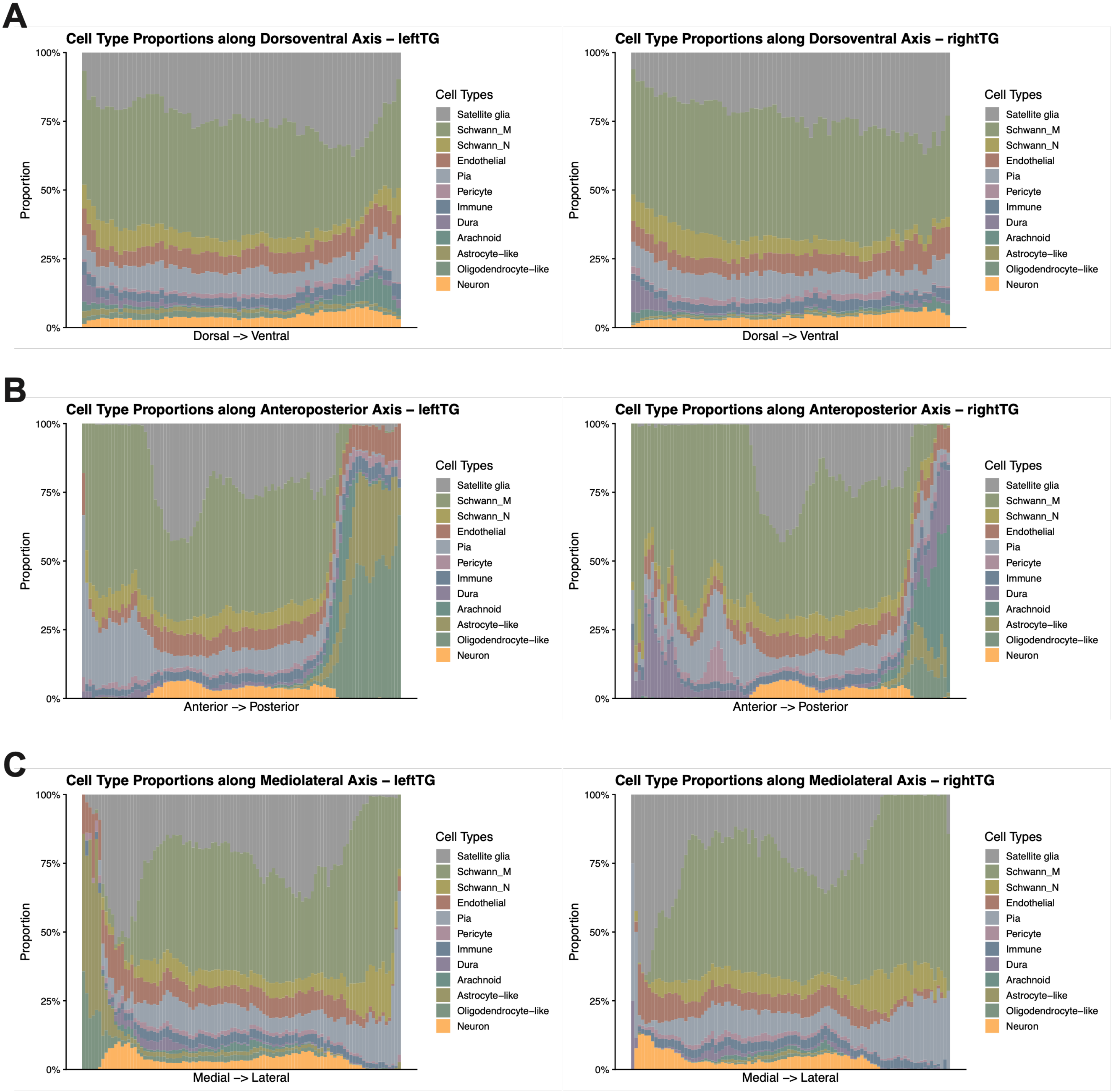

A
Cell Type Proportions along Dorsoventral Axis – leftTG
Proportion
100%
75%
50%
25%
0%
Dorsal –> Ventral
Cell Types
Satellite glia
Schwann_M
Schwann_N
Endothelial
Pia
Pericyte
Immune
Dura
Arachnoid
Astrocyte–like
Oligodendrocyte–like
Neuron
Cell Type Proportions along Dorsoventral Axis – rightTG
Proportion
100%
75%
50%
25%
0%
Dorsal –> Ventral
Cell Types
Satellite glia
Schwann_M
Schwann_N
Endothelial
Pia
Pericyte
Immune
Dura
Arachnoid
Astrocyte–like
Oligodendrocyte–like
Neuron
B
Cell Type Proportions along Anteroposterior Axis – leftTG
Proportion
100%
75%
50%
25%
0%
Anterior –> Posterior
Cell Types
Satellite glia
Schwann_M
Schwann_N
Endothelial
Pia
Pericyte
Immune
Dura
Arachnoid
Astrocyte–like
Oligodendrocyte–like
Neuron
Cell Type Proportions along Anteroposterior Axis – rightTG
Proportion
100%
75%
50%
25%
0%
Anterior –> Posterior
Cell Types
Satellite glia
Schwann_M
Schwann_N
Endothelial
Pia
Pericyte
Immune
Dura
Arachnoid
Astrocyte–like
Oligodendrocyte–like
Neuron
C
Cell Type Proportions along Mediolateral Axis – leftTG
Proportion
100%
75%
50%
25%
0%
Medial –> Lateral
Cell Types
Satellite glia
Schwann_M
Schwann_N
Endothelial
Pia
Pericyte
Immune
Dura
Arachnoid
Astrocyte–like
Oligodendrocyte–like
Neuron
Cell Type Proportions along Mediolateral Axis – rightTG
Proportion
100%
75%
50%
25%
0%
Medial –> Lateral
Cell Types
Satellite glia
Schwann_M
Schwann_N
Endothelial
Pia
Pericyte
Immune
Dura
Arachnoid
Astrocyte–like
Oligodendrocyte–like
Neuron


**Figure S9.**

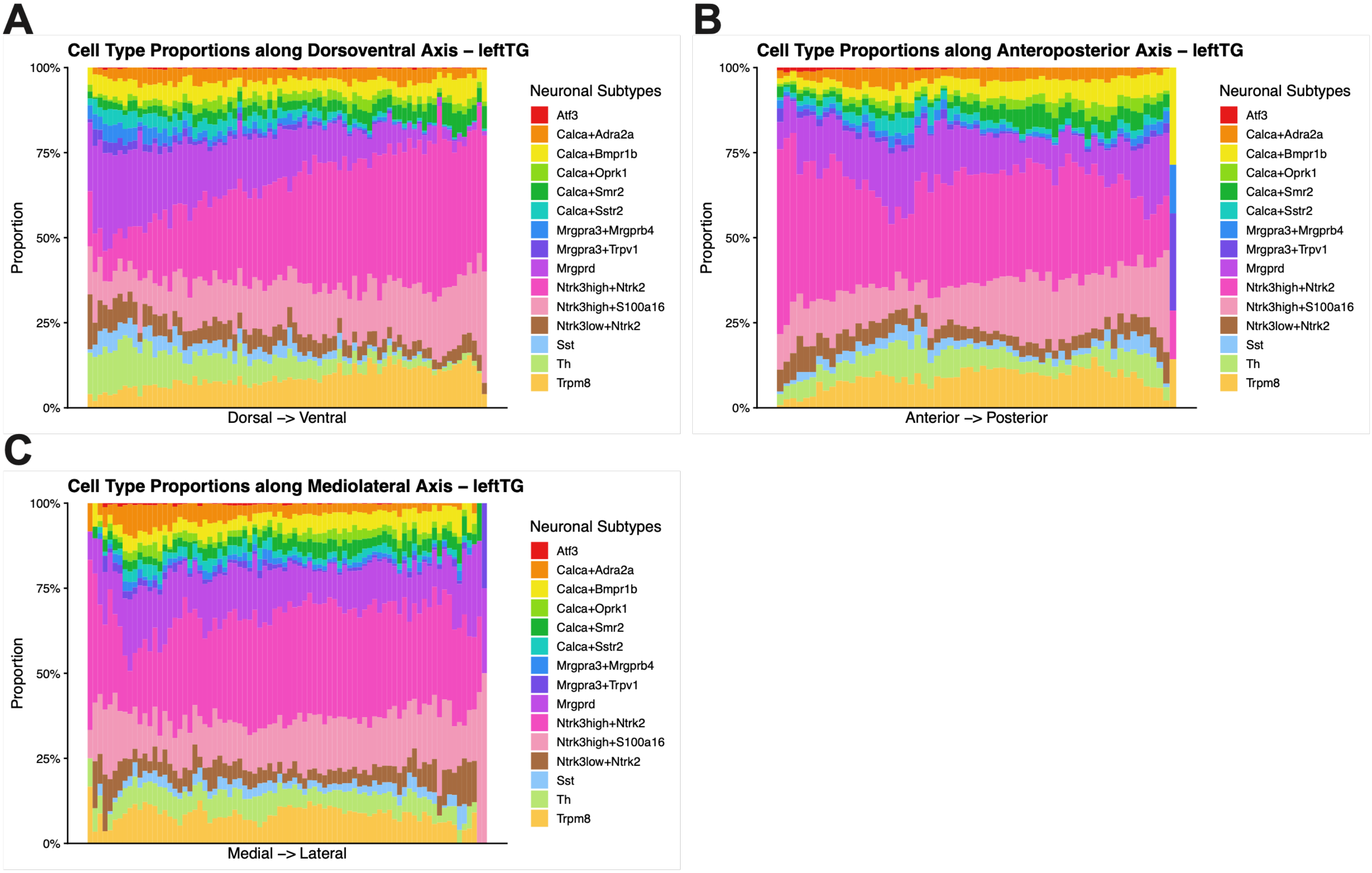

A
Cell Type Proportions along Dorsoventral Axis – leftTG
Proportion
100%
75%
50%
25%
0%
Dorsal –> Ventral
Neuronal Subtypes
Atf3
Calca+Adra2a
Calca+Bmpr1b
Calca+Oprk1
Calca+Smr2
Calca+Sstr2
Mrgpra3+Mrgprb4
Mrgpra3+Trpv1
Mrgprd
Ntrk3high+Ntrk2
Ntrk3high+S100a16
Ntrk3low+Ntrk2
Sst
Th
Trpm8
B
Cell Type Proportions along Anteroposterior Axis – leftTG
Proportion
100%
75%
50%
25%
0%
Anterior –> Posterior
Neuronal Subtypes
Atf3
Calca+Adra2a
Calca+Bmpr1b
Calca+Oprk1
Calca+Smr2
Calca+Sstr2
Mrgpra3+Mrgprb4
Mrgpra3+Trpv1
Mrgprd
Ntrk3high+Ntrk2
Ntrk3high+S100a16
Ntrk3low+Ntrk2
Sst
Th
Trpm8
C
Cell Type Proportions along Mediolateral Axis – leftTG
Proportion
100%
75%
50%
25%
0%
Medial –> Lateral
Neuronal Subtypes
Atf3
Calca+Adra2a
Calca+Bmpr1b
Calca+Oprk1
Calca+Smr2
Calca+Sstr2
Mrgpra3+Mrgprb4
Mrgpra3+Trpv1
Mrgprd
Ntrk3high+Ntrk2
Ntrk3high+S100a16
Ntrk3low+Ntrk2
Sst
Th
Trpm8


**Figure S10.**

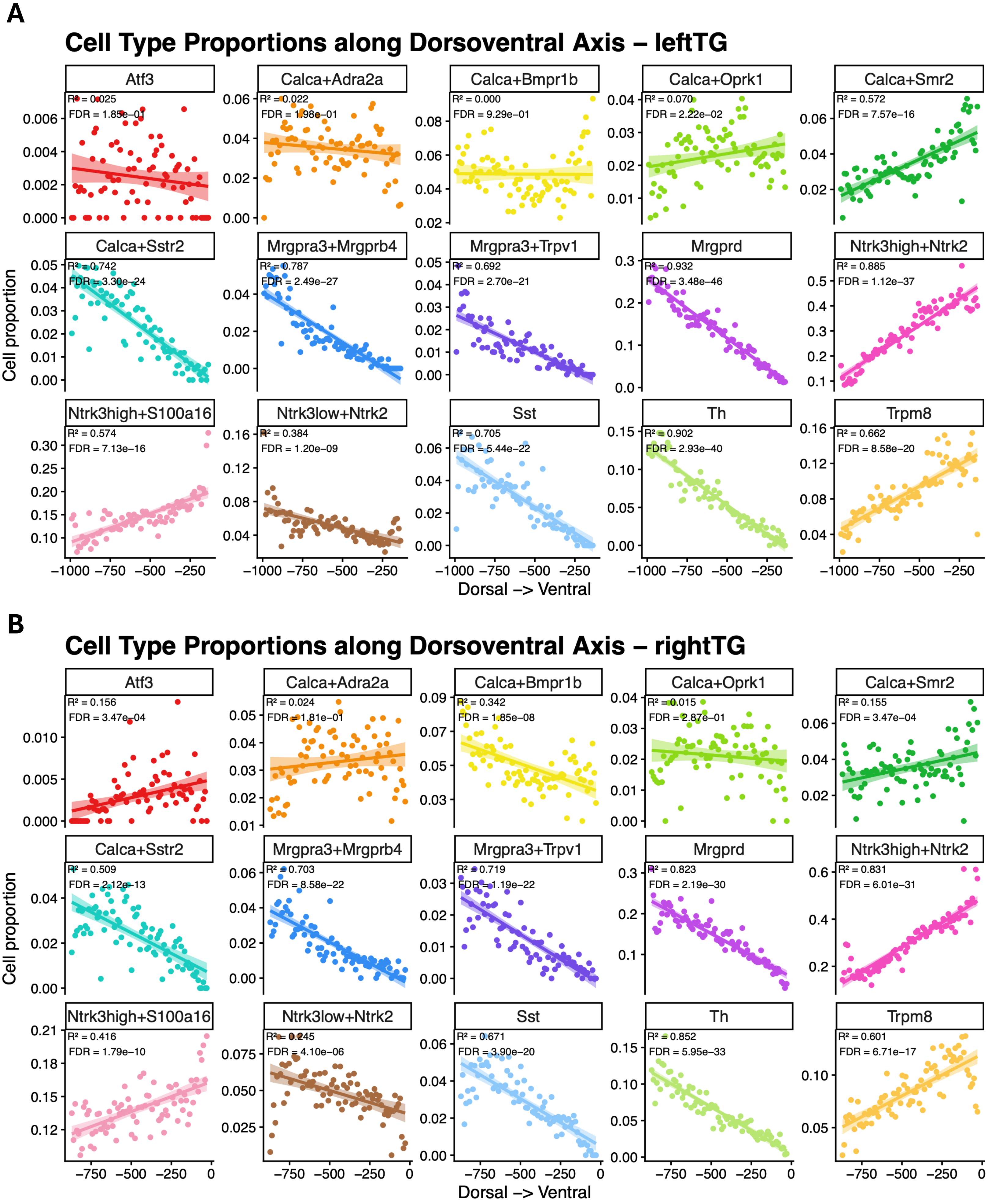

A
Cell Type Proportions along Dorsoventral Axis – leftTG
Cell proportion
Dorsal –> Ventral
Atf3
$R^2$ = 0.025
FDR = 1.85e−01
0.006
0.004
0.002
0.000
Calca+Adra2a
$R^2$ = 0.022
FDR = 1.98e−01
0.06
0.04
0.02
0.00
Calca+Bmpr1b
$R^2$ = 0.000
FDR = 9.29e−01
0.08
0.06
0.04
0.02
Calca+Oprk1
$R^2$ = 0.070
FDR = 2.22e−02
0.04
0.03
0.02
0.01
Calca+Smr2
$R^2$ = 0.572
FDR = 7.57e−16
0.06
0.04
0.02
Calca+Sstr2
$R^2$ = 0.742
FDR = 3.30e−24
0.05
0.04
0.03
0.02
0.01
0.00
Mrgpra3+Mrgprb4
$R^2$ = 0.787
FDR = 2.49e−27
0.04
0.02
0.00
Mrgpra3+Trpv1
$R^2$ = 0.692
FDR = 2.70e−21
0.05
0.04
0.03
0.02
0.01
0.00
Mrgprd
$R^2$ = 0.932
FDR = 3.48e−46
0.3
0.2
0.1
0.0
Ntrk3high+Ntrk2
$R^2$ = 0.885
FDR = 1.12e−37
0.5
0.4
0.3
0.2
0.1
Ntrk3high+S100a16
$R^2$ = 0.574
FDR = 7.13e−16
0.30
0.25
0.20
0.15
0.10
−1000 −750 −500 −250
Ntrk3low+Ntrk2
$R^2$ = 0.384
FDR = 1.20e−09
0.16
0.12
0.08
0.04
−1000 −750 −500 −250
Sst
$R^2$ = 0.705
FDR = 5.44e−22
0.06
0.04
0.02
0.00
−1000 −750 −500 −250
Th
$R^2$ = 0.902
FDR = 2.93e−40
0.15
0.10
0.05
0.00
−1000 −750 −500 −250
Trpm8
$R^2$ = 0.662
FDR = 8.58e−20
0.16
0.12
0.08
0.04
−1000 −750 −500 −250
B
Cell Type Proportions along Dorsoventral Axis – rightTG
Cell proportion
Dorsal –> Ventral
Atf3
$R^2$ = 0.156
FDR = 3.47e−04
0.010
0.005
0.000
Calca+Adra2a
$R^2$ = 0.024
FDR = 1.81e−01
0.05
0.04
0.03
0.02
0.01
Calca+Bmpr1b
$R^2$ = 0.342
FDR = 1.85e−08
0.09
0.07
0.05
0.03
Calca+Oprk1
$R^2$ = 0.015
FDR = 2.87e−01
0.04
0.03
0.02
0.01
0.00
Calca+Smr2
$R^2$ = 0.155
FDR = 3.47e−04
0.06
0.04
0.02
Calca+Sstr2
$R^2$ = 0.509
FDR = 2.12e−13
0.04
0.02
0.00
Mrgpra3+Mrgprb4
$R^2$ = 0.703
FDR = 8.58e−22
0.06
0.04
0.02
0.00
Mrgpra3+Trpv1
$R^2$ = 0.719
FDR = 1.19e−22
0.03
0.02
0.01
0.00
Mrgprd
$R^2$ = 0.823
FDR = 2.19e−30
0.3
0.2
0.1
Ntrk3high+Ntrk2
$R^2$ = 0.831
FDR = 6.01e−31
0.6
0.4
0.2
Ntrk3high+S100a16
$R^2$ = 0.416
FDR = 1.79e−10
0.21
0.18
0.15
0.12
−750 −500 −250 0
Ntrk3low+Ntrk2
$R^2$ = 0.245
FDR = 4.10e−06
0.075
0.050
0.025
−750 −500 −250 0
Sst
$R^2$ = 0.671
FDR = 3.90e−20
0.06
0.04
0.02
0.00
−750 −500 −250 0
Th
$R^2$ = 0.852
FDR = 5.95e−33
0.15
0.10
0.05
0.00
−750 −500 −250 0
Trpm8
$R^2$ = 0.601
FDR = 6.71e−17
0.10
0.05
−750 −500 −250 0


**Figure S11.**

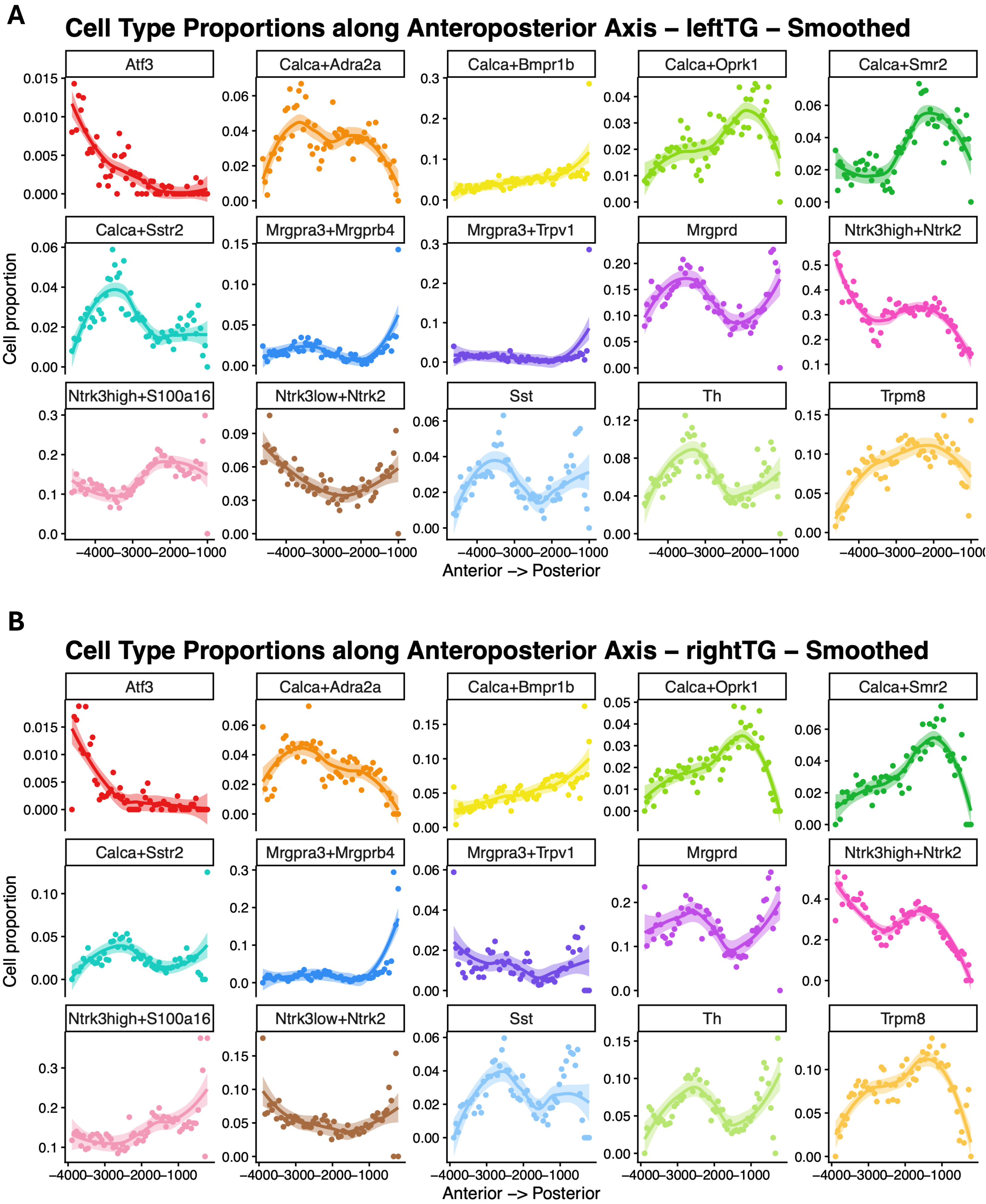

A
Cell Type Proportions along Anteroposterior Axis – leftTG – Smoothed
Cell proportion
Atf3
0.015
0.010
0.005
0.000
Calca+Adra2a
0.06
0.04
0.02
0.00
Calca+Bmpr1b
0.3
0.2
0.1
0.0
Calca+Oprk1
0.04
0.03
0.02
0.01
0.00
Calca+Smr2
0.06
0.04
0.02
0.00
Calca+Sstr2
0.06
0.04
0.02
0.00
Mrgpra3+Mrgprb4
0.15
0.10
0.05
0.00
Mrgpra3+Trpv1
0.3
0.2
0.1
0.0
Mrgprd
0.20
0.15
0.10
0.05
0.00
Ntrk3high+Ntrk2
0.5
0.4
0.3
0.2
0.1
Ntrk3high+S100a16
0.3
0.2
0.1
0.0
–4000 –3000 –2000 –1000
Ntrk3low+Ntrk2
0.09
0.06
0.03
0.00
–4000 –3000 –2000 –1000
Sst
0.06
0.04
0.02
0.00
–4000 –3000 –2000 –1000
Th
0.12
0.08
0.04
0.00
–4000 –3000 –2000 –1000
Trpm8
0.15
0.10
0.05
0.00
–4000 –3000 –2000 –100
Anterior –> Posterior
B
Cell Type Proportions along Anteroposterior Axis – rightTG – Smoothed
Cell proportion
Atf3
0.015
0.010
0.005
0.000
Calca+Adra2a
0.06
0.04
0.02
0.00
Calca+Bmpr1b
0.15
0.10
0.05
0.00
Calca+Oprk1
0.05
0.04
0.03
0.02
0.01
0.00
Calca+Smr2
0.06
0.04
0.02
0.00
Calca+Sstr2
0.10
0.05
0.00
Mrgpra3+Mrgprb4
0.3
0.2
0.1
0.0
Mrgpra3+Trpv1
0.06
0.04
0.02
0.00
Mrgprd
0.2
0.1
0.0
Ntrk3high+Ntrk2
0.4
0.2
0.0
Ntrk3high+S100a16
0.3
0.2
0.1
–4000 –3000 –2000 –1000
Ntrk3low+Ntrk2
0.15
0.10
0.05
0.00
–4000 –3000 –2000 –1000
Sst
0.06
0.04
0.02
0.00
–4000 –3000 –2000 –1000
Th
0.15
0.10
0.05
0.00
–4000 –3000 –2000 –1000
Trpm8
0.10
0.05
0.00
–4000 –3000 –2000 –1000
Anterior –> Posterior


**Figure S12.**

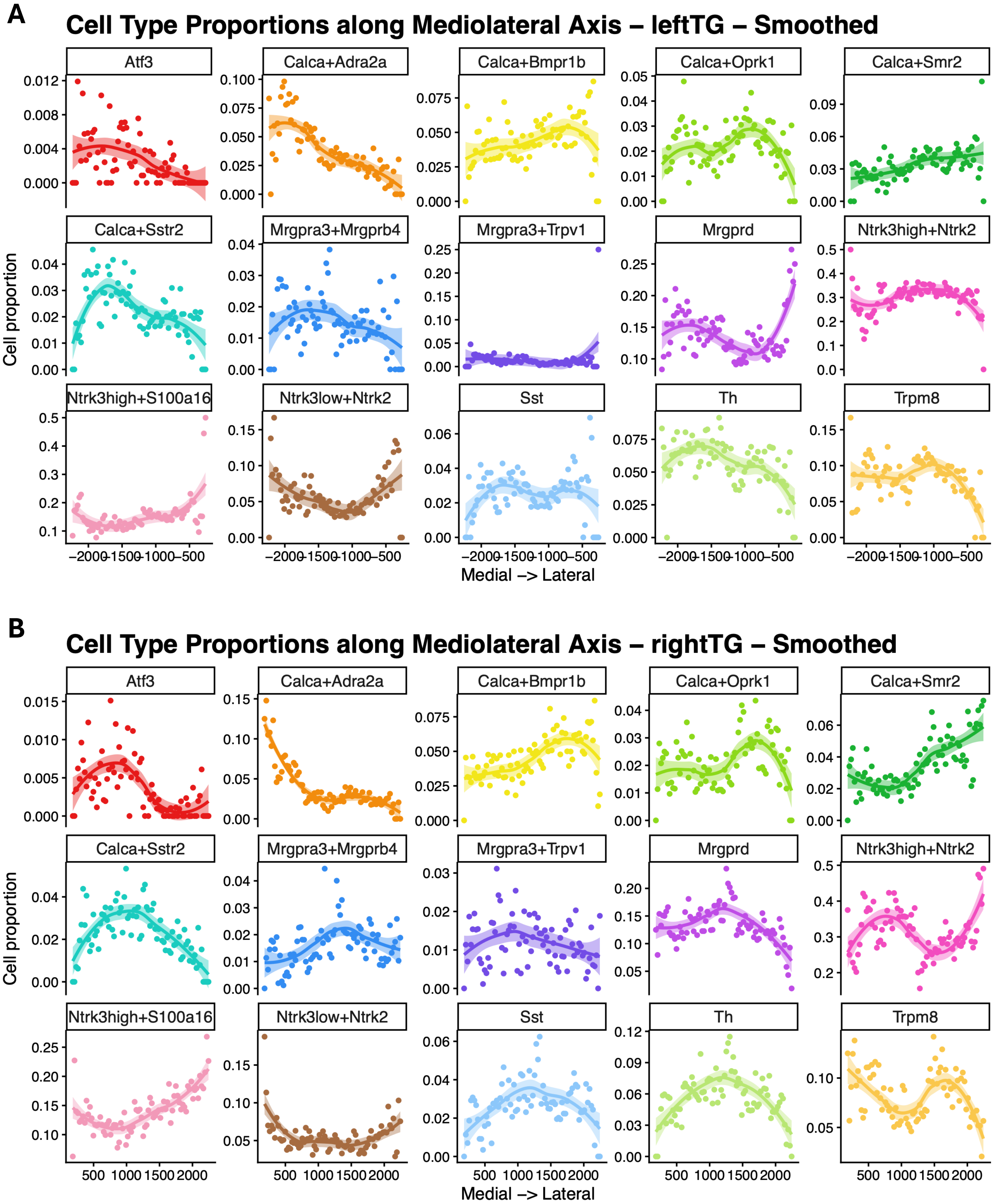

A
Cell Type Proportions along Mediolateral Axis – leftTG – Smoothed
Cell proportion
Atf3
0.012
0.008
0.004
0.000
Calca+Adra2a
0.100
0.075
0.050
0.025
0.000
Calca+Bmpr1b
0.075
0.050
0.025
0.000
Calca+Oprk1
0.05
0.04
0.03
0.02
0.01
0.00
Calca+Smr2
0.09
0.06
0.03
0.00
Calca+Sstr2
0.04
0.03
0.02
0.01
0.00
Mrgpra3+Mrgprb4
0.04
0.03
0.02
0.01
0.00
Mrgpra3+Trpv1
0.25
0.20
0.15
0.10
0.05
0.00
Mrgprd
0.25
0.20
0.15
0.10
Ntrk3high+Ntrk2
0.5
0.4
0.3
0.2
0.1
0.0
Ntrk3high+S100a16
0.5
0.4
0.3
0.2
0.1
−2000 −1500 −1000 −500
Ntrk3low+Ntrk2
0.15
0.10
0.05
0.00
−2000 −1500 −1000 −500
Sst
0.06
0.04
0.02
0.00
−2000 −1500 −1000 −500
Th
0.075
0.050
0.025
0.000
−2000 −1500 −1000 −500
Trpm8
0.15
0.10
0.05
0.00
−2000 −1500 −1000 −500
Medial −> Lateral
B
Cell Type Proportions along Mediolateral Axis – rightTG – Smoothed
Cell proportion
Atf3
0.015
0.010
0.005
0.000
Calca+Adra2a
0.15
0.10
0.05
0.00
Calca+Bmpr1b
0.075
0.050
0.025
0.000
Calca+Oprk1
0.04
0.03
0.02
0.01
0.00
Calca+Smr2
0.06
0.04
0.02
0.00
Calca+Sstr2
0.04
0.02
0.00
Mrgpra3+Mrgprb4
0.04
0.03
0.02
0.01
0.00
Mrgpra3+Trpv1
0.03
0.02
0.01
0.00
Mrgprd
0.20
0.15
0.10
0.05
Ntrk3high+Ntrk2
0.5
0.4
0.3
0.2
Ntrk3high+S100a16
0.25
0.20
0.15
0.10
500 1000 1500 2000
Ntrk3low+Ntrk2
0.15
0.10
0.05
500 1000 1500 2000
Sst
0.06
0.04
0.02
0.00
500 1000 1500 2000
Th
0.12
0.09
0.06
0.03
0.00
500 1000 1500 2000
Trpm8
0.10
0.05
500 1000 1500 2000
Medial −> Lateral


**Figure S13.**

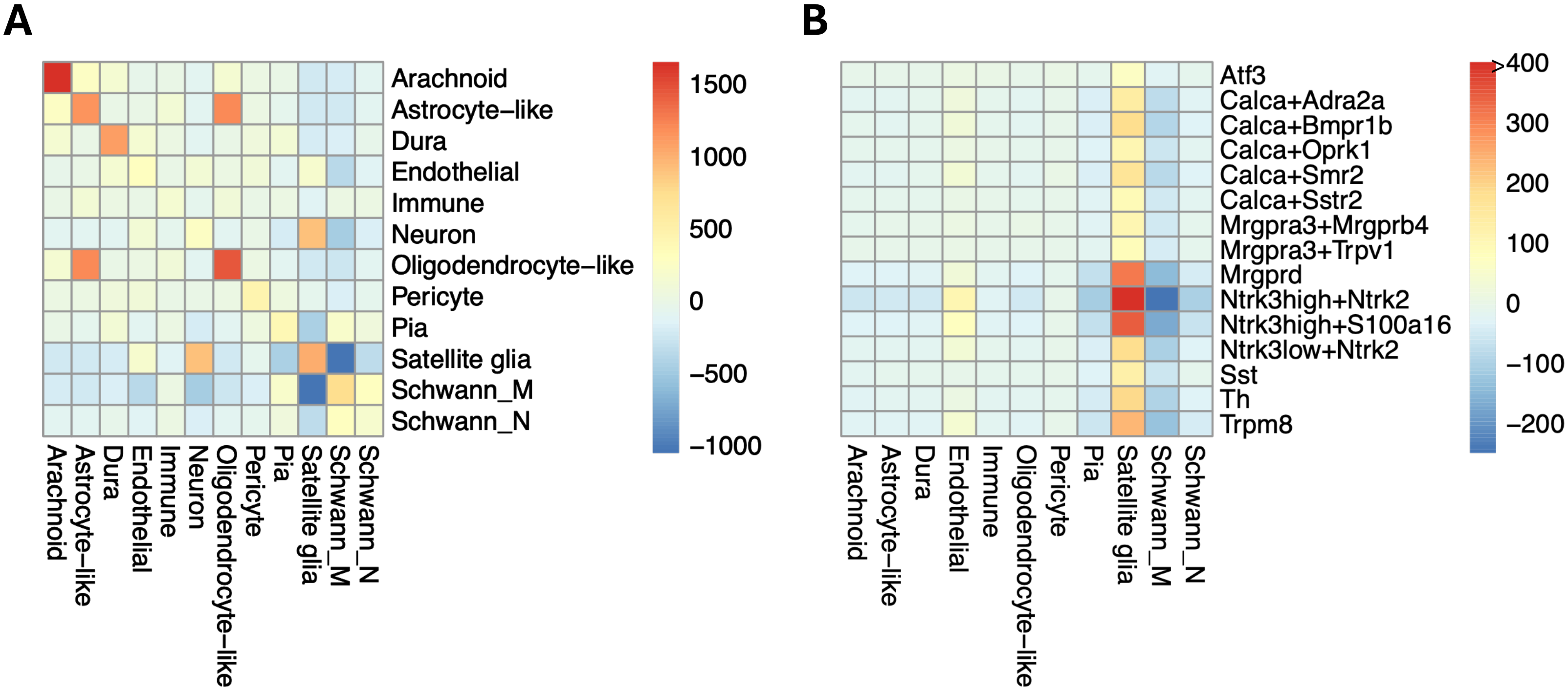

A
Arachnoid
Astrocyte−like
Dura
Endothelial
Immune
Neuron
Oligodendrocyte−like
Pericyte
Pia
Satellite glia
Schwann_M
Schwann_N
Arachnoid
Astrocyte−like
Dura
Endothelial
Immune
Neuron
Oligodendrocyte−like
Pericyte
Pia
Satellite glia
Schwann_M
Schwann_N
1500
1000
500
0
−500
−1000
B
Atf3
Calca+Adra2a
Calca+Bmpr1b
Calca+Oprk1
Calca+Smr2
Calca+Sstr2
Mrgpra3+Mrgprb4
Mrgpra3+Trpv1
Mrgprd
Ntrk3high+Ntrk2
Ntrk3high+S100a16
Ntrk3low+Ntrk2
Sst
Th
Trpm8
Arachnoid
Astrocyte−like
Dura
Endothelial
Immune
Oligodendrocyte−like
Pericyte
Pia
Satellite glia
Schwann_M
Schwann_N
>400
300
200
100
0
−100
−200


**Figure S14.**

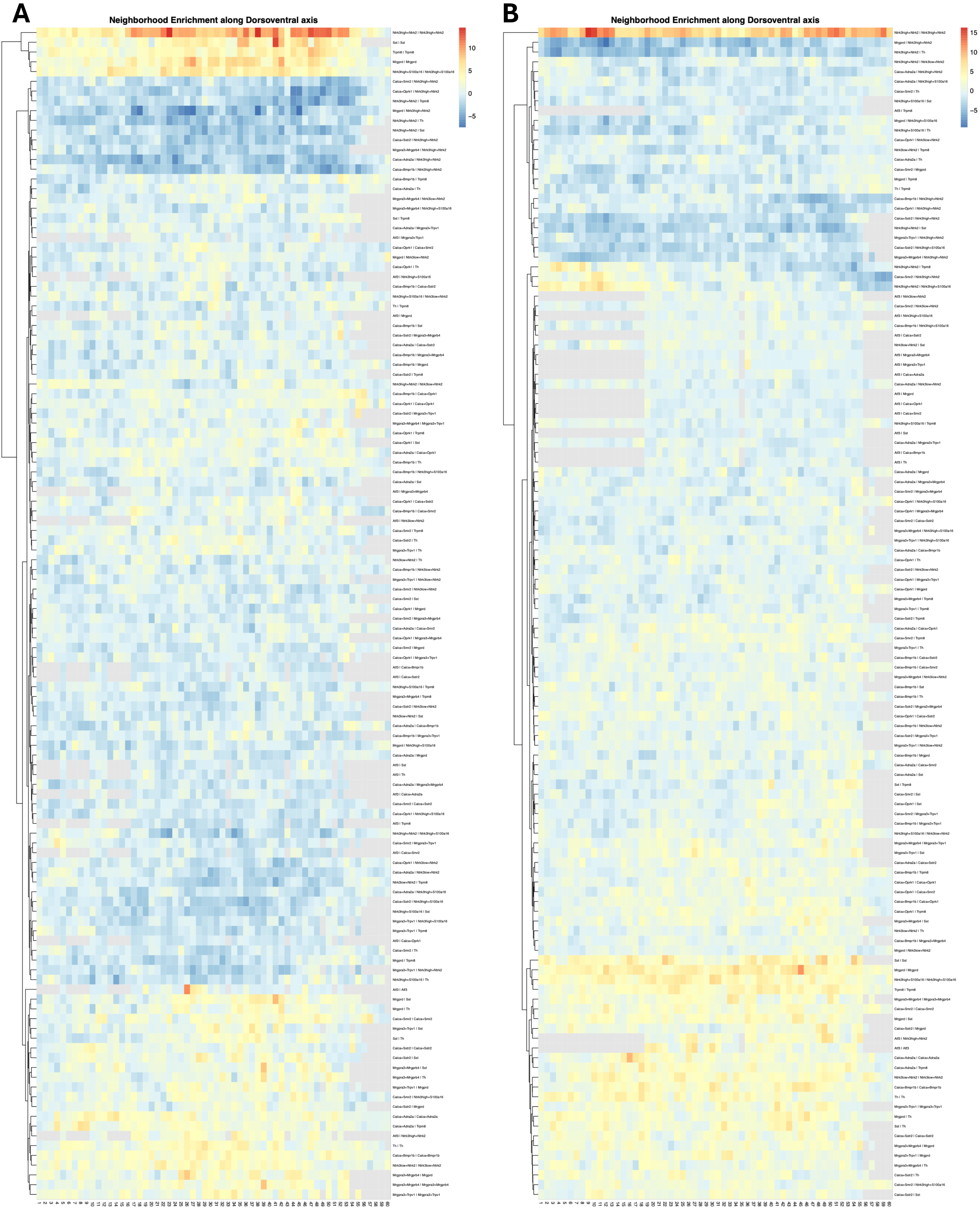


A
Neighborhood Enrichment along Dorsoventral axis
10
5
0
−5
Ntrk3high+Ntrk2 | Ntrk3high+Ntrk2
Sst | Sst
Trpm8 | Trpm8
Mrgprd | Mrgprd
Ntrk3high+S100a16 | Ntrk3high+S100a16
Calca+Smr2 | Ntrk3high+Ntrk2
Calca+Oprk1 | Ntrk3high+Ntrk2
Ntrk3high+Ntrk2 | Trpm8
Mrgprd | Ntrk3high+Ntrk2
Ntrk3high+Ntrk2 | Th
Ntrk3high+Ntrk2 | Sst
Calca+Sstr2 | Ntrk3high+Ntrk2
Mrgpra3+Mrgprb4 | Ntrk3high+Ntrk2
Calca+Adra2a | Ntrk3high+Ntrk2
Calca+Bmpr1b | Ntrk3high+Ntrk2
Calca+Bmpr1b | Trpm8
Calca+Adra2a | Th
Mrgpra3+Mrgprb4 | Ntrk3low+Ntrk2
Mrgpra3+Mrgprb4 | Ntrk3high+S100a16
Sst | Trpm8
Calca+Adra2a | Mrgpra3+Trpv1
Atf3 | Mrgpra3+Trpv1
Calca+Oprk1 | Calca+Smr2
Mrgprd | Ntrk3low+Ntrk2
Calca+Oprk1 | Th
Atf3 | Ntrk3high+S100a16
Calca+Bmpr1b | Calca+Sstr2
Ntrk3high+S100a16 | Ntrk3low+Ntrk2
Th | Trpm8
Atf3 | Mrgprd
Calca+Bmpr1b | Sst
Calca+Sstr2 | Mrgpra3+Mrgprb4
Calca+Adra2a | Calca+Sstr2
Calca+Bmpr1b | Mrgpra3+Mrgprb4
Calca+Bmpr1b | Mrgprd
Calca+Sstr2 | Trpm8
Ntrk3high+Ntrk2 | Ntrk3low+Ntrk2
Calca+Bmpr1b | Calca+Oprk1
Calca+Oprk1 | Calca+Oprk1
Calca+Sstr2 | Mrgpra3+Trpv1
Mrgpra3+Mrgprb4 | Mrgpra3+Trpv1
Calca+Oprk1 | Trpm8
Calca+Oprk1 | Sst
Calca+Adra2a | Calca+Oprk1
Calca+Bmpr1b | Th
Calca+Bmpr1b | Ntrk3high+S100a16
Calca+Adra2a | Sst
Atf3 | Mrgpra3+Mrgprb4
Calca+Oprk1 | Calca+Sstr2
Calca+Bmpr1b | Calca+Smr2
Atf3 | Ntrk3low+Ntrk2
Calca+Smr2 | Trpm8
Calca+Sstr2 | Th
Mrgpra3+Trpv1 | Th
Ntrk3low+Ntrk2 | Th
Calca+Bmpr1b | Ntrk3low+Ntrk2
Mrgpra3+Trpv1 | Ntrk3low+Ntrk2
Calca+Smr2 | Ntrk3low+Ntrk2
Calca+Smr2 | Sst
Calca+Oprk1 | Mrgprd
Calca+Smr2 | Mrgpra3+Mrgprb4
Calca+Adra2a | Calca+Smr2
Calca+Oprk1 | Mrgpra3+Mrgprb4
Calca+Smr2 | Mrgprd
Calca+Oprk1 | Mrgpra3+Trpv1
Atf3 | Calca+Bmpr1b
Atf3 | Calca+Sstr2
Ntrk3high+S100a16 | Trpm8
Mrgpra3+Mrgprb4 | Trpm8
Calca+Sstr2 | Ntrk3low+Ntrk2
Ntrk3low+Ntrk2 | Sst
Calca+Adra2a | Calca+Bmpr1b
Calca+Bmpr1b | Mrgpra3+Trpv1
Mrgprd | Ntrk3high+S100a16
Calca+Adra2a | Mrgprd
Atf3 | Sst
Atf3 | Th
Calca+Adra2a | Mrgpra3+Mrgprb4
Atf3 | Calca+Adra2a
Calca+Smr2 | Calca+Sstr2
Calca+Oprk1 | Ntrk3high+S100a16
Atf3 | Trpm8
Ntrk3high+Ntrk2 | Ntrk3high+S100a16
Calca+Smr2 | Mrgpra3+Trpv1
Atf3 | Calca+Smr2
Calca+Oprk1 | Ntrk3low+Ntrk2
Calca+Adra2a | Ntrk3low+Ntrk2
Ntrk3low+Ntrk2 | Trpm8
Calca+Adra2a | Ntrk3high+S100a16
Calca+Sstr2 | Ntrk3high+S100a16
Ntrk3high+S100a16 | Sst
Mrgpra3+Trpv1 | Ntrk3high+S100a16
Mrgpra3+Trpv1 | Trpm8
Atf3 | Calca+Oprk1
Calca+Smr2 | Th
Mrgprd | Trpm8
Mrgpra3+Trpv1 | Ntrk3high+Ntrk2
Ntrk3high+S100a16 | Th
Atf3 | Atf3
Mrgprd | Sst
Mrgprd | Th
Calca+Smr2 | Calca+Smr2
Mrgpra3+Trpv1 | Sst
Sst | Th
Calca+Sstr2 | Calca+Sstr2
Calca+Sstr2 | Sst
Mrgpra3+Mrgprb4 | Sst
Mrgpra3+Mrgprb4 | Th
Mrgpra3+Trpv1 | Mrgprd
Calca+Smr2 | Ntrk3high+S100a16
Calca+Sstr2 | Mrgprd
Calca+Adra2a | Calca+Adra2a
Calca+Adra2a | Trpm8
Atf3 | Ntrk3high+Ntrk2
Th | Th
Calca+Bmpr1b | Calca+Bmpr1b
Ntrk3low+Ntrk2 | Ntrk3low+Ntrk2
Mrgpra3+Mrgprb4 | Mrgprd
Mrgpra3+Mrgprb4 | Mrgpra3+Mrgprb4
Mrgpra3+Trpv1 | Mrgpra3+Trpv1
1 2 3 4 5 6 7 8 9 10 11 12 13 14 15 16 17 18 19 20 21 22 23 24 25 26 27 28 29 30 31 32 33 34 35 36 37 38 39 40 41 42 43 44 45 46 47 48 49 50 51 52 53 54 55 56 57 58 59 60
B
Neighborhood Enrichment along Dorsoventral axis
15
10
5
0
−5
Ntrk3high+Ntrk2 | Ntrk3high+Ntrk2
Mrgprd | Ntrk3high+Ntrk2
Ntrk3high+Ntrk2 | Th
Ntrk3high+Ntrk2 | Ntrk3low+Ntrk2
Calca+Adra2a | Ntrk3high+Ntrk2
Calca+Adra2a | Ntrk3high+S100a16
Calca+Smr2 | Th
Ntrk3high+S100a16 | Sst
Atf3 | Trpm8
Mrgprd | Ntrk3high+S100a16
Ntrk3high+S100a16 | Th
Calca+Oprk1 | Ntrk3low+Ntrk2
Ntrk3low+Ntrk2 | Trpm8
Calca+Adra2a | Th
Calca+Smr2 | Mrgprd
Mrgprd | Trpm8
Th | Trpm8
Calca+Bmpr1b | Ntrk3high+Ntrk2
Calca+Oprk1 | Ntrk3high+Ntrk2
Calca+Sstr2 | Ntrk3high+Ntrk2
Ntrk3high+Ntrk2 | Sst
Mrgpra3+Trpv1 | Ntrk3high+Ntrk2
Calca+Sstr2 | Ntrk3high+S100a16
Mrgpra3+Mrgprb4 | Ntrk3high+Ntrk2
Ntrk3high+Ntrk2 | Trpm8
Calca+Smr2 | Ntrk3high+Ntrk2
Ntrk3high+Ntrk2 | Ntrk3high+S100a16
Atf3 | Ntrk3low+Ntrk2
Calca+Smr2 | Ntrk3low+Ntrk2
Atf3 | Ntrk3high+S100a16
Calca+Bmpr1b | Ntrk3high+S100a16
Atf3 | Calca+Sstr2
Ntrk3low+Ntrk2 | Sst
Atf3 | Mrgpra3+Mrgprb4
Atf3 | Mrgpra3+Trpv1
Atf3 | Calca+Adra2a
Calca+Adra2a | Ntrk3low+Ntrk2
Atf3 | Mrgprd
Atf3 | Calca+Oprk1
Atf3 | Calca+Smr2
Ntrk3high+S100a16 | Trpm8
Atf3 | Sst
Calca+Adra2a | Mrgpra3+Trpv1
Atf3 | Calca+Bmpr1b
Atf3 | Th
Calca+Adra2a | Mrgprd
Calca+Adra2a | Mrgpra3+Mrgprb4
Calca+Smr2 | Mrgpra3+Mrgprb4
Calca+Oprk1 | Ntrk3high+S100a16
Calca+Oprk1 | Mrgpra3+Mrgprb4
Calca+Smr2 | Calca+Sstr2
Mrgpra3+Mrgprb4 | Ntrk3high+S100a16
Mrgpra3+Trpv1 | Ntrk3high+S100a16
Calca+Adra2a | Calca+Bmpr1b
Calca+Oprk1 | Th
Calca+Sstr2 | Ntrk3low+Ntrk2
Calca+Oprk1 | Mrgpra3+Trpv1
Calca+Oprk1 | Mrgprd
Mrgpra3+Mrgprb4 | Trpm8
Mrgpra3+Trpv1 | Trpm8
Calca+Sstr2 | Trpm8
Calca+Adra2a | Calca+Oprk1
Calca+Smr2 | Trpm8
Mrgpra3+Trpv1 | Th
Calca+Bmpr1b | Calca+Sstr2
Calca+Bmpr1b | Calca+Smr2
Mrgpra3+Mrgprb4 | Ntrk3low+Ntrk2
Calca+Bmpr1b | Sst
Calca+Bmpr1b | Th
Calca+Sstr2 | Mrgpra3+Mrgprb4
Calca+Oprk1 | Calca+Sstr2
Calca+Bmpr1b | Ntrk3low+Ntrk2
Calca+Sstr2 | Mrgpra3+Trpv1
Mrgpra3+Trpv1 | Ntrk3low+Ntrk2
Calca+Bmpr1b | Mrgprd
Calca+Adra2a | Calca+Smr2
Calca+Adra2a | Sst
Sst | Trpm8
Calca+Smr2 | Sst
Calca+Oprk1 | Sst
Calca+Smr2 | Mrgpra3+Trpv1
Calca+Bmpr1b | Mrgpra3+Trpv1
Ntrk3high+S100a16 | Ntrk3low+Ntrk2
Mrgpra3+Mrgprb4 | Mrgpra3+Trpv1
Mrgpra3+Trpv1 | Sst
Calca+Adra2a | Calca+Sstr2
Calca+Bmpr1b | Trpm8
Calca+Oprk1 | Calca+Oprk1
Calca+Oprk1 | Calca+Smr2
Calca+Bmpr1b | Calca+Oprk1
Calca+Oprk1 | Trpm8
Mrgpra3+Mrgprb4 | Sst
Ntrk3low+Ntrk2 | Th
Calca+Bmpr1b | Mrgpra3+Mrgprb4
Mrgprd | Ntrk3low+Ntrk2
Sst | Sst
Mrgprd | Mrgprd
Ntrk3high+S100a16 | Ntrk3high+S100a16
Trpm8 | Trpm8
Mrgpra3+Mrgprb4 | Mrgpra3+Mrgprb4
Calca+Smr2 | Calca+Smr2
Mrgprd | Sst
Calca+Sstr2 | Mrgprd
Atf3 | Ntrk3high+Ntrk2
Atf3 | Atf3
Calca+Adra2a | Calca+Adra2a
Calca+Adra2a | Trpm8
Ntrk3low+Ntrk2 | Ntrk3low+Ntrk2
Calca+Bmpr1b | Calca+Bmpr1b
Th | Th
Mrgpra3+Trpv1 | Mrgpra3+Trpv1
Mrgprd | Th
Sst | Th
Calca+Sstr2 | Calca+Sstr2
Mrgpra3+Mrgprb4 | Mrgprd
Mrgpra3+Trpv1 | Mrgprd
Mrgpra3+Mrgprb4 | Th
Calca+Sstr2 | Th
Calca+Smr2 | Ntrk3high+S100a16
Calca+Sstr2 | Sst
1 2 3 4 5 6 7 8 9 10 11 12 13 14 15 16 17 18 19 20 21 22 23 24 25 26 27 28 29 30 31 32 33 34 35 36 37 38 39 40 41 42 43 44 45 46 47 48 49 50 51 52 53 54 55 56 57 58 59 60


**Figure S15.**

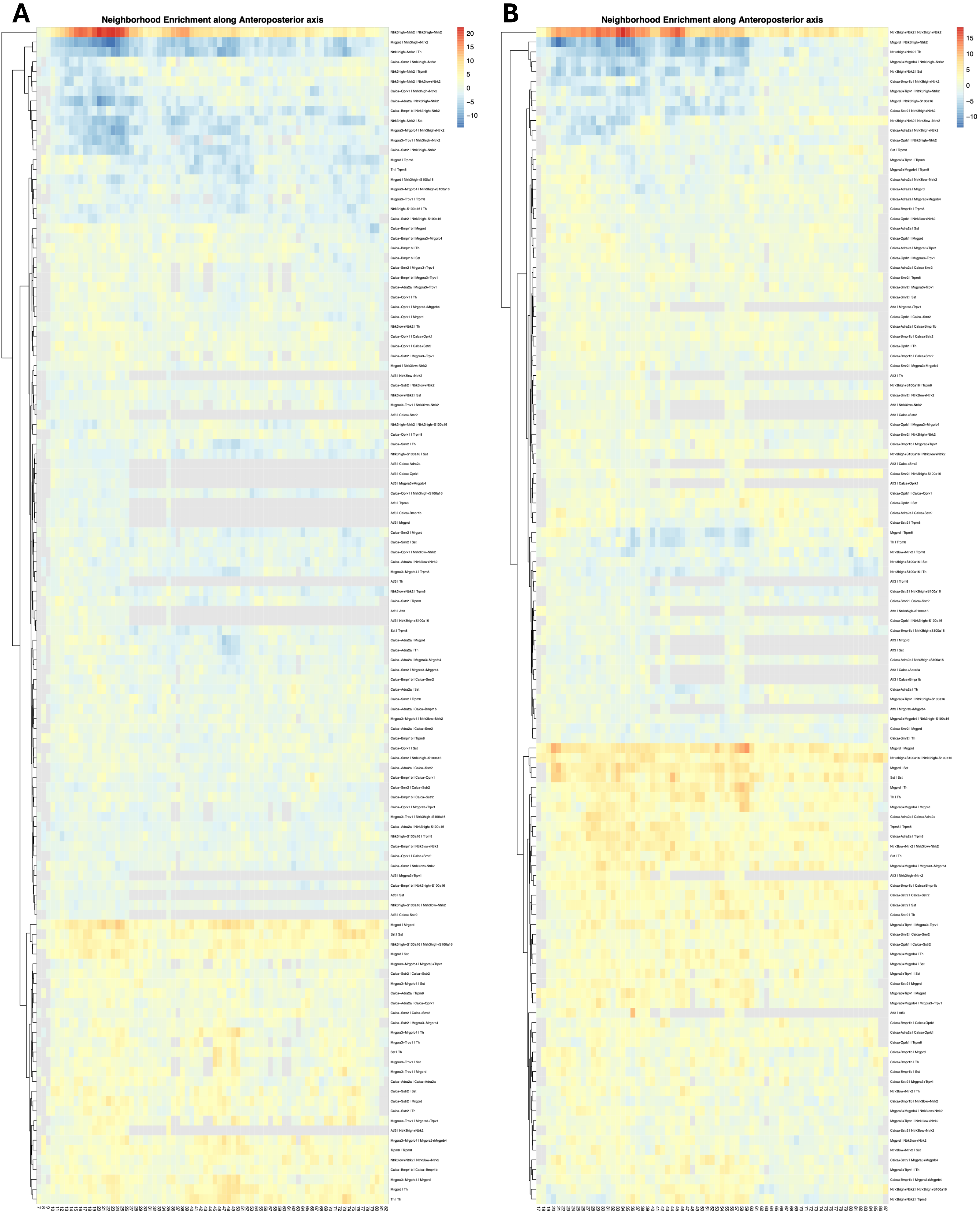


A
Neighborhood Enrichment along Anteroposterior axis
20
15
10
5
0
−5
−10
Ntrk3high+Ntrk2 | Ntrk3high+Ntrk2
Mrgprd | Ntrk3high+Ntrk2
Ntrk3high+Ntrk2 | Th
Calca+Smr2 | Ntrk3high+Ntrk2
Ntrk3high+Ntrk2 | Trpm8
Ntrk3high+Ntrk2 | Ntrk3low+Ntrk2
Calca+Oprk1 | Ntrk3high+Ntrk2
Calca+Adra2a | Ntrk3high+Ntrk2
Calca+Bmpr1b | Ntrk3high+Ntrk2
Ntrk3high+Ntrk2 | Sst
Mrgpra3+Mrgprb4 | Ntrk3high+Ntrk2
Mrgpra3+Trpv1 | Ntrk3high+Ntrk2
Calca+Sstr2 | Ntrk3high+Ntrk2
Mrgprd | Trpm8
Th | Trpm8
Mrgprd | Ntrk3high+S100a16
Mrgpra3+Mrgprb4 | Ntrk3high+S100a16
Mrgpra3+Trpv1 | Trpm8
Ntrk3high+S100a16 | Th
Calca+Sstr2 | Ntrk3high+S100a16
Calca+Bmpr1b | Mrgprd
Calca+Bmpr1b | Mrgpra3+Mrgprb4
Calca+Bmpr1b | Th
Calca+Bmpr1b | Sst
Calca+Smr2 | Mrgpra3+Trpv1
Calca+Bmpr1b | Mrgpra3+Trpv1
Calca+Adra2a | Mrgpra3+Trpv1
Calca+Oprk1 | Th
Calca+Oprk1 | Mrgpra3+Mrgprb4
Calca+Oprk1 | Mrgprd
Ntrk3low+Ntrk2 | Th
Calca+Oprk1 | Calca+Oprk1
Calca+Oprk1 | Calca+Sstr2
Calca+Sstr2 | Mrgpra3+Trpv1
Mrgprd | Ntrk3low+Ntrk2
Atf3 | Ntrk3low+Ntrk2
Calca+Sstr2 | Ntrk3low+Ntrk2
Ntrk3low+Ntrk2 | Sst
Mrgpra3+Trpv1 | Ntrk3low+Ntrk2
Atf3 | Calca+Smr2
Ntrk3high+Ntrk2 | Ntrk3high+S100a16
Calca+Oprk1 | Trpm8
Calca+Smr2 | Th
Ntrk3high+S100a16 | Sst
Atf3 | Calca+Adra2a
Atf3 | Calca+Oprk1
Atf3 | Mrgpra3+Mrgprb4
Calca+Oprk1 | Ntrk3high+S100a16
Atf3 | Trpm8
Atf3 | Calca+Bmpr1b
Atf3 | Mrgprd
Calca+Smr2 | Mrgprd
Calca+Smr2 | Sst
Calca+Oprk1 | Ntrk3low+Ntrk2
Calca+Adra2a | Ntrk3low+Ntrk2
Mrgpra3+Mrgprb4 | Trpm8
Atf3 | Th
Ntrk3low+Ntrk2 | Trpm8
Calca+Sstr2 | Trpm8
Atf3 | Atf3
Atf3 | Ntrk3high+S100a16
Sst | Trpm8
Calca+Adra2a | Mrgprd
Calca+Adra2a | Th
Calca+Adra2a | Mrgpra3+Mrgprb4
Calca+Smr2 | Mrgpra3+Mrgprb4
Calca+Bmpr1b | Calca+Smr2
Calca+Adra2a | Sst
Calca+Smr2 | Trpm8
Calca+Adra2a | Calca+Bmpr1b
Mrgpra3+Mrgprb4 | Ntrk3low+Ntrk2
Calca+Adra2a | Calca+Smr2
Calca+Bmpr1b | Trpm8
Calca+Oprk1 | Sst
Calca+Smr2 | Ntrk3high+S100a16
Calca+Adra2a | Calca+Sstr2
Calca+Bmpr1b | Calca+Oprk1
Calca+Smr2 | Calca+Sstr2
Calca+Bmpr1b | Calca+Sstr2
Calca+Oprk1 | Mrgpra3+Trpv1
Mrgpra3+Trpv1 | Ntrk3high+S100a16
Calca+Adra2a | Ntrk3high+S100a16
Ntrk3high+S100a16 | Trpm8
Calca+Bmpr1b | Ntrk3low+Ntrk2
Calca+Oprk1 | Calca+Smr2
Calca+Smr2 | Ntrk3low+Ntrk2
Atf3 | Mrgpra3+Trpv1
Calca+Bmpr1b | Ntrk3high+S100a16
Atf3 | Sst
Ntrk3high+S100a16 | Ntrk3low+Ntrk2
Atf3 | Calca+Sstr2
Mrgprd | Mrgprd
Sst | Sst
Ntrk3high+S100a16 | Ntrk3high+S100a16
Mrgprd | Sst
Mrgpra3+Mrgprb4 | Mrgpra3+Trpv1
Calca+Sstr2 | Calca+Sstr2
Mrgpra3+Mrgprb4 | Sst
Calca+Adra2a | Trpm8
Calca+Adra2a | Calca+Oprk1
Calca+Smr2 | Calca+Smr2
Calca+Sstr2 | Mrgpra3+Mrgprb4
Mrgpra3+Mrgprb4 | Th
Mrgpra3+Trpv1 | Th
Sst | Th
Mrgpra3+Trpv1 | Sst
Mrgpra3+Trpv1 | Mrgprd
Calca+Adra2a | Calca+Adra2a
Calca+Sstr2 | Sst
Calca+Sstr2 | Mrgprd
Calca+Sstr2 | Th
Mrgpra3+Trpv1 | Mrgpra3+Trpv1
Atf3 | Ntrk3high+Ntrk2
Mrgpra3+Mrgprb4 | Mrgpra3+Mrgprb4
Trpm8 | Trpm8
Ntrk3low+Ntrk2 | Ntrk3low+Ntrk2
Calca+Bmpr1b | Calca+Bmpr1b
Mrgpra3+Mrgprb4 | Mrgprd
Mrgprd | Th
Th | Th
7 8 9 10 11 12 13 14 15 16 17 18 19 20 21 22 23 24 25 26 27 28 29 30 31 32 33 34 35 36 37 38 39 40 41 42 43 44 45 46 47 48 49 50 51 52 53 54 55 56 57 58 59 60 61 62 63 64 65 66 67 68 69 70 71 72 73 74 75 76 77 78 79 80 81 82
B
Neighborhood Enrichment along Anteroposterior axis
15
10
5
0
−5
−10
Ntrk3high+Ntrk2 | Ntrk3high+Ntrk2
Mrgprd | Ntrk3high+Ntrk2
Ntrk3high+Ntrk2 | Th
Mrgpra3+Mrgprb4 | Ntrk3high+Ntrk2
Ntrk3high+Ntrk2 | Sst
Calca+Bmpr1b | Ntrk3high+Ntrk2
Mrgpra3+Trpv1 | Ntrk3high+Ntrk2
Mrgprd | Ntrk3high+S100a16
Calca+Sstr2 | Ntrk3high+Ntrk2
Ntrk3high+Ntrk2 | Ntrk3low+Ntrk2
Calca+Adra2a | Ntrk3high+Ntrk2
Calca+Oprk1 | Ntrk3high+Ntrk2
Sst | Trpm8
Mrgpra3+Trpv1 | Trpm8
Mrgpra3+Mrgprb4 | Trpm8
Calca+Adra2a | Ntrk3low+Ntrk2
Calca+Adra2a | Mrgprd
Calca+Adra2a | Mrgpra3+Mrgprb4
Calca+Bmpr1b | Trpm8
Calca+Oprk1 | Ntrk3low+Ntrk2
Calca+Adra2a | Sst
Calca+Oprk1 | Mrgprd
Calca+Adra2a | Mrgpra3+Trpv1
Calca+Oprk1 | Mrgpra3+Trpv1
Calca+Adra2a | Calca+Smr2
Calca+Smr2 | Trpm8
Calca+Smr2 | Mrgpra3+Trpv1
Calca+Smr2 | Sst
Atf3 | Mrgpra3+Trpv1
Calca+Oprk1 | Calca+Smr2
Calca+Adra2a | Calca+Bmpr1b
Calca+Bmpr1b | Calca+Sstr2
Calca+Oprk1 | Th
Calca+Bmpr1b | Calca+Smr2
Calca+Smr2 | Mrgpra3+Mrgprb4
Atf3 | Th
Ntrk3high+S100a16 | Trpm8
Calca+Smr2 | Ntrk3low+Ntrk2
Atf3 | Ntrk3low+Ntrk2
Atf3 | Calca+Sstr2
Calca+Oprk1 | Mrgpra3+Mrgprb4
Calca+Smr2 | Ntrk3high+Ntrk2
Calca+Bmpr1b | Mrgpra3+Trpv1
Ntrk3high+S100a16 | Ntrk3low+Ntrk2
Atf3 | Calca+Smr2
Calca+Smr2 | Ntrk3high+S100a16
Atf3 | Calca+Oprk1
Calca+Oprk1 | Calca+Oprk1
Calca+Oprk1 | Sst
Calca+Adra2a | Calca+Sstr2
Calca+Sstr2 | Trpm8
Mrgprd | Trpm8
Th | Trpm8
Ntrk3low+Ntrk2 | Trpm8
Ntrk3high+S100a16 | Sst
Ntrk3high+S100a16 | Th
Atf3 | Trpm8
Calca+Sstr2 | Ntrk3high+S100a16
Calca+Smr2 | Calca+Sstr2
Atf3 | Ntrk3high+S100a16
Calca+Oprk1 | Ntrk3high+S100a16
Calca+Bmpr1b | Ntrk3high+S100a16
Atf3 | Mrgprd
Atf3 | Sst
Calca+Adra2a | Ntrk3high+S100a16
Atf3 | Calca+Adra2a
Atf3 | Calca+Bmpr1b
Calca+Adra2a | Th
Mrgpra3+Trpv1 | Ntrk3high+S100a16
Atf3 | Mrgpra3+Mrgprb4
Mrgpra3+Mrgprb4 | Ntrk3high+S100a16
Calca+Smr2 | Mrgprd
Calca+Smr2 | Th
Mrgprd | Mrgprd
Ntrk3high+S100a16 | Ntrk3high+S100a16
Mrgprd | Sst
Sst | Sst
Mrgprd | Th
Th | Th
Mrgpra3+Mrgprb4 | Mrgprd
Calca+Adra2a | Calca+Adra2a
Trpm8 | Trpm8
Calca+Adra2a | Trpm8
Ntrk3low+Ntrk2 | Ntrk3low+Ntrk2
Sst | Th
Mrgpra3+Mrgprb4 | Mrgpra3+Mrgprb4
Atf3 | Ntrk3high+Ntrk2
Calca+Bmpr1b | Calca+Bmpr1b
Calca+Sstr2 | Calca+Sstr2
Calca+Sstr2 | Sst
Calca+Sstr2 | Th
Mrgpra3+Trpv1 | Mrgpra3+Trpv1
Calca+Smr2 | Calca+Smr2
Calca+Oprk1 | Calca+Sstr2
Mrgpra3+Mrgprb4 | Th
Mrgpra3+Mrgprb4 | Sst
Mrgpra3+Trpv1 | Sst
Calca+Sstr2 | Mrgprd
Mrgpra3+Trpv1 | Mrgprd
Mrgpra3+Mrgprb4 | Mrgpra3+Trpv1
Atf3 | Atf3
Calca+Bmpr1b | Calca+Oprk1
Calca+Adra2a | Calca+Oprk1
Calca+Oprk1 | Trpm8
Calca+Bmpr1b | Mrgprd
Calca+Bmpr1b | Th
Calca+Bmpr1b | Sst
Calca+Sstr2 | Mrgpra3+Trpv1
Ntrk3low+Ntrk2 | Th
Calca+Bmpr1b | Ntrk3low+Ntrk2
Mrgpra3+Mrgprb4 | Ntrk3low+Ntrk2
Mrgpra3+Trpv1 | Ntrk3low+Ntrk2
Calca+Sstr2 | Ntrk3low+Ntrk2
Mrgprd | Ntrk3low+Ntrk2
Ntrk3low+Ntrk2 | Sst
Calca+Sstr2 | Mrgpra3+Mrgprb4
Mrgpra3+Trpv1 | Th
Calca+Bmpr1b | Mrgpra3+Mrgprb4
Ntrk3high+Ntrk2 | Ntrk3high+S100a16
Ntrk3high+Ntrk2 | Trpm8
17 18 19 20 21 22 23 24 25 26 27 28 29 30 31 32 33 34 35 36 37 38 39 40 41 42 43 44 45 46 47 48 49 50 51 52 53 54 55 56 57 58 59 60 61 62 63 64 65 66 67 68 69 70 71 72 73 74 75 76 77 78 79 80 81 82 83 84 85 86 87


**Figure S16.**

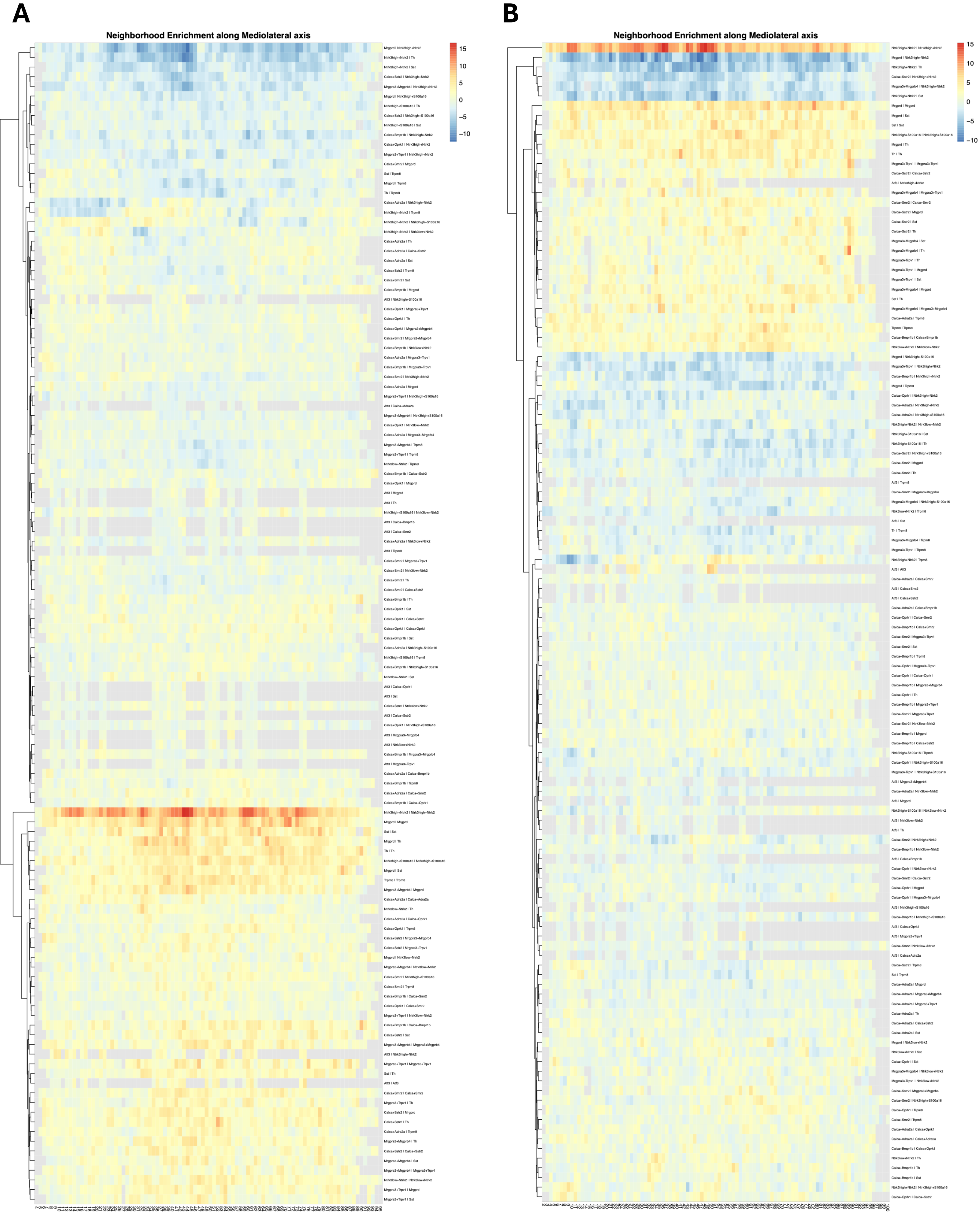

A
Neighborhood Enrichment along Mediolateral axis
15
10
5
0
−5
−10
Mrgprd | Ntrk3high+Ntrk2
Ntrk3high+Ntrk2 | Th
Ntrk3high+Ntrk2 | Sst
Calca+Sstr2 | Ntrk3high+Ntrk2
Mrgpra3+Mrgprb4 | Ntrk3high+Ntrk2
Mrgprd | Ntrk3high+S100a16
Ntrk3high+S100a16 | Th
Calca+Sstr2 | Ntrk3high+S100a16
Ntrk3high+S100a16 | Sst
Calca+Bmpr1b | Ntrk3high+Ntrk2
Calca+Oprk1 | Ntrk3high+Ntrk2
Mrgpra3+Trpv1 | Ntrk3high+Ntrk2
Calca+Smr2 | Mrgprd
Sst | Trpm8
Mrgprd | Trpm8
Th | Trpm8
Calca+Adra2a | Ntrk3high+Ntrk2
Ntrk3high+Ntrk2 | Trpm8
Ntrk3high+Ntrk2 | Ntrk3high+S100a16
Ntrk3high+Ntrk2 | Ntrk3low+Ntrk2
Calca+Adra2a | Th
Calca+Adra2a | Calca+Sstr2
Calca+Adra2a | Sst
Calca+Sstr2 | Trpm8
Calca+Smr2 | Sst
Calca+Bmpr1b | Mrgprd
Atf3 | Ntrk3high+S100a16
Calca+Oprk1 | Mrgpra3+Trpv1
Calca+Oprk1 | Th
Calca+Oprk1 | Mrgpra3+Mrgprb4
Calca+Smr2 | Mrgpra3+Mrgprb4
Calca+Bmpr1b | Ntrk3low+Ntrk2
Calca+Adra2a | Mrgpra3+Trpv1
Calca+Bmpr1b | Mrgpra3+Trpv1
Calca+Smr2 | Ntrk3high+Ntrk2
Calca+Adra2a | Mrgprd
Mrgpra3+Trpv1 | Ntrk3high+S100a16
Atf3 | Calca+Adra2a
Mrgpra3+Mrgprb4 | Ntrk3high+S100a16
Calca+Oprk1 | Ntrk3low+Ntrk2
Calca+Adra2a | Mrgpra3+Mrgprb4
Mrgpra3+Mrgprb4 | Trpm8
Mrgpra3+Trpv1 | Trpm8
Ntrk3low+Ntrk2 | Trpm8
Calca+Bmpr1b | Calca+Sstr2
Calca+Oprk1 | Mrgprd
Atf3 | Mrgprd
Atf3 | Th
Ntrk3high+S100a16 | Ntrk3low+Ntrk2
Atf3 | Calca+Bmpr1b
Atf3 | Calca+Smr2
Calca+Adra2a | Ntrk3low+Ntrk2
Atf3 | Trpm8
Calca+Smr2 | Mrgpra3+Trpv1
Calca+Smr2 | Ntrk3low+Ntrk2
Calca+Smr2 | Th
Calca+Smr2 | Calca+Sstr2
Calca+Bmpr1b | Th
Calca+Oprk1 | Sst
Calca+Oprk1 | Calca+Sstr2
Calca+Oprk1 | Calca+Oprk1
Calca+Bmpr1b | Sst
Calca+Adra2a | Ntrk3high+S100a16
Ntrk3high+S100a16 | Trpm8
Calca+Bmpr1b | Ntrk3high+S100a16
Ntrk3low+Ntrk2 | Sst
Atf3 | Calca+Oprk1
Atf3 | Sst
Calca+Sstr2 | Ntrk3low+Ntrk2
Atf3 | Calca+Sstr2
Calca+Oprk1 | Ntrk3high+S100a16
Atf3 | Mrgpra3+Mrgprb4
Atf3 | Ntrk3low+Ntrk2
Calca+Bmpr1b | Mrgpra3+Mrgprb4
Atf3 | Mrgpra3+Trpv1
Calca+Adra2a | Calca+Bmpr1b
Calca+Bmpr1b | Trpm8
Calca+Adra2a | Calca+Smr2
Calca+Bmpr1b | Calca+Oprk1
Ntrk3high+Ntrk2 | Ntrk3high+Ntrk2
Mrgprd | Mrgprd
Sst | Sst
Mrgprd | Th
Th | Th
Ntrk3high+S100a16 | Ntrk3high+S100a16
Mrgprd | Sst
Trpm8 | Trpm8
Mrgpra3+Mrgprb4 | Mrgprd
Calca+Adra2a | Calca+Adra2a
Ntrk3low+Ntrk2 | Th
Calca+Adra2a | Calca+Oprk1
Calca+Oprk1 | Trpm8
Calca+Sstr2 | Mrgpra3+Mrgprb4
Calca+Sstr2 | Mrgpra3+Trpv1
Mrgprd | Ntrk3low+Ntrk2
Mrgpra3+Mrgprb4 | Ntrk3low+Ntrk2
Calca+Smr2 | Ntrk3high+S100a16
Calca+Smr2 | Trpm8
Calca+Bmpr1b | Calca+Smr2
Calca+Oprk1 | Calca+Smr2
Mrgpra3+Trpv1 | Ntrk3low+Ntrk2
Calca+Bmpr1b | Calca+Bmpr1b
Calca+Sstr2 | Sst
Mrgpra3+Mrgprb4 | Mrgpra3+Mrgprb4
Atf3 | Ntrk3high+Ntrk2
Mrgpra3+Trpv1 | Mrgpra3+Trpv1
Sst | Th
Atf3 | Atf3
Calca+Smr2 | Calca+Smr2
Mrgpra3+Trpv1 | Th
Calca+Sstr2 | Mrgprd
Calca+Sstr2 | Th
Calca+Adra2a | Trpm8
Mrgpra3+Mrgprb4 | Th
Calca+Sstr2 | Calca+Sstr2
Mrgpra3+Mrgprb4 | Sst
Mrgpra3+Mrgprb4 | Mrgpra3+Trpv1
Ntrk3low+Ntrk2 | Ntrk3low+Ntrk2
Mrgpra3+Trpv1 | Mrgprd
Mrgpra3+Trpv1 | Sst
4 5 6 7 8 9 10 11 12 13 14 15 16 17 18 19 20 21 22 23 24 25 26 27 28 29 30 31 32 33 34 35 36 37 38 39 40 41 42 43 44 45 46 47 48 49 50 51 52 53 54 55 56 57 58 59 60 61 62 63 64 65 66 67 68 69 70 71 72 73 74 75 76 77 78 79 80 81 82 83 84 85 86 87 88 89 90 91 92 93 94 95
B
Neighborhood Enrichment along Mediolateral axis
15
10
5
0
−5
−10
Ntrk3high+Ntrk2 | Ntrk3high+Ntrk2
Mrgprd | Ntrk3high+Ntrk2
Ntrk3high+Ntrk2 | Th
Calca+Sstr2 | Ntrk3high+Ntrk2
Mrgpra3+Mrgprb4 | Ntrk3high+Ntrk2
Ntrk3high+Ntrk2 | Sst
Mrgprd | Mrgprd
Mrgprd | Sst
Sst | Sst
Ntrk3high+S100a16 | Ntrk3high+S100a16
Mrgprd | Th
Th | Th
Mrgpra3+Trpv1 | Mrgpra3+Trpv1
Calca+Sstr2 | Calca+Sstr2
Atf3 | Ntrk3high+Ntrk2
Mrgpra3+Mrgprb4 | Mrgpra3+Trpv1
Calca+Smr2 | Calca+Smr2
Calca+Sstr2 | Mrgprd
Calca+Sstr2 | Sst
Calca+Sstr2 | Th
Mrgpra3+Mrgprb4 | Sst
Mrgpra3+Mrgprb4 | Th
Mrgpra3+Trpv1 | Th
Mrgpra3+Trpv1 | Mrgprd
Mrgpra3+Trpv1 | Sst
Mrgpra3+Mrgprb4 | Mrgprd
Sst | Th
Mrgpra3+Mrgprb4 | Mrgpra3+Mrgprb4
Calca+Adra2a | Trpm8
Trpm8 | Trpm8
Calca+Bmpr1b | Calca+Bmpr1b
Ntrk3low+Ntrk2 | Ntrk3low+Ntrk2
Mrgprd | Ntrk3high+S100a16
Mrgpra3+Trpv1 | Ntrk3high+Ntrk2
Calca+Bmpr1b | Ntrk3high+Ntrk2
Mrgprd | Trpm8
Calca+Oprk1 | Ntrk3high+Ntrk2
Calca+Adra2a | Ntrk3high+Ntrk2
Calca+Adra2a | Ntrk3high+S100a16
Ntrk3high+Ntrk2 | Ntrk3low+Ntrk2
Ntrk3high+S100a16 | Sst
Ntrk3high+S100a16 | Th
Calca+Sstr2 | Ntrk3high+S100a16
Calca+Smr2 | Mrgprd
Calca+Smr2 | Th
Atf3 | Trpm8
Calca+Smr2 | Mrgpra3+Mrgprb4
Mrgpra3+Mrgprb4 | Ntrk3high+S100a16
Ntrk3low+Ntrk2 | Trpm8
Atf3 | Sst
Th | Trpm8
Mrgpra3+Mrgprb4 | Trpm8
Mrgpra3+Trpv1 | Trpm8
Ntrk3high+Ntrk2 | Trpm8
Atf3 | Atf3
Calca+Adra2a | Calca+Smr2
Atf3 | Calca+Smr2
Atf3 | Calca+Sstr2
Calca+Adra2a | Calca+Bmpr1b
Calca+Oprk1 | Calca+Smr2
Calca+Bmpr1b | Calca+Smr2
Calca+Smr2 | Mrgpra3+Trpv1
Calca+Smr2 | Sst
Calca+Bmpr1b | Trpm8
Calca+Oprk1 | Mrgpra3+Trpv1
Calca+Oprk1 | Calca+Oprk1
Calca+Bmpr1b | Mrgpra3+Mrgprb4
Calca+Oprk1 | Th
Calca+Bmpr1b | Mrgpra3+Trpv1
Calca+Sstr2 | Mrgpra3+Trpv1
Calca+Sstr2 | Ntrk3low+Ntrk2
Calca+Bmpr1b | Mrgprd
Calca+Bmpr1b | Calca+Sstr2
Ntrk3high+S100a16 | Trpm8
Calca+Oprk1 | Ntrk3high+S100a16
Mrgpra3+Trpv1 | Ntrk3high+S100a16
Atf3 | Mrgpra3+Mrgprb4
Calca+Adra2a | Ntrk3low+Ntrk2
Atf3 | Mrgprd
Ntrk3high+S100a16 | Ntrk3low+Ntrk2
Atf3 | Ntrk3low+Ntrk2
Atf3 | Th
Calca+Smr2 | Ntrk3high+Ntrk2
Calca+Bmpr1b | Ntrk3low+Ntrk2
Atf3 | Calca+Bmpr1b
Calca+Oprk1 | Ntrk3low+Ntrk2
Calca+Smr2 | Calca+Sstr2
Calca+Oprk1 | Mrgprd
Calca+Oprk1 | Mrgpra3+Mrgprb4
Atf3 | Ntrk3high+S100a16
Calca+Bmpr1b | Ntrk3high+S100a16
Atf3 | Calca+Oprk1
Atf3 | Mrgpra3+Trpv1
Calca+Smr2 | Ntrk3low+Ntrk2
Atf3 | Calca+Adra2a
Calca+Sstr2 | Trpm8
Sst | Trpm8
Calca+Adra2a | Mrgprd
Calca+Adra2a | Mrgpra3+Mrgprb4
Calca+Adra2a | Mrgpra3+Trpv1
Calca+Adra2a | Th
Calca+Adra2a | Calca+Sstr2
Calca+Adra2a | Sst
Mrgprd | Ntrk3low+Ntrk2
Ntrk3low+Ntrk2 | Sst
Calca+Oprk1 | Sst
Mrgpra3+Mrgprb4 | Ntrk3low+Ntrk2
Mrgpra3+Trpv1 | Ntrk3low+Ntrk2
Calca+Sstr2 | Mrgpra3+Mrgprb4
Calca+Smr2 | Ntrk3high+S100a16
Calca+Oprk1 | Trpm8
Calca+Smr2 | Trpm8
Calca+Adra2a | Calca+Oprk1
Calca+Adra2a | Calca+Adra2a
Calca+Bmpr1b | Calca+Oprk1
Ntrk3low+Ntrk2 | Th
Calca+Bmpr1b | Th
Calca+Bmpr1b | Sst
Ntrk3high+Ntrk2 | Ntrk3high+S100a16
Calca+Oprk1 | Calca+Sstr2
2 3 4 5 6 7 8 9 10 11 12 13 14 15 16 17 18 19 20 21 22 23 24 25 26 27 28 29 30 31 32 33 34 35 36 37 38 39 40 41 42 43 44 45 46 47 48 49 50 51 52 53 54 55 56 57 58 59 60 61 62 63 64 65 66 67 68 69 70 71 72 73 74 75 76 77 78 79 80 81 82 83 84 85 86 87 88 89 90 91 92 93 94 95 96 97 98 99 100


**Figure S17.**

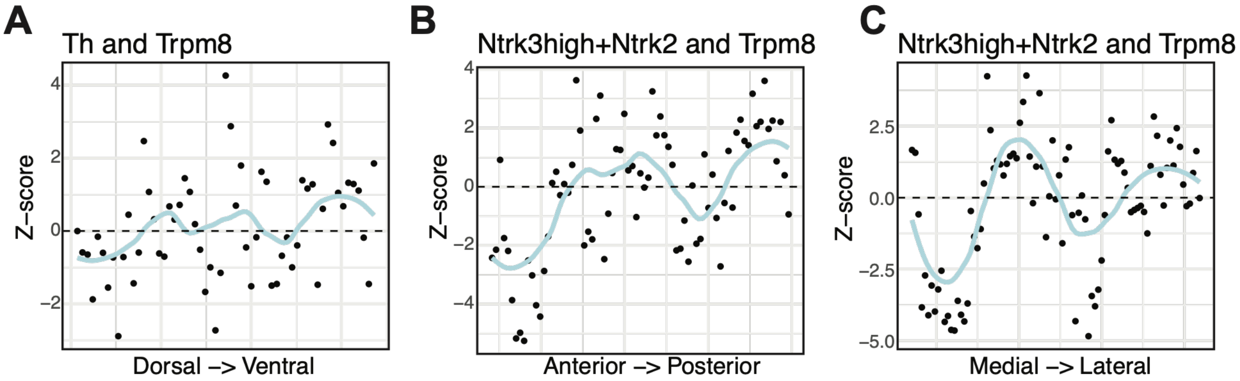

A
Th and Trpm8
Z–score
4
2
0
–2
Dorsal –> Ventral
B
Ntrk3high+Ntrk2 and Trpm8
Z–score
4
2
0
–2
–4
Anterior –> Posterior
C
Ntrk3high+Ntrk2 and Trpm8
Z–score
2.5
0.0
–2.5
–5.0
Medial –> Lateral


**Figure S18.**

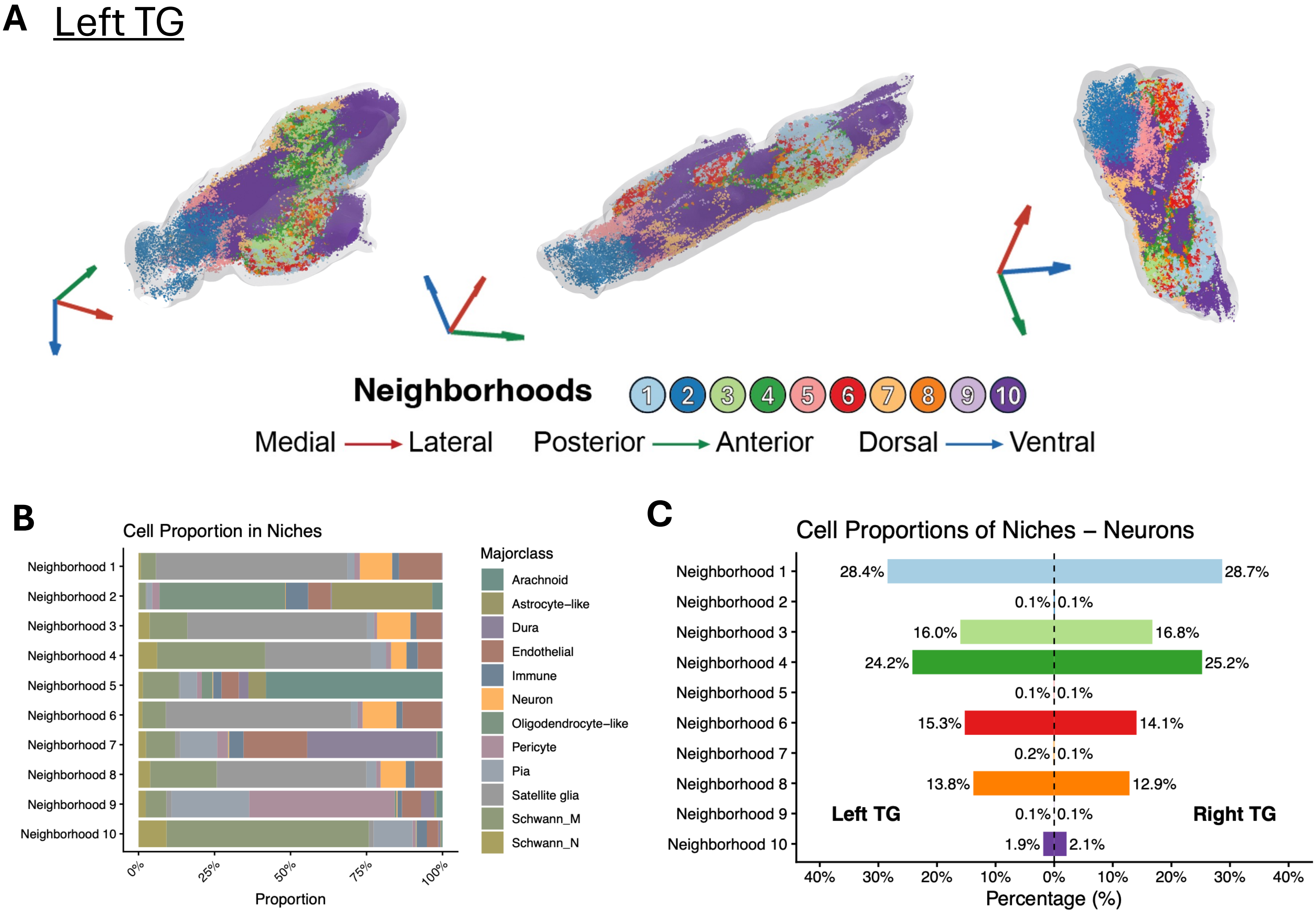

A Left TG
Neighborhoods 1 2 3 4 5 6 7 8 9 10
Medial → Lateral
Posterior → Anterior
Dorsal → Ventral
B
Cell Proportion in Niches
Neighborhood 1
Neighborhood 2
Neighborhood 3
Neighborhood 4
Neighborhood 5
Neighborhood 6
Neighborhood 7
Neighborhood 8
Neighborhood 9
Neighborhood 10
0% 25% 50% 75% 100%
Proportion
Majorclass
Arachnoid
Astrocyte–like
Dura
Endothelial
Immune
Neuron
Oligodendrocyte–like
Pericyte
Pia
Satellite glia
Schwann_M
Schwann_N
C
Cell Proportions of Niches – Neurons
Neighborhood 1 28.4% 28.7%
Neighborhood 2 0.1% 0.1%
Neighborhood 3 16.0% 16.8%
Neighborhood 4 24.2% 25.2%
Neighborhood 5 0.1% 0.1%
Neighborhood 6 15.3% 14.1%
Neighborhood 7 0.2% 0.1%
Neighborhood 8 13.8% 12.9%
Neighborhood 9 0.1% 0.1%
Neighborhood 10 1.9% 2.1%
Left TG
Right TG
40% 30% 20% 10% 0% 10% 20% 30% 40%
Percentage (%)


**Figure S19.**

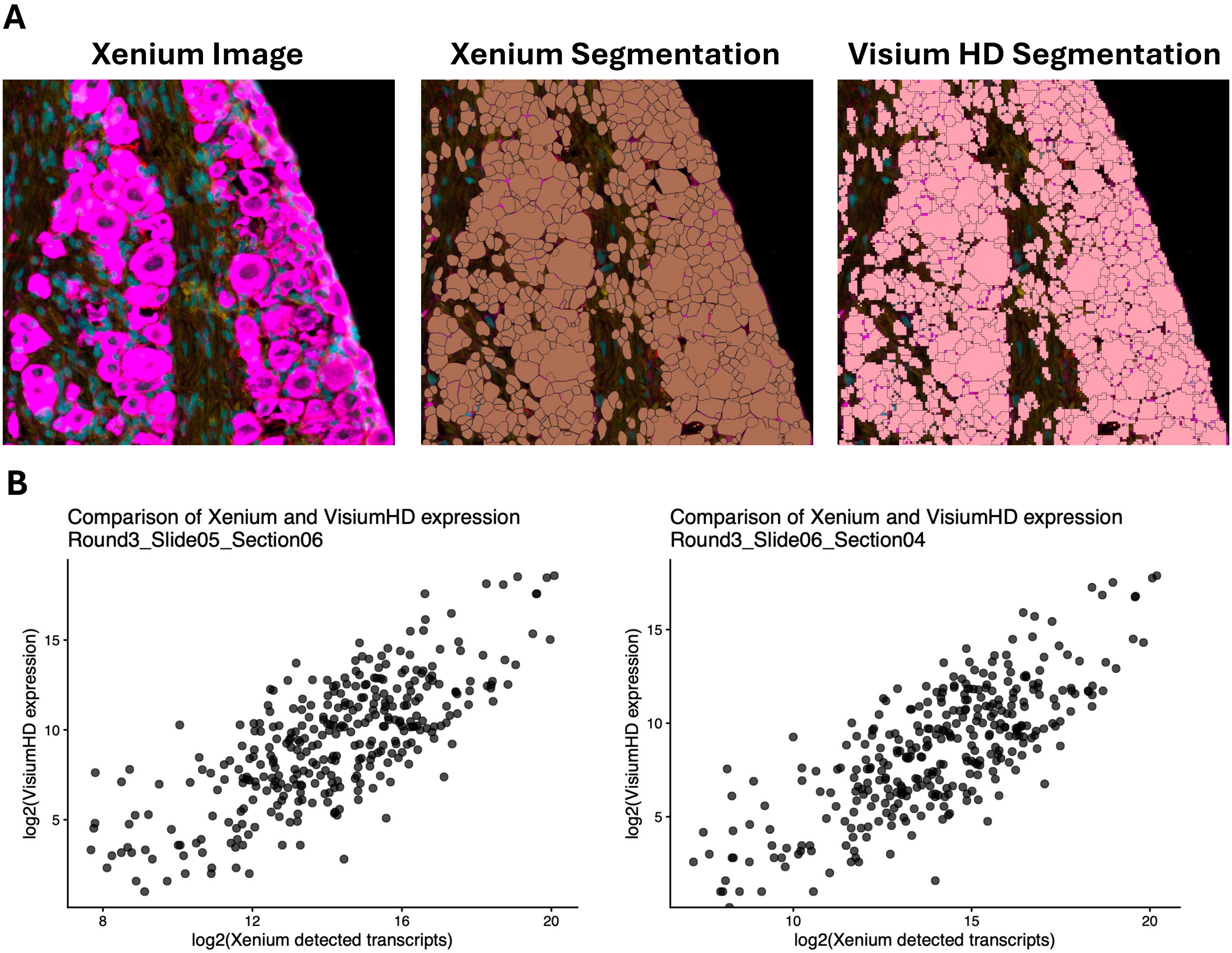

A
Xenium Image
Xenium Segmentation
Visium HD Segmentation
B
Comparison of Xenium and VisiumHD expression
Round3_Slide05_Section06
log2(VisiumHD expression)
15
10
5
8
12
16
20
log2(Xenium detected transcripts)
Comparison of Xenium and VisiumHD expression
Round3_Slide06_Section04
log2(VisiumHD expression)
15
10
5
10
15
20
log2(Xenium detected transcripts)


**Figure S20.**

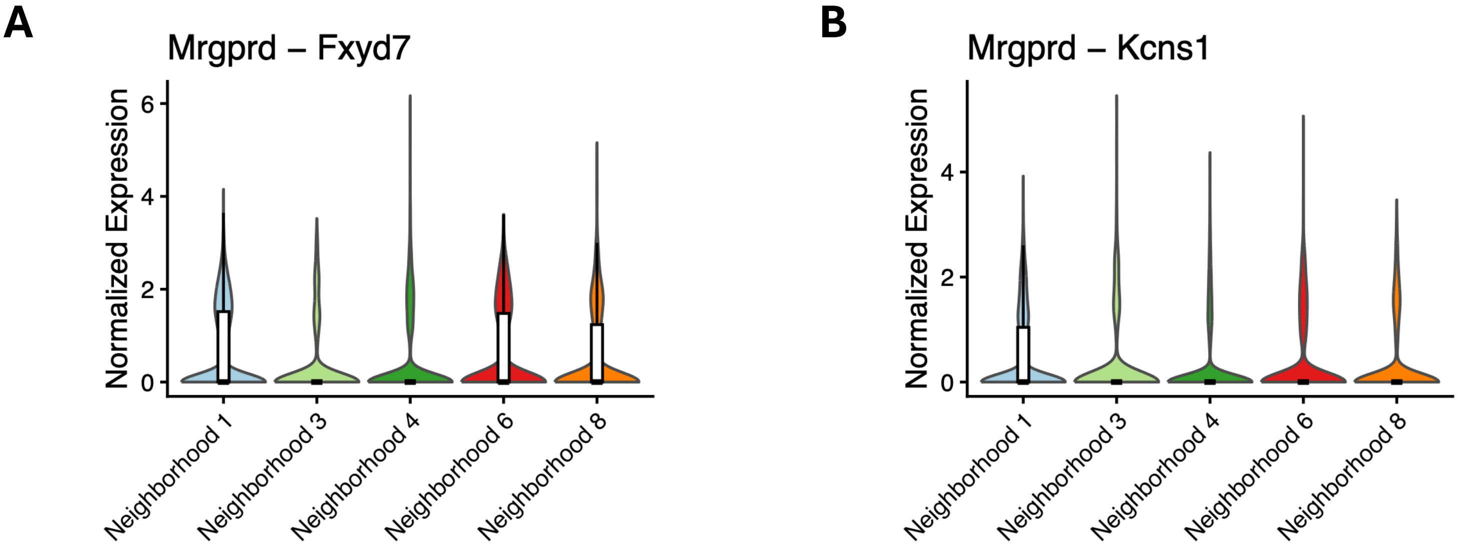


A
Mrgprd – Fxyd7
Normalized Expression
6
4
2
0
Neighborhood 1
Neighborhood 3
Neighborhood 4
Neighborhood 6
Neighborhood 8
B
Mrgprd – Kcns1
Normalized Expression
4
2
0
Neighborhood 1
Neighborhood 3
Neighborhood 4
Neighborhood 6
Neighborhood 8


**Figure S21.**

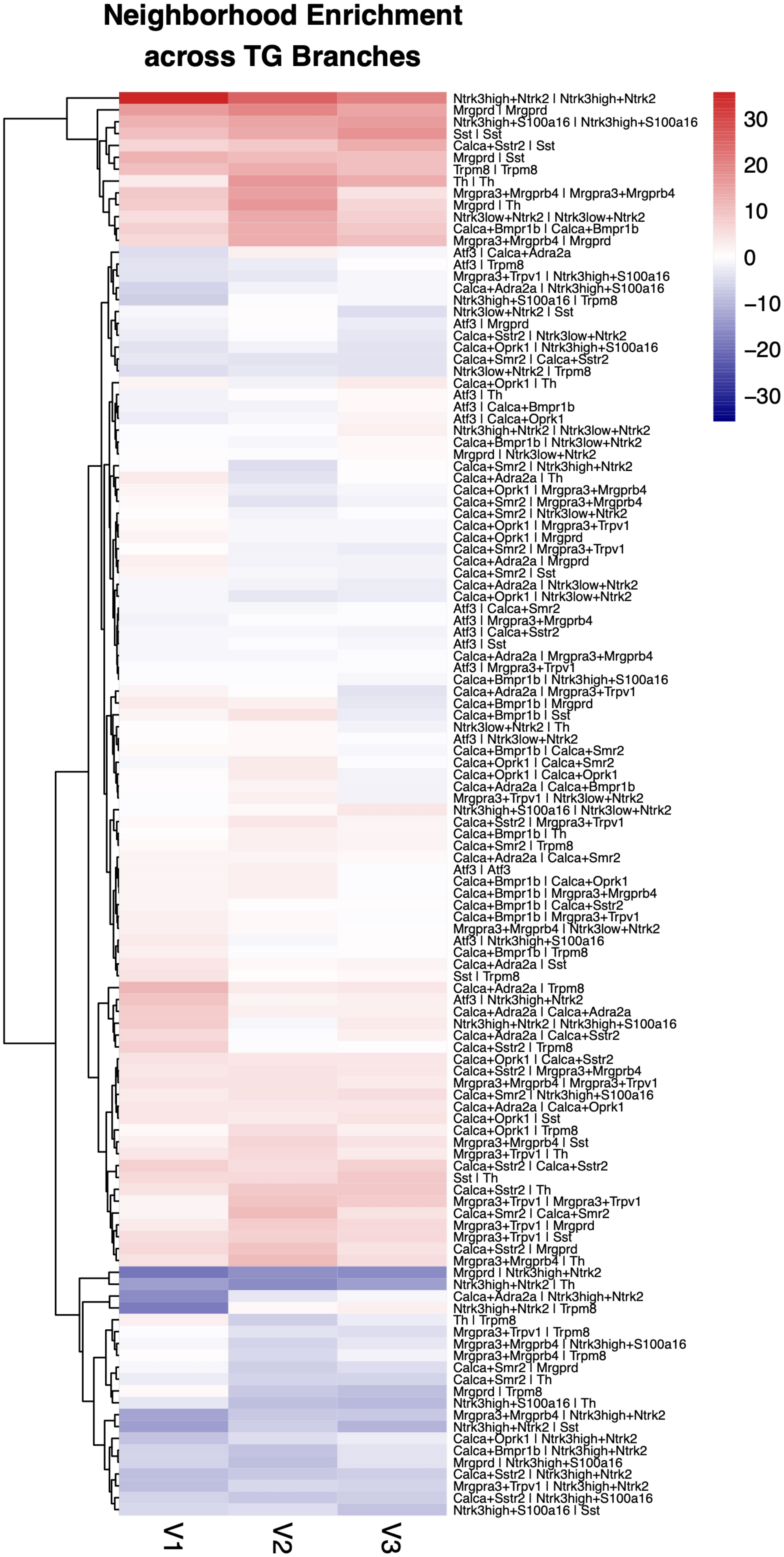

Neighborhood Enrichment
across TG Branches
Ntrk3high+Ntrk2 | Ntrk3high+Ntrk2
Mrgprd | Mrgprd
Ntrk3high+S100a16 | Ntrk3high+S100a16
Sst | Sst
Calca+Sstr2 | Sst
Mrgprd | Sst
Trpm8 | Trpm8
Th | Th
Mrgpra3+Mrgprb4 | Mrgpra3+Mrgprb4
Mrgprd | Th
Ntrk3low+Ntrk2 | Ntrk3low+Ntrk2
Calca+Bmpr1b | Calca+Bmpr1b
Mrgpra3+Mrgprb4 | Mrgprd
Atf3 | Calca+Adra2a
Atf3 | Trpm8
Mrgpra3+Trpv1 | Ntrk3high+S100a16
Calca+Adra2a | Ntrk3high+S100a16
Ntrk3high+S100a16 | Trpm8
Ntrk3low+Ntrk2 | Sst
Atf3 | Mrgprd
Calca+Sstr2 | Ntrk3low+Ntrk2
Calca+Oprk1 | Ntrk3high+S100a16
Calca+Smr2 | Calca+Sstr2
Ntrk3low+Ntrk2 | Trpm8
Calca+Oprk1 | Th
Atf3 | Th
Atf3 | Calca+Bmpr1b
Atf3 | Calca+Oprk1
Ntrk3high+Ntrk2 | Ntrk3low+Ntrk2
Calca+Bmpr1b | Ntrk3low+Ntrk2
Mrgprd | Ntrk3low+Ntrk2
Calca+Smr2 | Ntrk3high+Ntrk2
Calca+Adra2a | Th
Calca+Oprk1 | Mrgpra3+Mrgprb4
Calca+Smr2 | Mrgpra3+Mrgprb4
Calca+Smr2 | Ntrk3low+Ntrk2
Calca+Oprk1 | Mrgpra3+Trpv1
Calca+Oprk1 | Mrgprd
Calca+Smr2 | Mrgpra3+Trpv1
Calca+Adra2a | Mrgprd
Calca+Smr2 | Sst
Calca+Adra2a | Ntrk3low+Ntrk2
Calca+Oprk1 | Ntrk3low+Ntrk2
Atf3 | Calca+Smr2
Atf3 | Mrgpra3+Mrgprb4
Atf3 | Calca+Sstr2
Atf3 | Sst
Calca+Adra2a | Mrgpra3+Mrgprb4
Atf3 | Mrgpra3+Trpv1
Calca+Bmpr1b | Ntrk3high+S100a16
Calca+Adra2a | Mrgpra3+Trpv1
Calca+Bmpr1b | Mrgprd
Calca+Bmpr1b | Sst
Ntrk3low+Ntrk2 | Th
Atf3 | Ntrk3low+Ntrk2
Calca+Bmpr1b | Calca+Smr2
Calca+Oprk1 | Calca+Smr2
Calca+Oprk1 | Calca+Oprk1
Calca+Adra2a | Calca+Bmpr1b
Mrgpra3+Trpv1 | Ntrk3low+Ntrk2
Ntrk3high+S100a16 | Ntrk3low+Ntrk2
Calca+Sstr2 | Mrgpra3+Trpv1
Calca+Bmpr1b | Th
Calca+Smr2 | Trpm8
Calca+Adra2a | Calca+Smr2
Atf3 | Atf3
Calca+Bmpr1b | Calca+Oprk1
Calca+Bmpr1b | Mrgpra3+Mrgprb4
Calca+Bmpr1b | Calca+Sstr2
Calca+Bmpr1b | Mrgpra3+Trpv1
Mrgpra3+Mrgprb4 | Ntrk3low+Ntrk2
Atf3 | Ntrk3high+S100a16
Calca+Bmpr1b | Trpm8
Calca+Adra2a | Sst
Sst | Trpm8
Calca+Adra2a | Trpm8
Atf3 | Ntrk3high+Ntrk2
Calca+Adra2a | Calca+Adra2a
Ntrk3high+Ntrk2 | Ntrk3high+S100a16
Calca+Adra2a | Calca+Sstr2
Calca+Sstr2 | Trpm8
Calca+Oprk1 | Calca+Sstr2
Calca+Sstr2 | Mrgpra3+Mrgprb4
Mrgpra3+Mrgprb4 | Mrgpra3+Trpv1
Calca+Smr2 | Ntrk3high+S100a16
Calca+Adra2a | Calca+Oprk1
Calca+Oprk1 | Sst
Calca+Oprk1 | Trpm8
Mrgpra3+Mrgprb4 | Sst
Mrgpra3+Trpv1 | Th
Calca+Sstr2 | Calca+Sstr2
Sst | Th
Calca+Sstr2 | Th
Mrgpra3+Trpv1 | Mrgpra3+Trpv1
Calca+Smr2 | Calca+Smr2
Mrgpra3+Trpv1 | Mrgprd
Mrgpra3+Trpv1 | Sst
Calca+Sstr2 | Mrgprd
Mrgpra3+Mrgprb4 | Th
Mrgprd | Ntrk3high+Ntrk2
Ntrk3high+Ntrk2 | Th
Calca+Adra2a | Ntrk3high+Ntrk2
Ntrk3high+Ntrk2 | Trpm8
Th | Trpm8
Mrgpra3+Trpv1 | Trpm8
Mrgpra3+Mrgprb4 | Ntrk3high+S100a16
Mrgpra3+Mrgprb4 | Trpm8
Calca+Smr2 | Mrgprd
Calca+Smr2 | Th
Mrgprd | Trpm8
Ntrk3high+S100a16 | Th
Mrgpra3+Mrgprb4 | Ntrk3high+Ntrk2
Ntrk3high+Ntrk2 | Sst
Calca+Oprk1 | Ntrk3high+Ntrk2
Calca+Bmpr1b | Ntrk3high+Ntrk2
Mrgprd | Ntrk3high+S100a16
Calca+Sstr2 | Ntrk3high+Ntrk2
Mrgpra3+Trpv1 | Ntrk3high+Ntrk2
Calca+Sstr2 | Ntrk3high+S100a16
Ntrk3high+S100a16 | Sst
V1
V2
V3
30
20
10
0
−10
−20
−30


**Figure S22.**

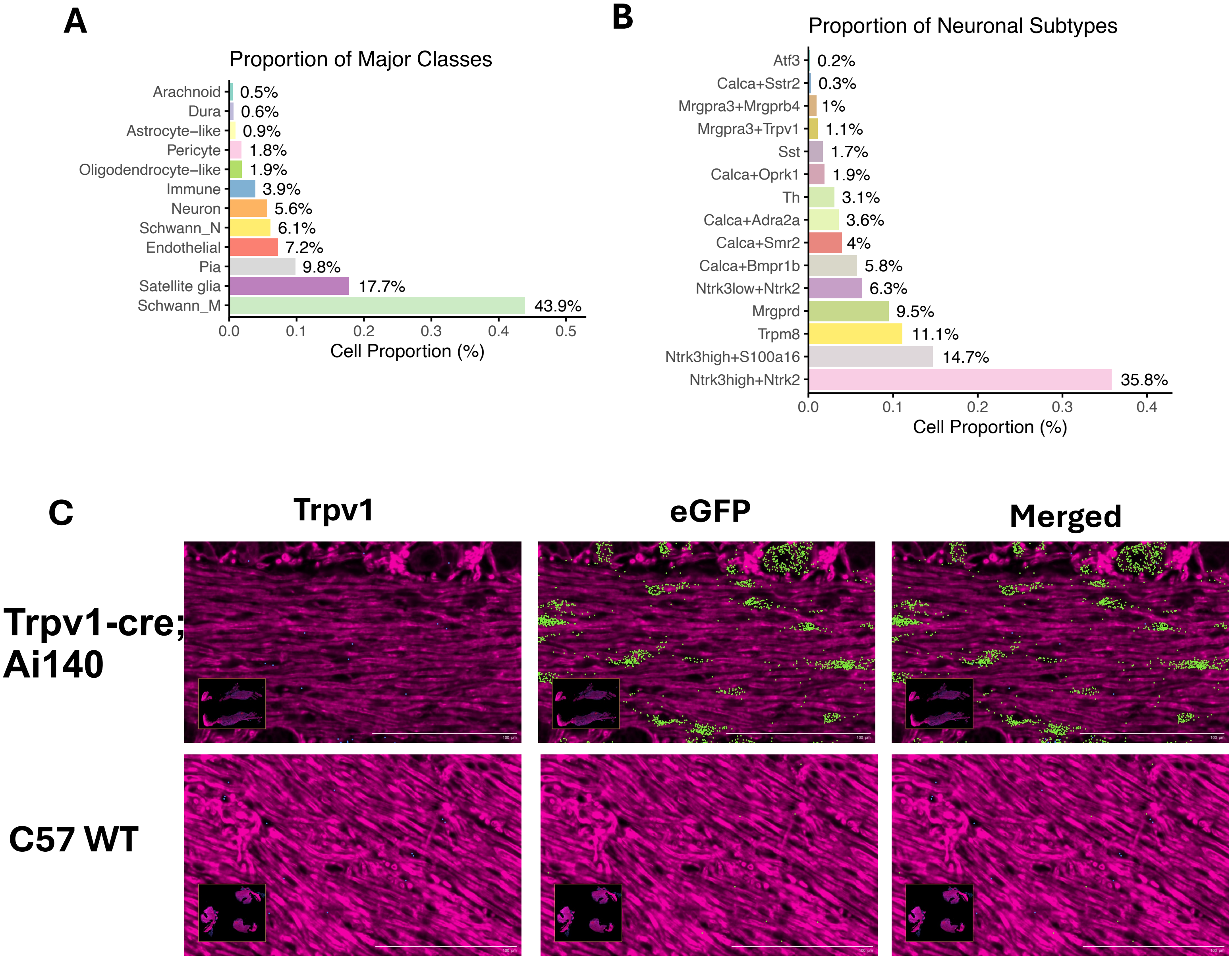

A
Proportion of Major Classes
Arachnoid 0.5%
Dura 0.6%
Astrocyte−like 0.9%
Pericyte 1.8%
Oligodendrocyte−like 1.9%
Immune 3.9%
Neuron 5.6%
Schwann_N 6.1%
Endothelial 7.2%
Pia 9.8%
Satellite glia 17.7%
Schwann_M 43.9%
0.0 0.1 0.2 0.3 0.4 0.5
Cell Proportion (%)
B
Proportion of Neuronal Subtypes
Atf3 0.2%
Calca+Sstr2 0.3%
Mrgpra3+Mrgprb4 1%
Mrgpra3+Trpv1 1.1%
Sst 1.7%
Calca+Oprk1 1.9%
Th 3.1%
Calca+Adra2a 3.6%
Calca+Smr2 4%
Calca+Bmpr1b 5.8%
Ntrk3low+Ntrk2 6.3%
Mrgprd 9.5%
Trpm8 11.1%
Ntrk3high+S100a16 14.7%
Ntrk3high+Ntrk2 35.8%
0.0 0.1 0.2 0.3 0.4
Cell Proportion (%)
C
Trpv1
eGFP
Merged
Trpv1-cre; Ai140
C57 WT
100 μm
100 μm
100 μm
100 μm
100 μm
100 μm


**Figure S23.**

**A**

### snRNA Reference

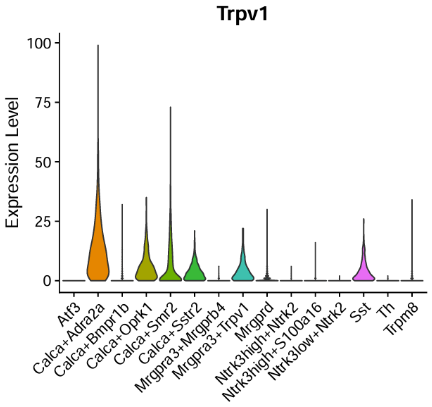


**B**

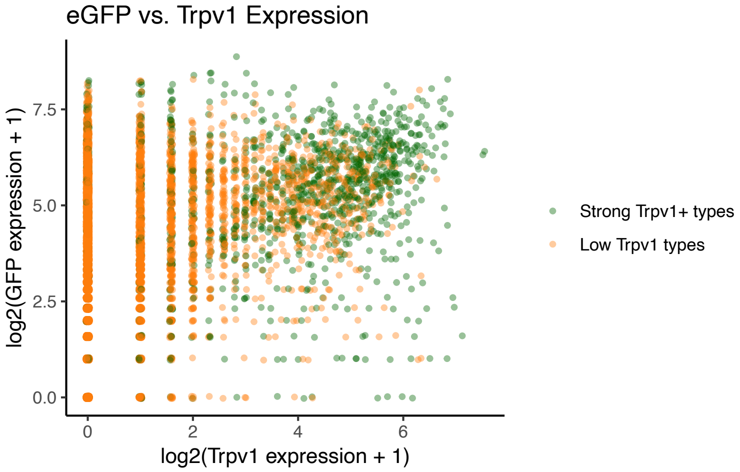


**C**

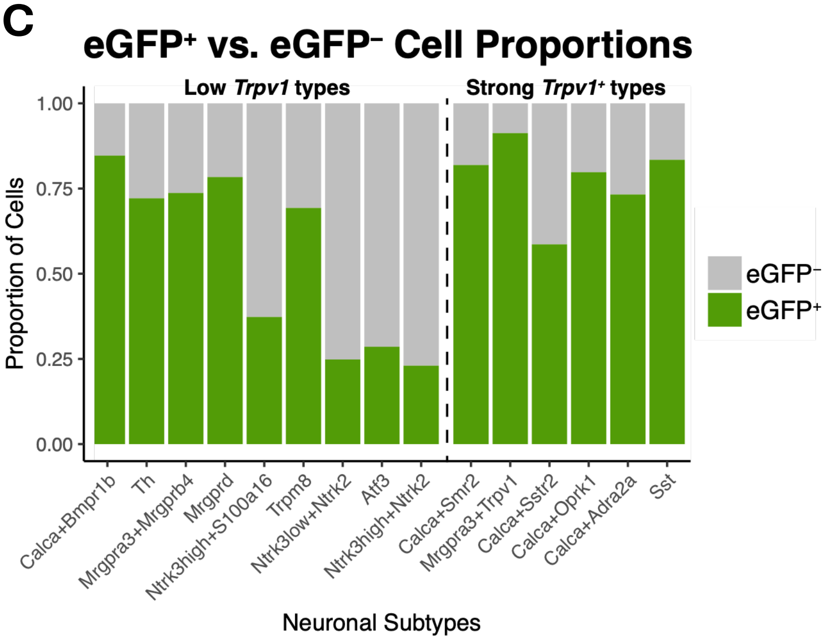


**D**

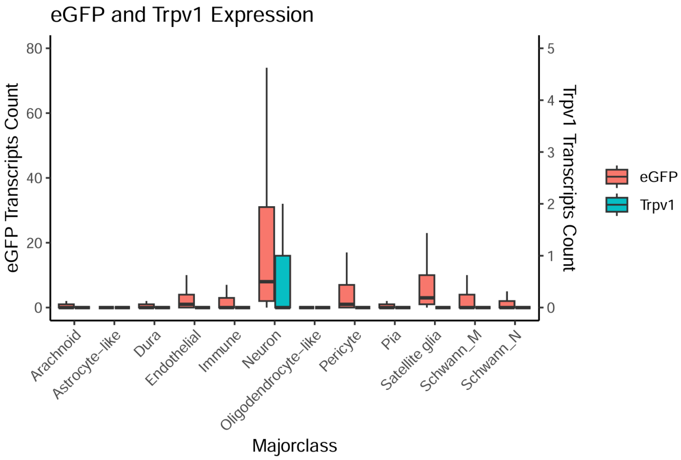


**E**

### Clean non-neuronal cells

| | Trpv1+ | Trpv1- |
|---|---|---|
| eGFP+ | 94 | 3259 |
| eGFP- | 29 | 42488 |

**Figure S24.**
